# When calibration is not enough: revising the cellular rules of an agent-based model for tumour growth

**DOI:** 10.64898/2026.12.09.772479

**Authors:** Xiaoyu Wang

**Affiliations:** The University of Queensland

**Keywords:** tumour growth, Voronoi cell-based model, cell loss, model misspecification, un-certainty quantification, simulation-based inference

## Abstract

Tumour growth arises from dynamic interactions that involve biological processes such as cell proliferation and cell loss. Agent-based models (ABMs), especially off-lattice ABMs, provide flexible modelling choices, and the recently proposed framework of Voronoi cell-based models (VCBMs) has attracted much attention. However, the family of VCBMs often lacks a cell loss mechanism, so it describes untreated growth only through proliferation and invasion. We revise its cellular mechanisms in the Tumour Voronoi-cell Model (TVCM), which introduces three main new mechanisms: a switching mechanism that is driven by the tumour size instead of a prescribed switching time, an oxygen field and killing mechanisms. In TVCM, the tumour size and the local oxygen field govern the length of the cell cycle, that is, the time a cell needs before it divides. For the killing mechanisms, cells at the tumour surface can be killed, cells that lack oxygen die, and dead cells are then cleared from the tumour. Through simulation studies with synthetic data, we calibrate TVCM and the biphasic VCBM (BVCBM), which has no cell loss, to tumour growth trajectories generated by both models. BVCBM cannot reproduce the shrinkage of a tumour, and this problem can be seen directly from its predictions. For a tumour whose size stays stable, the problem cannot be seen. BVCBM fits these data well, but its posterior explains the stable size by stopping ordinary division and relying on invasion, whereas the data were generated by proliferation that is balanced by cell loss. Hence, a model that lacks a key mechanism can achieve a high goodness-of-fit while its posterior concentrates on parameter values with a wrong biological meaning. We then fit both models to *in vivo* mouse pancreatic tumour growth data and to organoid data, and compare the posteriors with reference values from the literature. Both models fit the mouse data well, but the posterior of BVCBM places the invasion probability far above its reference value, whereas the posterior of TVCM favours a cell cycle that is shorter than the doubling time of the tumour. Even though all models are wrong, the cellular rules of a model must include the mechanisms that its parameters are used to explain.

## 1 Introduction

Tumour growth arises from cellular dynamics that involve biological processes such as cell proliferation and cell loss through death, shedding and removal (Steel 1977). Classical studies of tumour cell kinetics showed that many tumours lose a large fraction of the cells that proliferation adds, so that the tumour volume often takes much longer to double than its cells take to divide (Steel 1967; Denekamp 1970). Cell death is part of this balance even without treatment, as the description of apoptosis as a basic component of tissue kinetics made clear (Kerr et al. 1972). Consequently, a tumour that grows slowly, stays at a stable size or shrinks may still contain cells that divide rapidly. Distinguishing these mechanisms is an important task, as the parameters of a mathematical model should provide a meaningful biological interpretation.

Mathematical models of tumour growth range from phenomenological laws for tumour size (Gerlee 2013; Benzekry et al. 2014) to agent-based models (ABMs), in which individual cells follow probabilistic rules that depend on biologically meaningful parameters (Metzcar et al. 2019). Among the many types of ABMs, off-lattice ABMs provide one of the most flexible frameworks for capturing cellular dynamics, because cells are not restricted to the sites of a fixed lattice. For example, in the Voronoi cell-based model (VCBM), each cell is represented by a centre that moves under mechanical forces between neighbouring cells, and a Voronoi tessellation of these centres defines the cell shapes and their contacts (Meineke et al. 2001; Schaller and Meyer-Hermann 2005; Jenner et al. 2020). Such a framework has attracted much attention in mathematical biology (Jenner et al. 2020, 2023; Wang et al. 2024a; Khodabakhsh Joniani et al. 2026) and in machine learning, where it has been used to develop and compare efficient and robust methods of simulation-based inference (SBI) (Wang et al. 2024c,b; Kelly et al. 2024).

In mathematical biology, VCBMs have been used to study oncolytic virotherapy (Jenner et al. 2020), localised gemcitabine therapy of pancreatic tumours (Jenner et al. 2023), biphasic tumour growth (Wang et al. 2024a) and the stratification of the corneal epithelium (Khodabakhsh Joniani et al. 2026); in machine learning, the biphasic model has served as a demanding test problem for SBI methods (Wang et al. 2024c,b). Some Voronoi models include untreated cell loss: in the model of Schaller and Meyer-Hermann (2005), cells become necrotic when the local nutrient concentration falls below a threshold, and necrotic cells are removed from the simulation. The tumour models of the VCBM family, however, represent cell loss only through treatment, or not at all. In Jenner et al. (2023), tumour cells die only when treated with gemcitabine, and the biphasic model assumes that no cells die during a simulation (Wang et al. 2024a); the corneal model likewise sets its death rates to zero, so that cells leave the tissue only by shedding (Khodabakhsh Joniani et al. 2026). The biphasic Voronoi cell-based model (BVCBM) of Wang et al. (2024a) assumes, as a modelling choice, that the division probability, the invasion probability, the proliferative depth and the time a daughter cell takes to mature all change their values at a switching time, τ. In BVCBM, untreated tumour growth is described by proliferation and invasion alone: proliferation through ordinary division, and invasion, in which the daughter of a tumour cell replaces a healthy neighbour at the tumour boundary. BVCBM has no event that removes a tumour cell, so its cell count can only grow.

Like most ABMs, BVCBM has an intractable likelihood, so its parameters are estimated with SBI (Wang et al. 2024a; Wang 2025), for example with approximate Bayesian computation (ABC) or neural posterior estimation (NPE), which approximate the posterior distribution using only simulations from the model (Sisson et al. 2018; Cranmer et al. 2020). The BVCBM is only able to capture the growth pattern of tumours that keep growing or stay at a stable size, and it lacks the ability to capture more complicated growth patterns, such as the shrinkage of a tumour. Because no event in BVCBM removes a cell, the model is misspecified for data generated with cell loss. In this case, the posterior approaches the pseudo-true parameter value, i.e. the value whose simulations best match the observed data (Frazier et al. 2020), and this value need not have a correct biological meaning. Existing methods for model misspecification in SBI mainly address the case where the model cannot reproduce the data (Frazier and Drovandi 2021; Ward et al. 2022; Schmitt et al. 2024; Kelly et al. 2024). However, a model can also reproduce the data closely with a mechanism that differs from the one that generated them (Kennedy and O’Hagan 2001; Brynjarsdóttir and O’Hagan 2014). A good posterior predictive check is therefore necessary, but not sufficient, for a correct biological interpretation.

There is therefore a need to revise the cellular rules of the VCBM so that untreated growth results from cell loss as well as proliferation. To address this gap, we develop the Tumour Voronoi-cell Model (TVCM). TVCM keeps the Voronoi geometry of BVCBM, but replaces its prescribed switching time with a switching mechanism that is driven by the tumour size and the local oxygen level, which govern the length of the cell cycle, that is, the time a cell needs before it divides. TVCM also adds cell loss: cells at the tumour surface can be killed, cells that lack oxygen die, and dead cells are then cleared from the tumour. In this paper, we fit both models to synthetic data generated by each of them, to two *in vivo* mouse pancreatic tumour volume series that were used to calibrate BVCBM (Wade et al. 2020; Wang et al. 2024a), and to three organoid area series (Kulkarni et al. 2024; Ferreira et al. 2025). We then use Bayesian uncertainty quantification to ask which cellular dynamics each model’s posterior implies, and not only whether its predictions match the data.

The results show that slow growth or a stable tumour size can result from fast proliferation balanced by cell loss, whereas a model without cell loss explains the same data by stopping ordinary division and relying on invasion. This means that, when a key mechanism is missing, calibration can still achieve a high goodness-of-fit, but the posterior concentrates on parameter values with a wrong biological meaning. For the mouse tumours, both models fit the data well, but the posterior of BVCBM places the invasion probability far above the value estimated for a pancreatic VCBM (Jenner et al. 2023). Even though all models are wrong (Box 1976), the cellular rules of a model must include the mechanisms that its parameters are used to explain.

This paper contains three key contributions. Firstly, we develop TVCM, which revises the cellular rules of the VCBM so that growth, a stable size and shrinkage of the tumour arise from one set of cellular rules. Secondly, we design a simulation study under deliberate model misspecification, in which both models are calibrated to data generated by each of them, and we fit both models to *in vivo* mouse tumour volumes and organoid areas and compare the posteriors with reference values. Thirdly, we provide TVCM and BVCBM as a pair of models with known mechanisms, which form a test bed for diagnostics and robust SBI methods that address this form of model misspecification.

We now describe the structure of the paper. In Section 2, we describe the two models and their observation rules, derive the consequences of the revised cellular rules for proliferation, loss and the timing of a transition, and describe the prior distributions and the calibration methods. In Section 3, we first introduce the synthetic and the experimental data and the way we compare the posteriors. We then present the posterior predictive distributions and the marginal posteriors for the synthetic and the experimental data. In Section 4, we discuss the biological implications of our findings, the limitations of our study and directions for future research.

## 2 Methods

### 2.1 Cellular models and observations

Here, we provide a brief description of BVCBM (Wang et al. 2024a) and focus on TVCM. Both models are built on the framework of VCBM (Jenner et al. 2020), in which each cell is represented by its centre and a Voronoi tessellation of the centres defines the shape of each cell and its neighbours. The interaction of neighbouring cells is governed by Hooke’s law, and the cells move under the resulting forces as they divide and migrate (Meineke et al. 2001; Schaller and Meyer-Hermann 2005; Bock et al. 2010; Jenner et al. 2020; Wang et al. 2024a). The tumour is surrounded by background sites. In BVCBM, these sites represent healthy tissue (Wang et al. 2024a). In TVCM, these sites are never converted into tumour agents, and we refer to them as the medium, as for an organoid in culture. This geometry is shared by the two models. They differ in their cellular rules, which we describe below. For more details of the rules and the mechanics, see Supplementary Section S1.

The BVCBM proposed by Wang et al. (2024a) considers a two-dimensional Voronoi geometry (Fig. 1) to capture the growth and migration of cells and the interactions between the different cell states. Lengths are measured in model units, and the physical length of one model unit is chosen for each type of data (see Section 3.1). Depending on this length, a cell of the model represents a single cell or a group of cells. For this reason, we refer to the cells of both models as agents.

**Figure 1:**
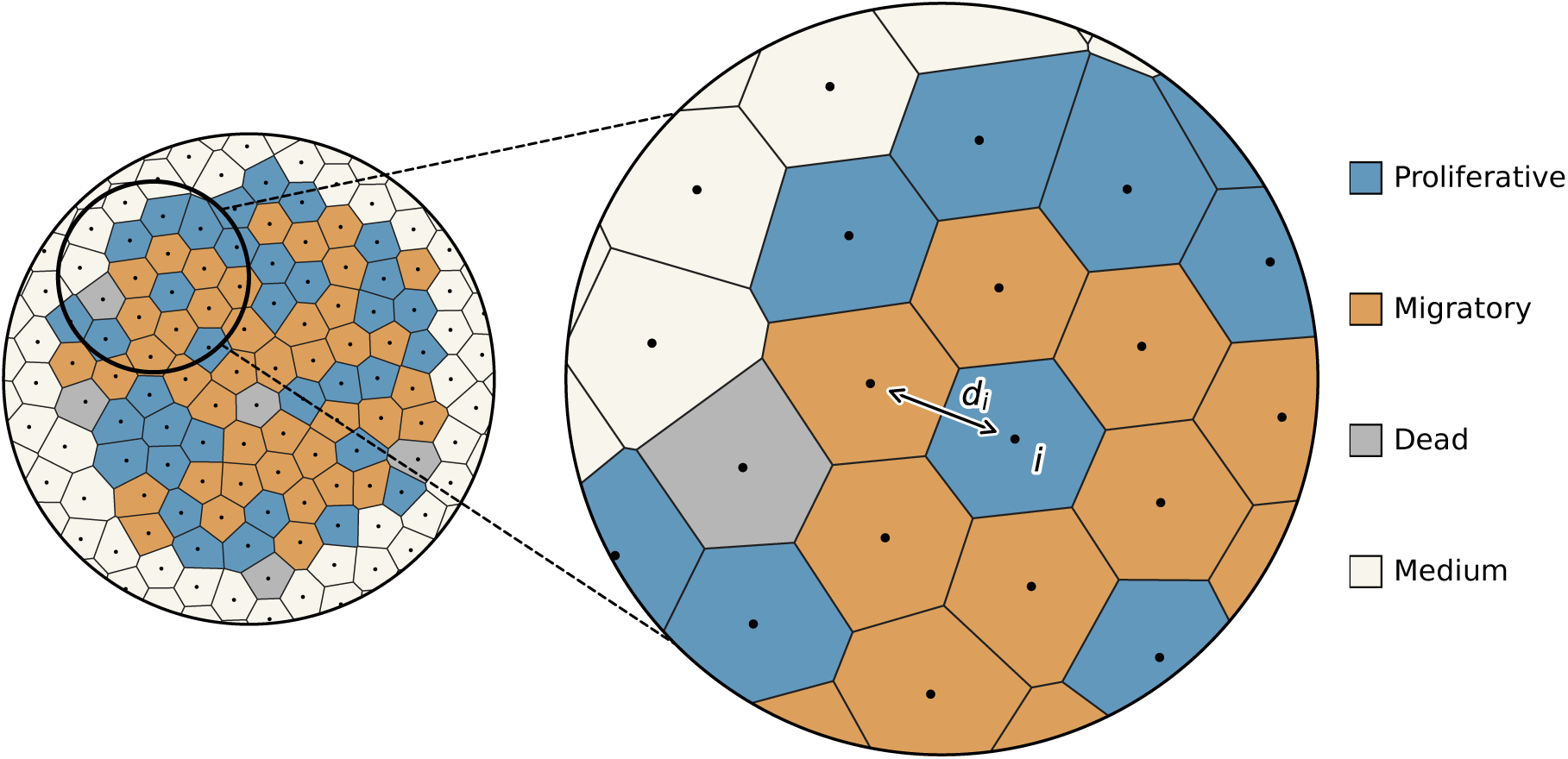
Voronoi geometry of a TVCM simulation: the whole tumour (left) and a local enlargement (right). Blue: proliferative cells; orange: migratory cells; grey: dead cells awaiting clearance; cream: medium. Black points mark cell centres; *d_i_* is the distance of cell *i* from the nearest boundary cell.

#### BVCBM

In BVCBM, the parameters can change value at a switching time (Wang et al. 2024a). Each phase has four parameters: the hourly probability of division *p*_0_, the maturation age *g* that a new agent needs before it can divide, the proliferative depth *d*_max_ and the hourly probability of invasion *p*_psc_. The depth is measured in model units, where the resting distance between neighbouring centres is fixed in the implementation at about three model units. We use the subscripts 1 and 2 for the values before and after the switch. In ordinary division, a mature agent whose centre lies within a distance *d*_max_ of the nearest boundary agent divides with probability *p*_0_, provided that it is not too crowded by its neighbours. In invasion, the daughter of a tumour cell replaces a healthy neighbour at the tumour boundary (Wang et al. 2024a), and the new tumour agent can divide and invade in turn. In the released implementation (Wang et al. 2024a), the depths are rounded down to integers and invasion does not wait for maturation. Hence, when the depth is below one model unit, no agent can divide by ordinary division and the tumour can only grow by invasion. The switch occurs on a whole day *D_τ_*, where day 1 is the first observation. As in Wang et al. (2024a), we assume that no cells die in BVCBM.

#### TVCM

In TVCM, we replace the prescribed switching time by a response of each agent to the live tumour size and to the local oxygen level. Let *N* be the number of living tumour agents and *A*_live_ = *a*_0_*N* the live tumour area, where *a*_0_ is the area of one site of the initial lattice. For an agent at distance *d_i_* from the nearest boundary agent, we define

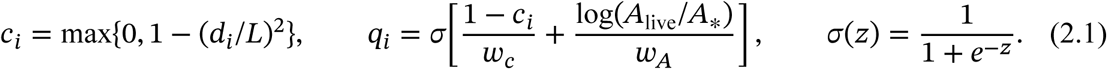

Here, the oxygen level *c_i_* plays the role of a chemical field, i.e. it equals one at the tumour boundary and decreases with depth. For simplicity, we use this geometric approximation instead of solving a reaction–diffusion equation for oxygen. The gate *q_i_* combines the oxygen level of the agent with the live tumour area, which acts as a biological signal shared by all agents. The gate lies between zero and one, and it increases as the tumour grows or as the oxygen level of the agent falls.

Four parameters control the gate. The penetration length *L* determines how deep oxygen reaches into the tumour, as the oxygen level decreases to zero at depth *L*. The width *w_c_* determines how strongly a lack of oxygen increases the gate. When *w_c_* is small, a lack of oxygen can bring the gate of an agent deep inside the tumour close to one, whereas for a large *w_c_* the oxygen level has only a small effect on the gate. The size scale *A*_∗_ is the live area at which the gate of an agent at the boundary equals 1/2. In other words, the gate of such an agent is below 1/2 when the tumour is smaller than *A*_∗_ and above 1/2 when it is larger. The width *w_A_* determines how quickly the gate changes with the tumour size. When *w_A_* is close to its lower bound, the gate changes from close to zero to close to one over a small relative change in tumour size around *A*_∗_. This is similar to the switch of BVCBM, although it is triggered by the tumour size and not by time. When *w_A_* is large, the gate changes only slowly as the tumour grows.

The gate governs the length of the cell cycle. Following Smith and Martin (1973), we assume that the cell cycle consists of a deterministic maturation time and a random waiting time,

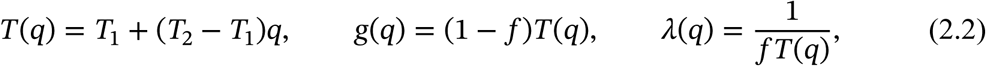

where *T*(*q*) is the reference cycle length, *g*(*q*) is the maturation time and *λ*(*q*) is the division rate of a mature agent. The parameter *T*_1_ is the cycle length when the gate is zero, i.e. for a well-oxygenated agent in a small tumour, and *T*_2_ is the cycle length when the gate is one. We do not impose an order on *T*_1_ and *T*_2_, i.e. the cell cycle may become shorter (*T*_2_ < *T*_1_) or longer (*T*_2_ > *T*_1_) as the gate increases. The parameter *f* is the fraction of the cycle spent waiting. For an agent that is not compressed, it does not change the mean length of the cycle, which is *T*(*q*), but how variable the cycle is. For a small *f*, an agent divides at an age close to *T*(*q*), and for a large *f* the age at division varies strongly between agents. A more variable cycle also makes the number of agents grow somewhat faster at the same *T*(*q*).

In the simulation, each agent carries a maturity, which is zero at birth and increases by Δ*t*/*g*(*q_i_*) in each step of length Δ*t*. The agent is mature once its maturity reaches one. A mature agent that is not too crowded divides with hourly probability [1 − *e*^−*λ*(*q_i_*)^]*e*^−*k_p_P_i_*^, where *P_i_* measures how much the agent is compressed by its neighbours. The parameter *k_p_* controls how strongly this compression reduces the probability of division. When *k_p_* is small, a compressed agent divides almost as often as a free one. When *k_p_* is large, a compressed agent almost never divides, so that division mainly occurs where the agents have space. Daughters start with zero maturity and inherit the state of the parent. We also assume that an agent becomes senescent after 100 divisions.

An agent is either in a proliferative or in a migratory state. A proliferative agent becomes migratory at rate *q_i_*/*τ*_sw_ and a migratory agent returns to the proliferative state at rate (1−*q_i_*)/*τ*_sw_, where *τ*_sw_ = 1h. Hence, the gate also determines how much of its time an agent spends in the migratory state. Agents in both states can mature and divide. A migratory agent additionally moves with velocity scale *v*, i.e. a larger *v* means that a migratory agent travels further in each hour. The direction of this movement combines a component towards the nearest boundary agent, with weight *χ*, and a random component, with weight *1 – χ* (Othmer et al. 1988). For *χ = 1*, a migratory agent inside the tumour moves towards the nearest boundary agent, and this directed movement stops once it is itself at the boundary. For *χ = 0*, it moves in a random direction. Unlike BVCBM, TVCM has no invasion, i.e. the tumour expands only through division and movement.

In addition, cells can die in TVCM. We assume that a living agent in contact with the medium or with a dead agent belongs to the tumour surface, and such an agent is killed with hourly probability *κ*. Since only surface agents can be killed, the killing has a relatively larger effect on a small compact tumour, in which a larger fraction of the agents is at the surface. An agent with *c_i_* < 0.05 dies from hypoxia, which occurs at a depth close to *L*. Dead agents stay in the tumour until they are cleared (Kerr et al. 1972), which takes 12 hours on average. Since the model contains neither immune cells nor a drug, *κ* represents an effective rate of cell loss at the tumour surface. The cellular events of TVCM are illustrated in Fig. 2, and Table 1 summarises how each of the eleven parameters of TVCM controls the model.

**Figure 2:**
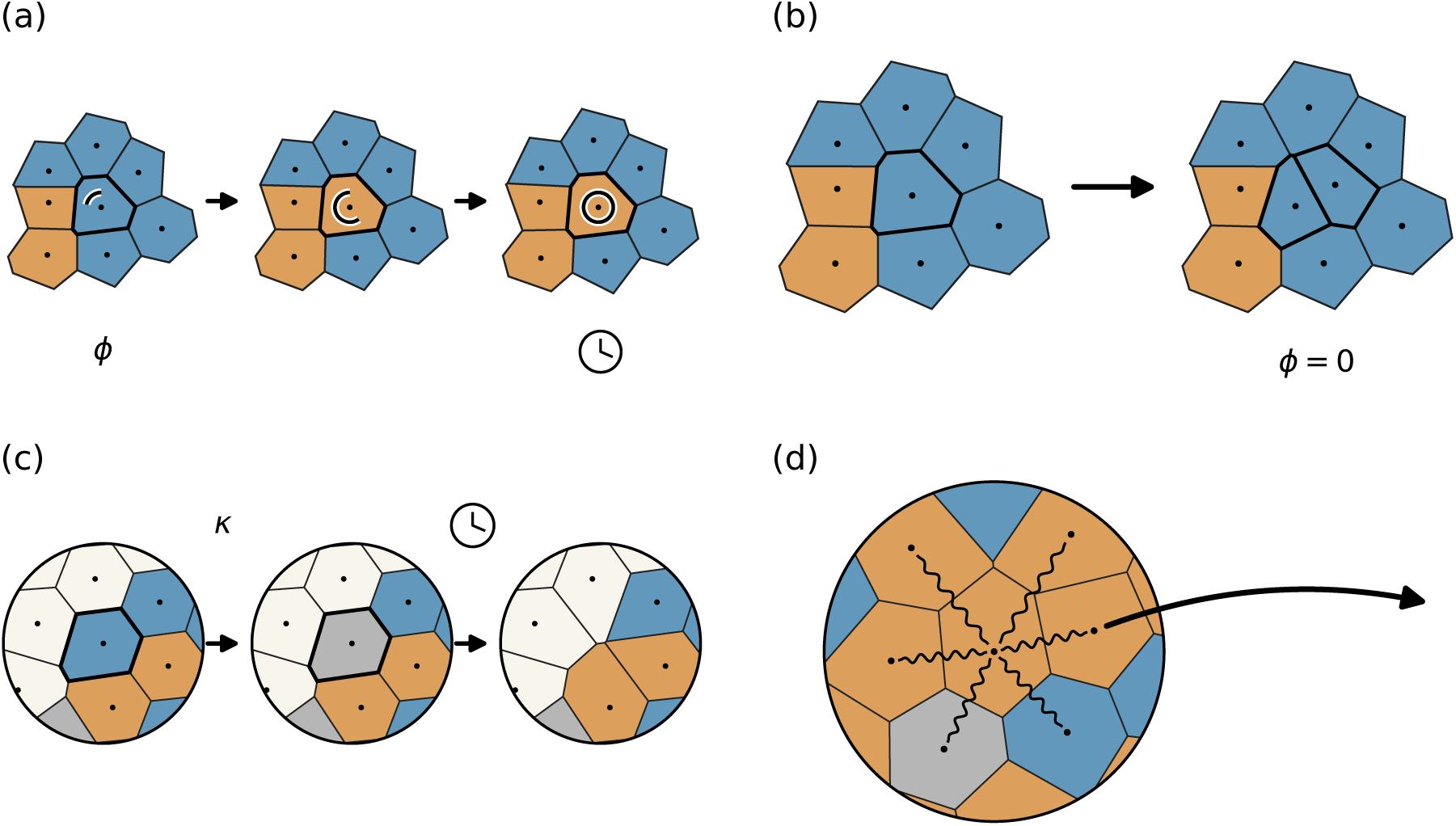
Schematic of the cellular events in TVCM: (a) maturity during switching between the proliferative and migratory states; (b) division; (c) killing of a surface cell, followed by clearance; (d) passive mechanics and active motion. Arcs around the highlighted cell centre show accumulated maturity.

**Table 1:** The eleven parameters of TVCM and how each of them controls the model.

| Parameter | Meaning | Effect on the model |
|---|---|---|
| *T*<sub>1</sub> | Cycle length at gate zero (h) | How fast a well-oxygenated agent in a small tumour divides; a larger value means slower division. |
| *T*<sub>2</sub> | Cycle length at gate one (h) | How fast an agent divides once its gate is close to one, e.g. in a large tumour. |
| *f* | Fraction of the cycle spent waiting | How variable the cycle is; for an agent that is not compressed, the mean cycle length does not change. |
| *k*<sub>*p*</sub> | Contact inhibition | How strongly compression by the neighbours reduces the probability of division. |
| *A*<sub>\*</sub> | Size scale of the gate | Tumour size at which the gate of a boundary agent is 1/2. |
| *w*<sub>*A*</sub> | Size width of the gate | How quickly the gate changes with tumour size; a value near the lower bound is close to a switch. |
| *L* | Oxygen penetration length | How deep oxygen reaches; an agent at a depth of about *L* or more dies from hypoxia. |
| *w*<sub>*c*</sub> | Oxygen width of the gate | How strongly a lack of oxygen increases the gate. |
| *κ* | Killing probability (per hour) | Loss of agents at the tumour surface. |
| *v* | Velocity scale of migration | How far a migratory agent moves per hour. |
| *χ* | Directed fraction of migration | Direction of the movement, from random (*χ* = 0) to straight towards the boundary (*χ* = 1). |

#### Measured size

The two types of data require different observation rules. For the organoids, we compute the area of the largest connected region of living agents, with enclosed holes filled, at the image pixel size of 2.82 μm. For the mouse tumours, we follow Wang et al. (2024a) and compute the caliper volume *V* = *LW*^2^/2, where *L* is the longest dimension of the tumour and *W* is its extent in the perpendicular direction. In this volume, dead agents that have not been cleared are part of the measured tumour. For a tumour of fixed shape, packing and fraction of dead agents, the area is proportional to the number of living agents and the caliper volume approximately to its power 3/2. We use this relation in Section 3.1 to convert volume doubling times.

### 2.2 Mathematical consequences of the revised mechanisms

Prior to calibrating the models, we look at what the revised rules imply for the number of cells and for the timing of a change in growth. The derivations, together with further results, are given in Supplementary Section S2.

#### Balance of proliferation, death and clearance

Let *D* be the number of dead agents that have not been cleared, and let *B*, *H*, *K* and *R* be the numbers of divisions, hypoxic deaths, surface killings and clearances in one TVCM step. Then

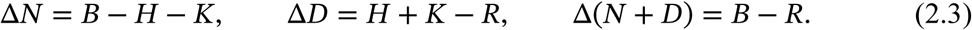

This shows that the number of living agents can remain constant on average while many cells divide and die, as long as the divisions balance the deaths. This is one way in which TVCM can produce a tumour of stable size. In BVCBM, we have *H* = *K* = *R* = 0 and invasion adds further agents. Hence, the number of tumour agents can never decrease.

#### Effective switching time

The switching time of BVCBM is prescribed, whereas in TVCM a change in growth is triggered by the tumour size. To see how the two are related, consider a tumour of size *A* that grows according to Ȧ = *G*(*A*, *q*), and let *F*_1_(*A*) = *G*(*A*, 0) and *F*_2_(*A*) = *G*(*A*, 1) be the growth laws with a gate of zero and one. Assume that the tumour starts at a size *A*_0_ below a threshold *A_c_* and that the gate changes from zero to one at this threshold. Then the tumour follows *F*_1_ until the time

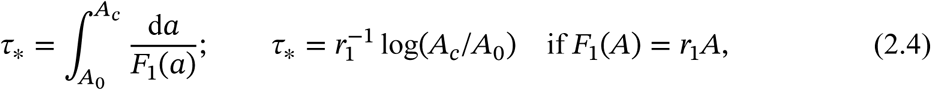

and *F*_2_ afterwards. In other words, a change that is triggered by the tumour size looks like a switch at the time *τ*_∗_, which we call the effective switching time. For the smooth gate of Eq. (2.1), the change is not instantaneous. However, Eq. (2.4) still holds up to an error of the order of the gate width, where the threshold at a fixed oxygen level *c* is *A_c_* = *A*_∗_ exp[−*w_A_*(1 −*c*)/*w_c_*]. Note that *τ*_∗_ depends on the initial size *A*_0_.

### 2.3 Initialisation and priors

Both models are initialised by growing a small tumour until its measured size first reaches the initial observation *y*_0_. The trajectory is then recorded from that configuration. As in Wang et al. (2024a), BVCBM starts from a single tumour agent. For TVCM, the initial ages of the agents are drawn from the stable age distribution of a growing population (Powell 1956).

We use independent uniform priors for all parameters. For TVCM, the priors are *T*_1_, *T*_2_ ∈ [6,600] hours, *κ* ∈ [10^-4^,0.1],*k_p_* ∈ [0.01,10], *w_A_* ∈ [0.05,5], *w_c_* ∈ [0.05,1], *f* ∈ *[0.05, 0.95]* and *χ* ∈ *[0,1]*, and the priors of the spatial parameters scale with the model unit. For BVCBM, we follow Wang et al. (2024a). The probabilities of division and invasion are uniform on (0,1) and the depths are uniform on (0,50) model units. The maturation ages are uniform up to the length of the series, and the switching day is uniform over the observation days after the first. We use the same priors for all data sets, i.e. we do not assume in advance whether the cell cycle becomes shorter or longer with size or whether cells are lost. For more details of the initialisation and the complete list of priors, see Supplementary Sections S2 and S3.

### 2.4 Bayesian inference with intractable likelihood

In Bayesian inference, the posterior distribution of the parameters *θ* is given by *p*(*θ* ∣ *y*) ∝ *p*(*y* ∣ *θ*)*p*(*θ*), where the prior distribution *p*(*θ*) is updated by the observations *y* = (*y*_1_, …, *y_K_*) through the likelihood function *p*(*y* ∣ *θ*). Here *y* contains the observations after the first one, and the first observation *y*_0_ is used for the initialisation. The likelihood function of both models is intractable, because it requires an integral over all unobserved configurations and events. However, it remains feasible to generate simulations from the models. We therefore calibrate BVCBM with sequential Monte Carlo ABC (SMC-ABC) and TVCM with preconditioned NPE (PNPE) (Wang et al. 2024c).

#### SMC-ABC

ABC avoids the evaluation of the likelihood function (Sisson et al. 2018). The idea is to simulate data *x* from the model for many parameter values and to keep the parameter values whose simulated data are close to the observed data. We measure the closeness with the discrepancy

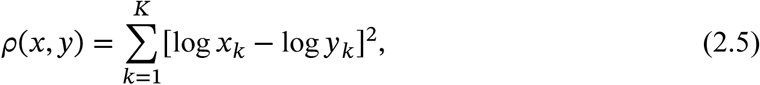

which compares the logarithms of the simulated and observed sizes, as in Wang et al. (2024a). For a tolerance *ε*, the approximate posterior implied by ABC is

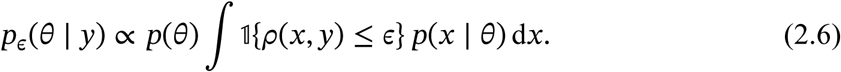

SMC-ABC samples from a sequence of these approximate posteriors with decreasing tolerances *ε*_1_ ≥ *ε*_2_ ≥ ⋯ ≥ *ε_T_* (Toni et al. 2009; Drovandi and Pettitt 2011). We use the SMC-ABC sampler of the pyABC package (Klinger et al. 2018) with N=1000 particles. The first population is drawn from the prior. In each later population, a particle is drawn from the previous population and perturbed with a kernel that is fitted to the previous population. The perturbed particle is kept when the discrepancy of its simulation does not exceed the tolerance, and the kept particles are weighted to correct for the kernel. The first tolerance is the median discrepancy of *N* simulations from the prior, and each later tolerance is the weighted median discrepancy of the previous population. Note that this sampler weights the perturbed particles by importance sampling (Toni et al. 2009), whereas the replenishment algorithm of Drovandi and Pettitt (2011), which was used in Wang et al. (2024a), moves the particles with an MCMC kernel.

For BVCBM, we schedule thirty populations and use the latest saved population of each fit, which lies between population 16 and population 27 (Supplementary Section S3.5). We choose SMC-ABC for BVCBM because it gave better predictions than a neural likelihood method for noisy observations in Wang et al. (2024b).

#### PNPE

Sequential NPE (SNPE) learns a conditional density estimator *q_φ_*(*θ* | *x*) from pairs of parameter values and simulations, and it then evaluates this estimator at the observed data to approximate the posterior (Papamakarios and Murray 2016; Greenberg et al. 2019). When the first round of SNPE draws the parameter values from the prior, many simulations are far from the observed data, and the estimator can be inaccurate for a complex model such as an ABM (Wang et al. 2024c). PNPE therefore starts SNPE from a proposal distribution that is already close to the posterior, which is obtained from a short run of SMC-ABC and an unconditional density estimator (see Algorithm 1).

Firstly, we run SMC-ABC for *T* = 10 populations of *N* = 1000 particles, as described above. This gives weighted samples 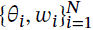 from the approximate posterior (2.6) with tolerance *ε_T_*.

Secondly, we train an unconditional density estimator *q_ψ_* (*θ*) on these samples. We first transform each parameter to an unconstrained scale. The estimator is a neural spline flow (Durkan et al. 2019), which we implement with the nflows package (Durkan et al. 2020). We train it by maximising the weighted log-likelihood of the SMC-ABC samples,

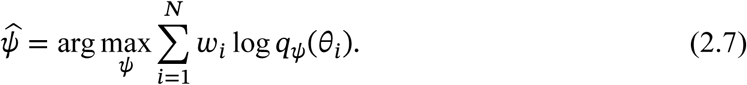

We then sample from 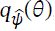, which is the proposal distribution 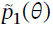 of the first round of SNPE-C.

**Algorithm 1.**
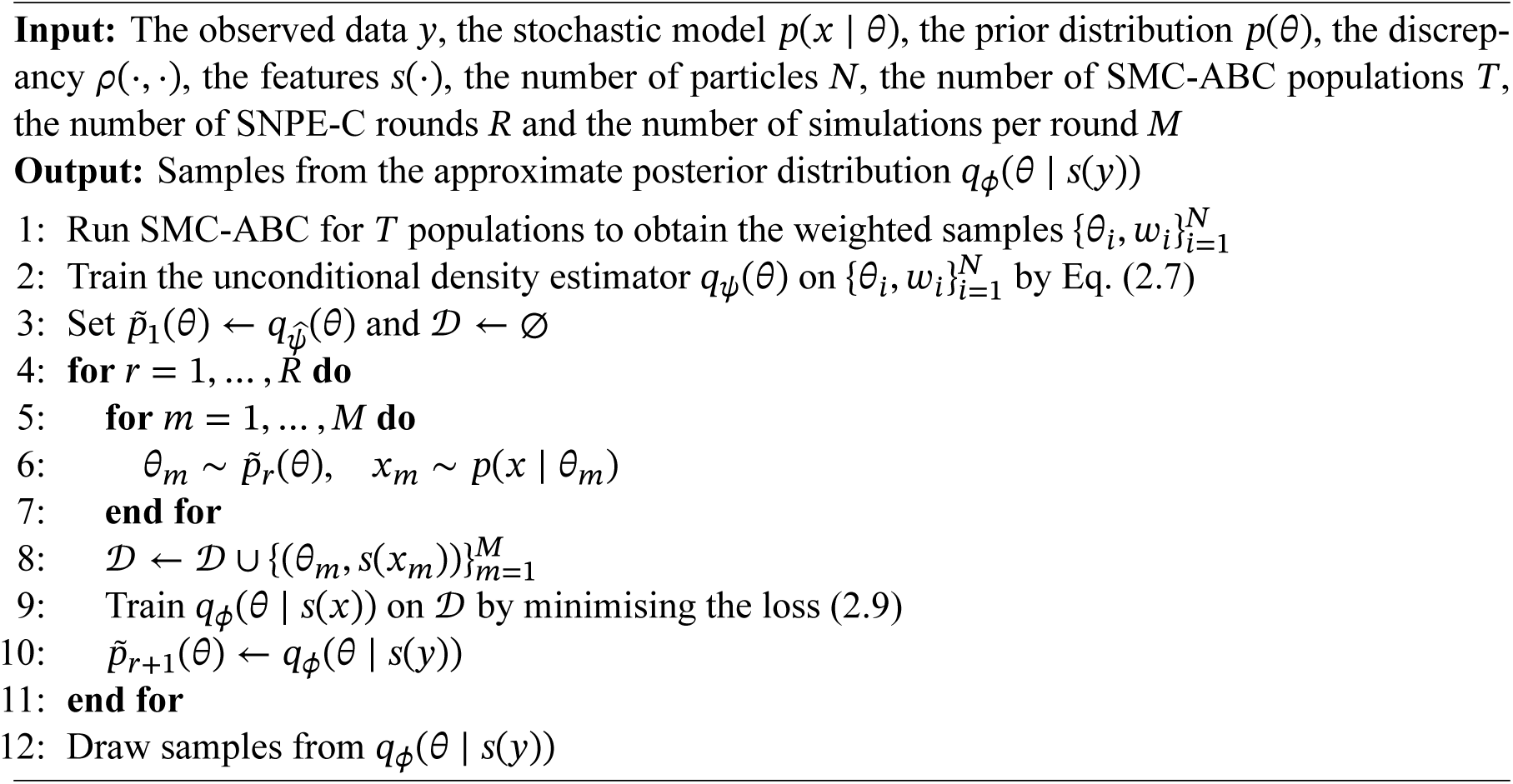
PNPE (Wang et al. 2024c)

Thirdly, we run R = 3 rounds of SNPE-C (Greenberg et al. 2019) with the sbi package (Tejero-Cantero et al. 2020), and we use a neural spline flow (NSF) as the conditional density estimator. In round *r*, we draw *M* = 10,000 parameter values from the proposal *p̃_r_*(*θ*) and simulate one trajectory *x* from each. The neural network uses the features

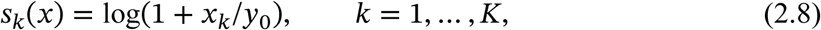

which describe the whole trajectory after the first observation and are also defined when a simulated tumour goes extinct. We train the estimator *q_φ_*(*θ* <u>∣ *s*(</u>*x*)) on all pairs simulated so far. As the parameter values are drawn from the proposal and not from the prior, SNPE-C minimizes the loss

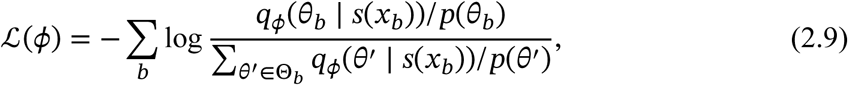

where the sum is over the training pairs (θ_b_,*x_b_*) and Θ*_b_* contains *θ_b_* together with other parameter values drawn from the same training batch. This loss corrects for the proposal, so that *q_φ_* approximates the posterior under the original prior. The estimator evaluated at the observed data, *q_φ_*(*θ* ∣ *s*(*y*)), is the proposal of the next round. After the last round, we draw 10,000 samples from *q_φ_*(*θ* ∣ *s*(*y*)).

We provide the detailed algorithms of the three components, together with their settings, in Supplementary Section S3.

For each TVCM fit, we simulate one posterior prediction from each of the 10,000 posterior samples. For each BVCBM population, we resample 1000 parameter vectors with the particle weights and simulate one prediction from each.

### 2.5 Numerical implementation

TVCM uses a time step of one minute, and BVCBM uses the hourly updates of its released implementation (Wang et al. 2024a). All computations run on a high-performance computing cluster. For both SMC-ABC and SNPE-C, we parallelise the simulations across 100 CPUs, and we train the unconditional density estimator of PNPE on an A100 GPU. Since some parameter values lead to very slow simulations, we stop a TVCM simulation after 300 seconds and replace it by a new draw from the current proposal. This may affect the sampled distribution. For further numerical settings, see Supplementary Section S3.4.

## 3 Results

In this section, we first introduce the synthetic and the experimental data in Section 3.1. In Section 3.2, we calibrate the two models to the synthetic data, for which the generating mechanism is known. This allows us to examine if both models are able to reproduce themselves. Additionally, we examine if each model can make a biologically meaningful interpretation by fitting data from a different model, which creates a deliberate model misspecification scenario. In the real data analysis in Section 3.3, we calibrate both models to the mouse and organoid data to validate the models in a real application.

### 3.1 Synthetic and experimental data

We calibrate both models to synthetic data, to *in vivo* mouse tumour volumes and to organoid areas. The data are briefly described below. The generating parameters of the synthetic data and the selection of the organoids can be found in Supplementary Section S4.

#### Synthetic data

We generate eight series of tumour volume with twenty daily measurements and no measurement noise (Fig. 3a–c). Each series is named by the model that generated it, where C denotes TVCM and Tau denotes BVCBM. Six series are generated by TVCM. Three of them, C_increase, C_stable and C_decrease, exhibit an increasing, a stable and a decreasing volume, and are generated with a cell cycle that becomes shorter with size (*T* _2_ < *T*_1_). The other three, C_increase_slowing, C_stable_slowing and C_decrease_slowing, exhibit the same three patterns with a cell cycle that becomes longer (*T* _2_ > *T*_1_). The remaining two series are generated by BVCBM, with a switch to slower growth on day 8 in Tau_fast_slow and to faster growth on day 12 in Tau_slow_fast. The series are selected so that both sets of cellular rules are represented with different growth patterns.

**Figure 3:**
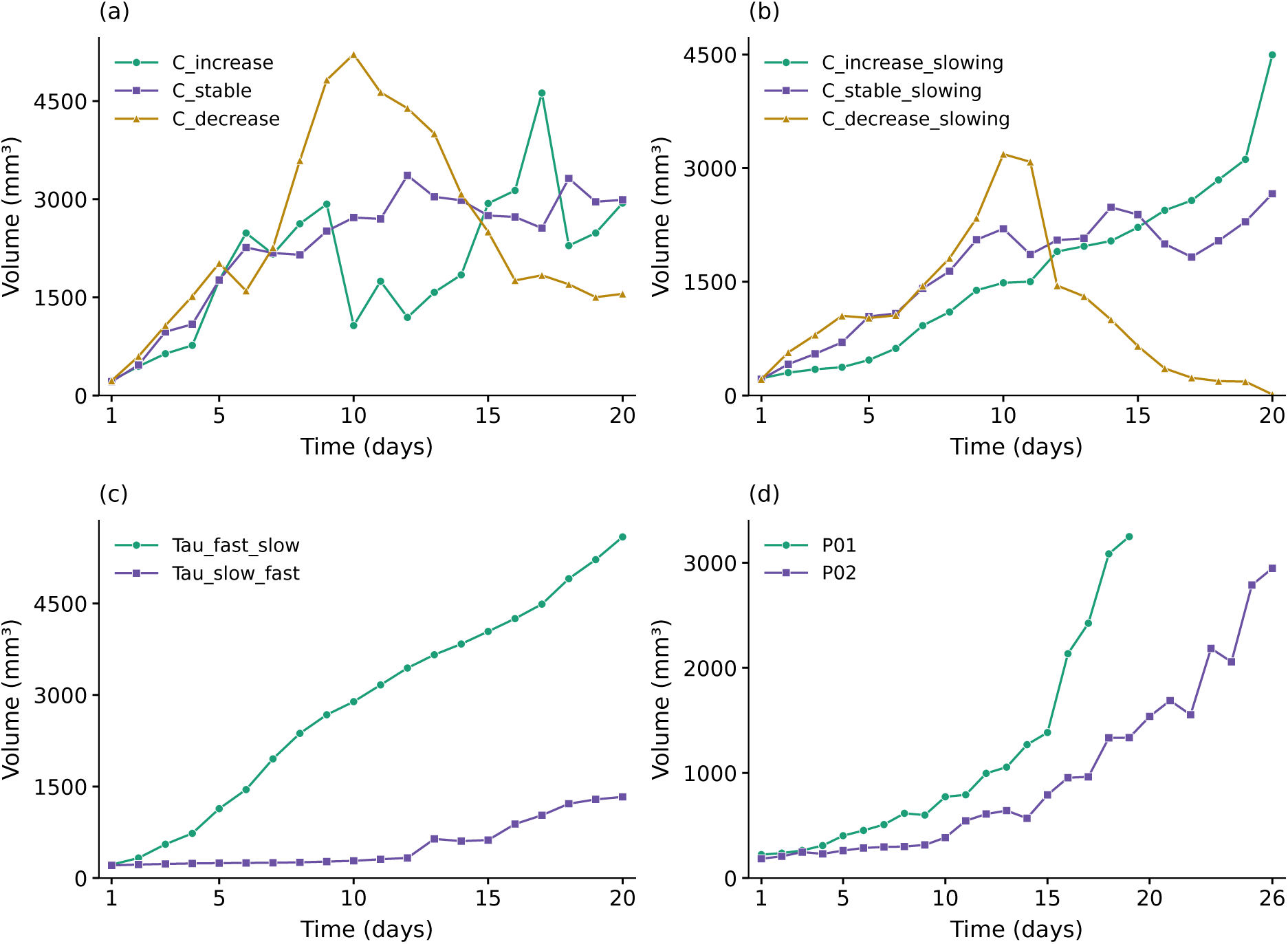
Volume data: (a) TVCM-generated series with *T*_2_ < *T*_1_; (b) TVCM-generated series with *T*_2_ > *T*_1_; (c) BVCBM-generated series; (d) mouse tumours P01 and P02. Day 1 is the first observation.

#### Mouse data

We use the tumour volumes of two mice, P01 and P02, from the *in vivo* pancreatic cancer data set (MIA PaCa-2 cells) that was used to calibrate BVCBM in Wang et al. (2024a) (Fig. 3d). We fit the first 19 daily observations of P01, during which the volume grows from about 220 to 3,250 mm^3^, and the first 26 of P02, during which it grows from about 180 to 2,950 mm^3^. For all tumour volume series, synthetic and mouse, one model unit corresponds to 172.8 *μ*m, so that an agent represents a group of cells rather than a single cell.

#### Organoid data

We also use three time series of organoid area from the public OrganoIDNet images and their consensus manual masks (Kulkarni et al. 2024; Ferreira et al. 2025), measured every two hours (Fig. 4). To obtain these series, we link the masks of the same organoid across consecutive images, and we select three organoids that exhibit different growth patterns. Organoid 00384 shows no net growth for 16 hours and then grows by about a half. Organoid 00426 grows 2.6-fold in 50 hours and then stays stable. The area of organoid 00976 stays near 1,550 *μ*m^2^, and its last four points fall about 15% below that value. The area is the pixel count of the mask multiplied by (2.82 *μ*m)^2^ and is used without smoothing. For the organoid areas, one model unit corresponds to 10 μm. Only in the figures, the second measurement of 00384 is replaced by the mean of its two neighbours. The source experiment includes co-cultures with immune cells, but the selected organoids have no treatment labels.

**Figure 4:**
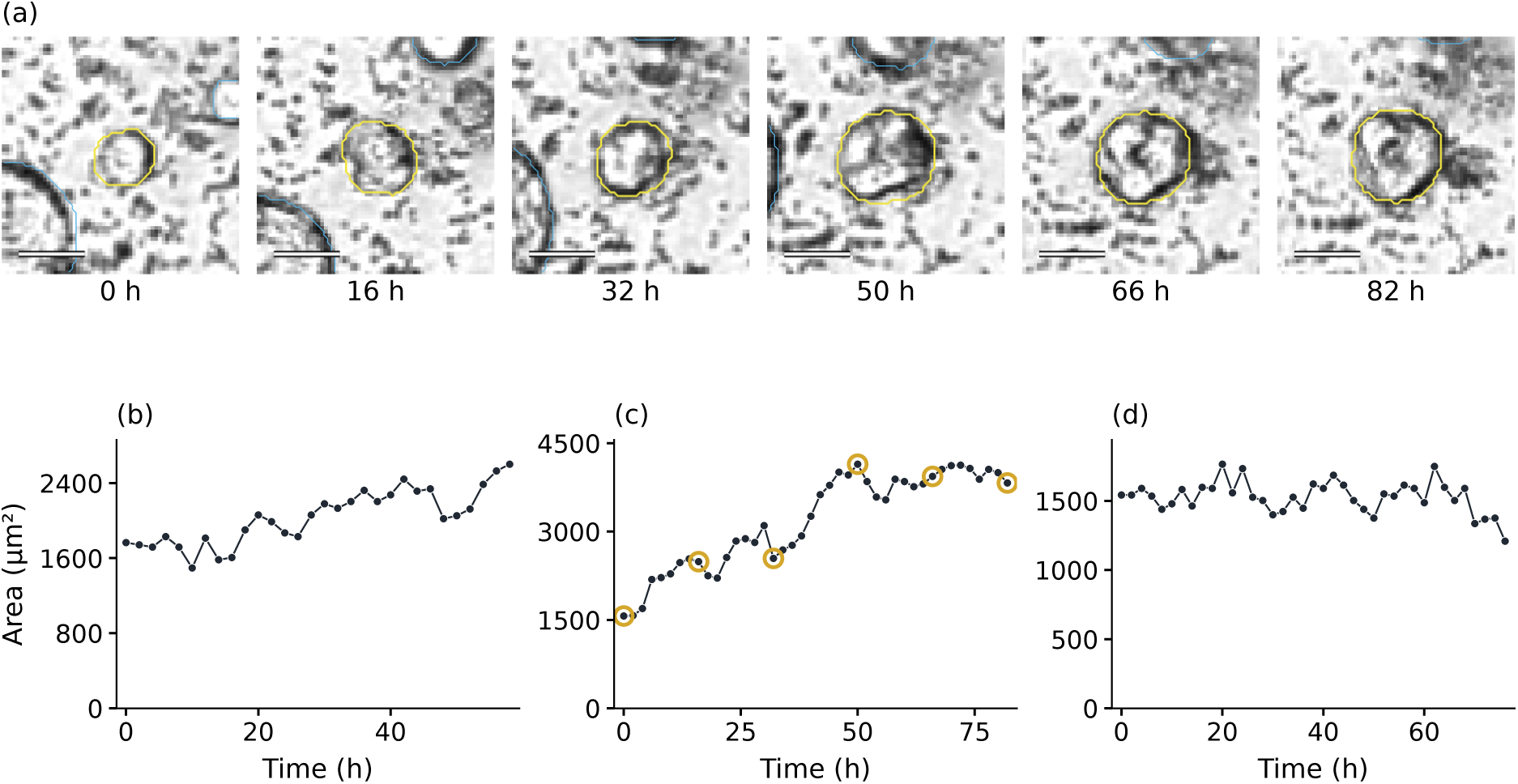
Organoid data: (a) organoid 00426 at six times (yellow outlines: consensus manual masks; scale bars, 50 μm), adapted from OrganoIDNetData (Kulkarni et al. 2024); (b–d) areas of organoids 00384, 00426 and 00976. Open circles in (c) mark the images in (a).

#### Comparing the posteriors

We first compare the posterior predictive distribution of each model with the data. We plot the median together with the central 75% and 95% prediction intervals (60% and 80% for TVCM on P01 in Fig. 10a). Simulations that never reach the first observed size are removed before the intervals are computed. This concerns about one in three TVCM simulations for organoid 00976 and at most about one in seven for the other fits (Supplementary Section S3.5). We then compare the marginal posteriors of the parameters that describe the cellular dynamics. For the synthetic data, we consider a parameter to be recovered when its generating value lies in the high-density region of the posterior (Wilson and Collins 2019; Simpson et al. 2020). The remaining posterior predictive distributions and marginal posteriors can be found in Supplementary Sections S5 and S6.

We also compare the posteriors with independent values from the literature, which are the only reference for the real data. For the invasion probability of BVCBM, we use the value of 10^−4^ per hour, which Jenner et al. (2023) estimated for the same event in their pancreatic VCBM by fitting the volumes of MIA PaCa-2 tumours grown in mice (Table C of their S1 Text). For the cell cycle, we use the *in vitro* doubling times of pancreatic cancer cell lines, which are about 40 hours for MIA PaCa-2 and 52 hours for PANC-1 (Deer et al. 2010).

For the mouse tumours, we also compute the doubling time of the cell number from the data. Since the caliper volume scales approximately with the power 3/2 of the cell number in the two-dimensional model, the cell number doubles 1.5 times more slowly than the volume. This gives a doubling time of about 7.0 days (168 hours) for P01 and 9.4 days (226 hours) for P02. In classical tumour kinetics, the observed doubling time of a tumour is usually longer than the potential doubling time of its cells, and the difference is attributed to cell loss (Steel 1967, 1977). We compare the observed doubling time with the maturation age *g*_1_ of BVCBM and the reference cycle *T*_1_ of TVCM. These are related to the potential doubling time but not identical to it, as the growth is also affected by crowding and, in BVCBM, by invasion.

### 3.2 Synthetic data analysis

We calibrate both models to each of the eight synthetic series. The posterior predictive distributions of the two models are shown in Figs 5 and 6. Figure 7 depicts the marginal posterior of the killing rate *κ* of TVCM, and Figs 8 and 9 show the marginal posteriors of the switching day, the depth after the switch and the invasion probability of BVCBM. The marginal posteriors of the other parameters can be found in Supplementary Section S6. We first consider each model fitted to its own data, and then each model fitted to the data generated by the other model.

**Figure 5:**
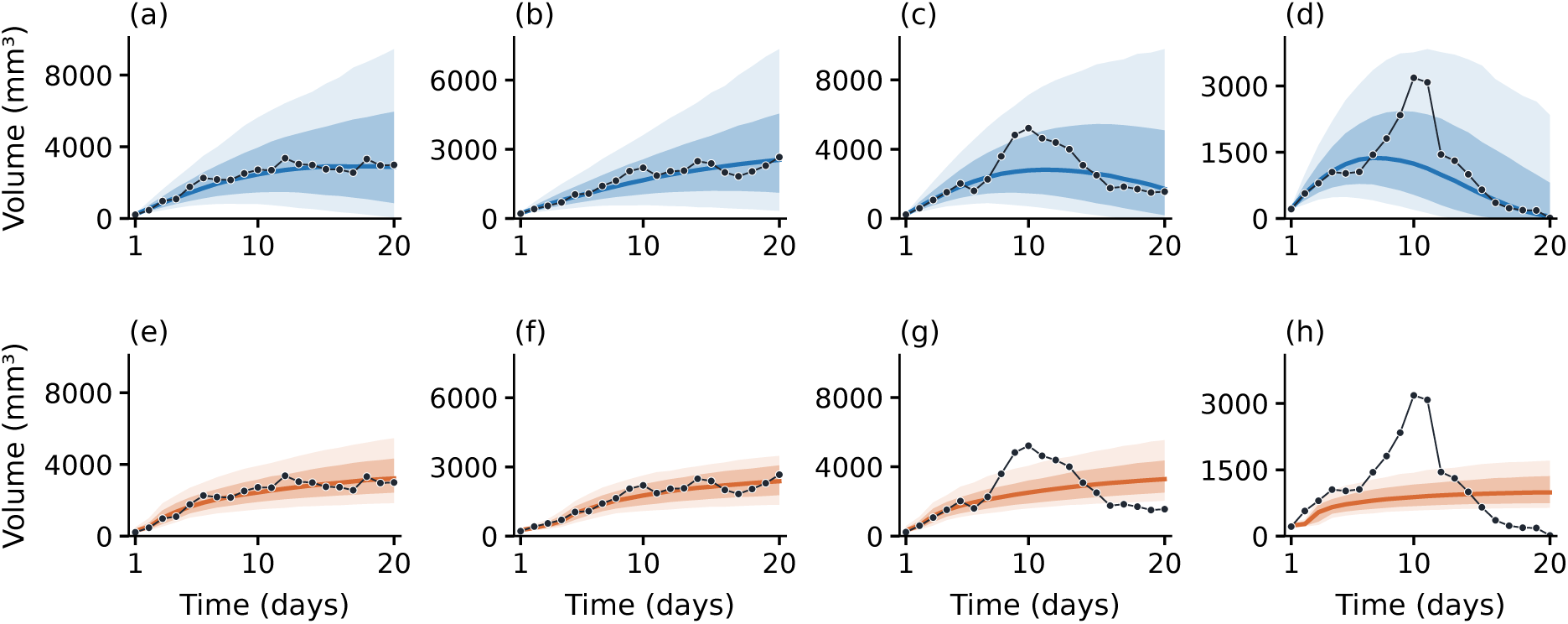
Posterior predictions for C_stable, C_stable_slowing, C_decrease and C_decrease_slowing by column: TVCM (a–d) above BVCBM (e–h). Points show data, curves show medians, and dark and light shading show central 75% and 95% intervals.

**Figure 6:**
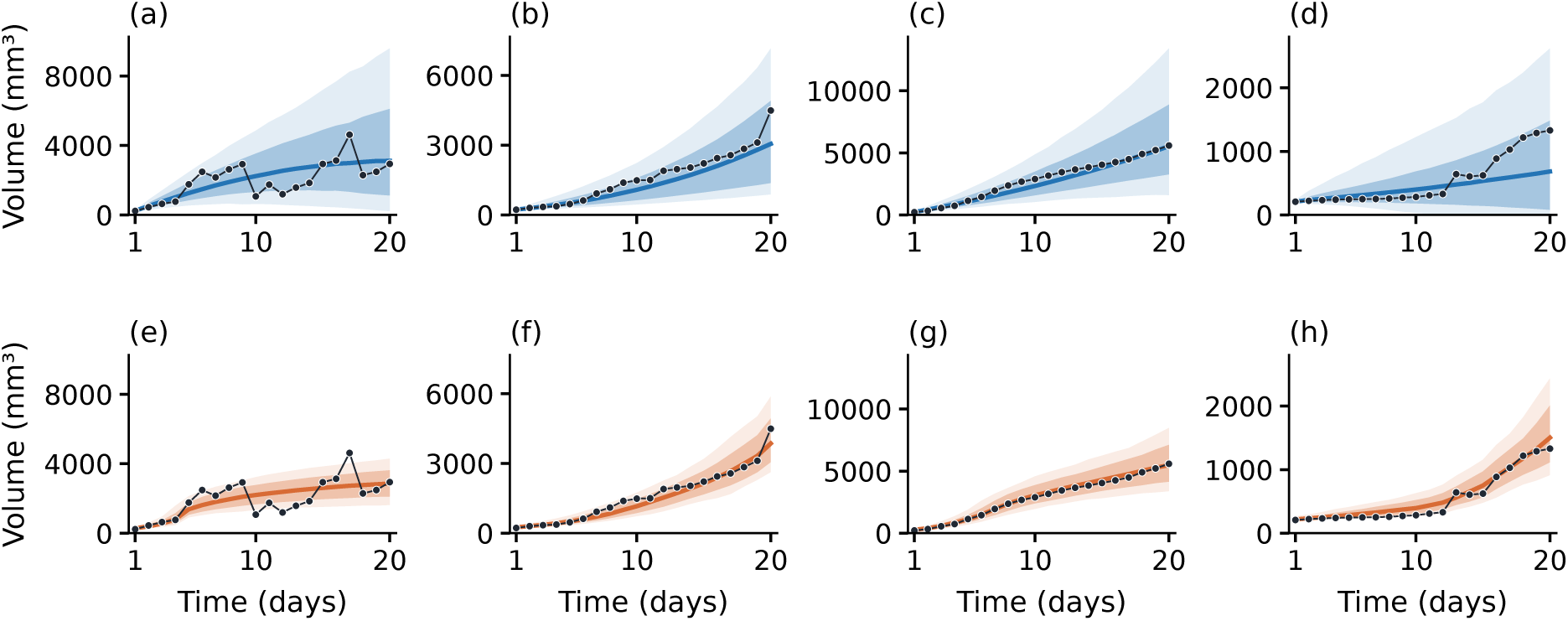
Posterior predictions for C_increase, C_increase_slowing, Tau_fast_slow and Tau_slow_fast by column: TVCM (a–d) above BVCBM (e–h). Points show data, curves show medians, and dark and light shading show central 75% and 95% intervals.

**Figure 7:**
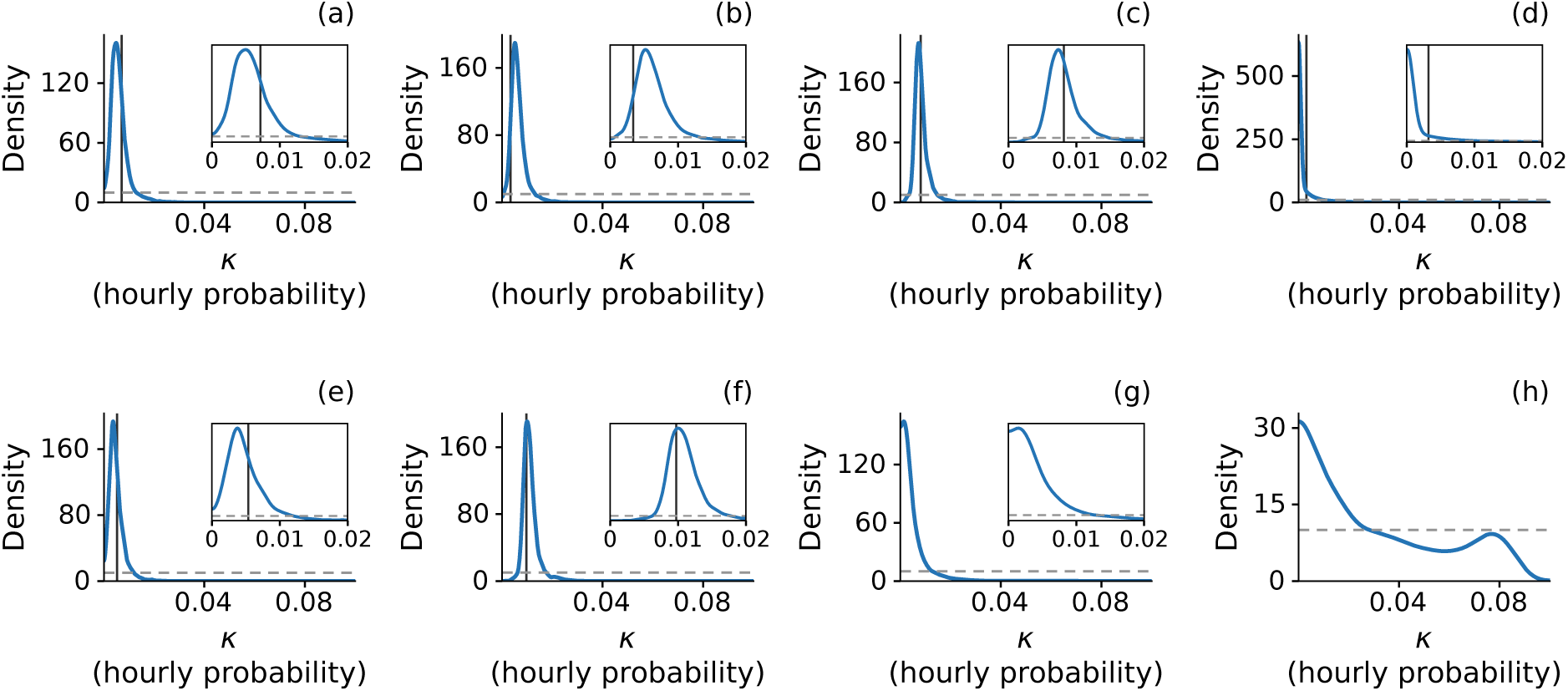
TVCM marginal posteriors of κ: (a) C_increase, (b) C_stable, (c) C_decrease, (d) C_increase_slowing, (e) C_stable_slowing, (f) C_decrease_slowing, (g) Tau_fast_slow and (h) Tau_slow_fast. Dashed lines show priors; vertical lines mark generating values. Insets (a–g) enlarge κ from 0 to 0.02 per hour on the same vertical scale. The BVCBM data (g, h) contain no killing.

**Figure 8:**
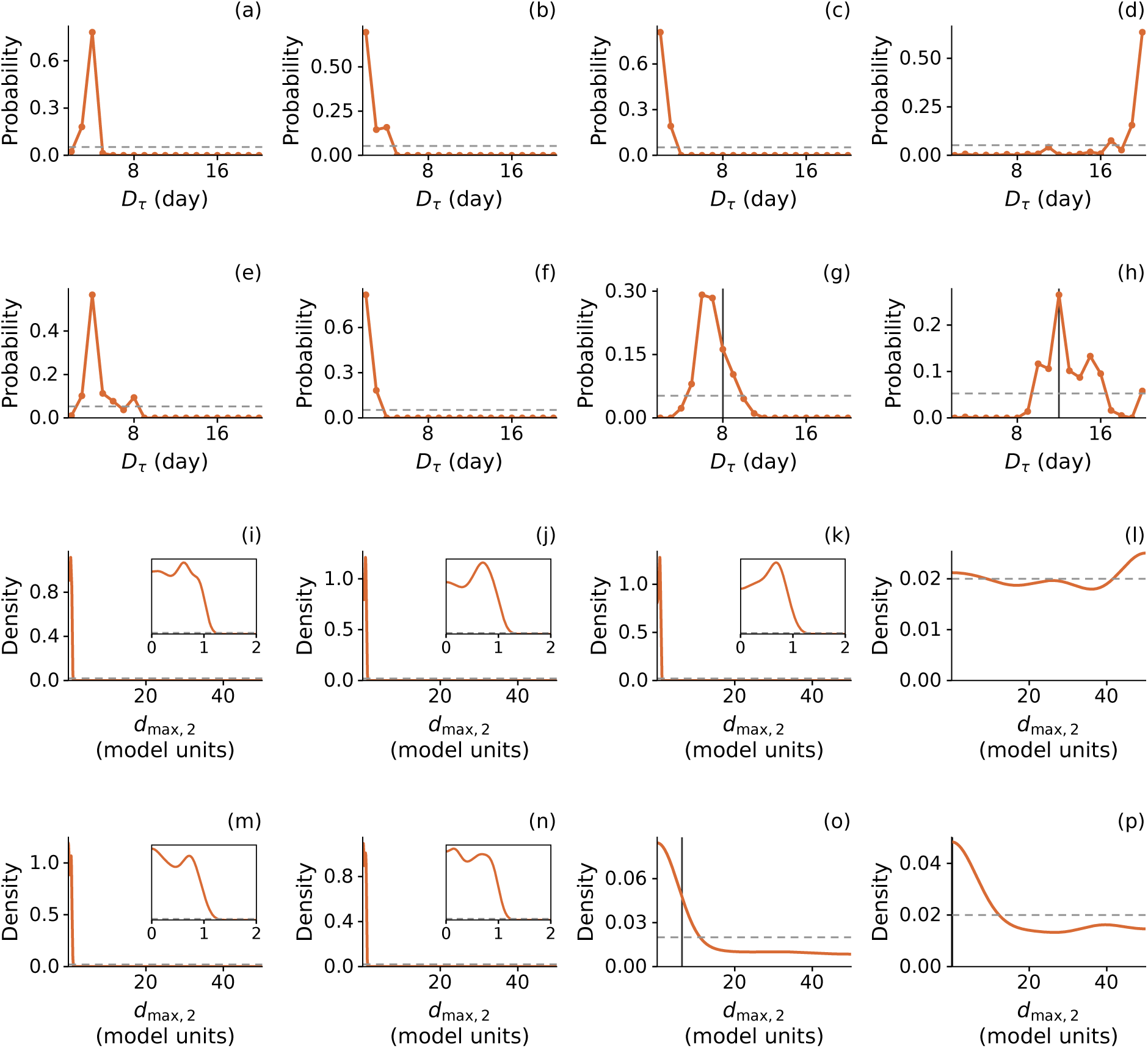
BVCBM marginal posteriors (latest SMC-ABC population) of the switching day D*_τ_* (a–h) and the depth after the switch d_max,2_ in model units (i–p) for C_increase, C_stable, C_decrease, C_increase_slowing, C_stable_slowing, C_decrease_slowing, Tau_fast_slow and Tau_slow_fast, in this order in each block. Dashed lines show priors; vertical lines mark generating values of the BVCBM data. Insets (i–k, m, n) enlarge depths from 0 to 2 model units on the same vertical scale; all posterior samples in these panels lie below one model unit.

**Figure 9:**
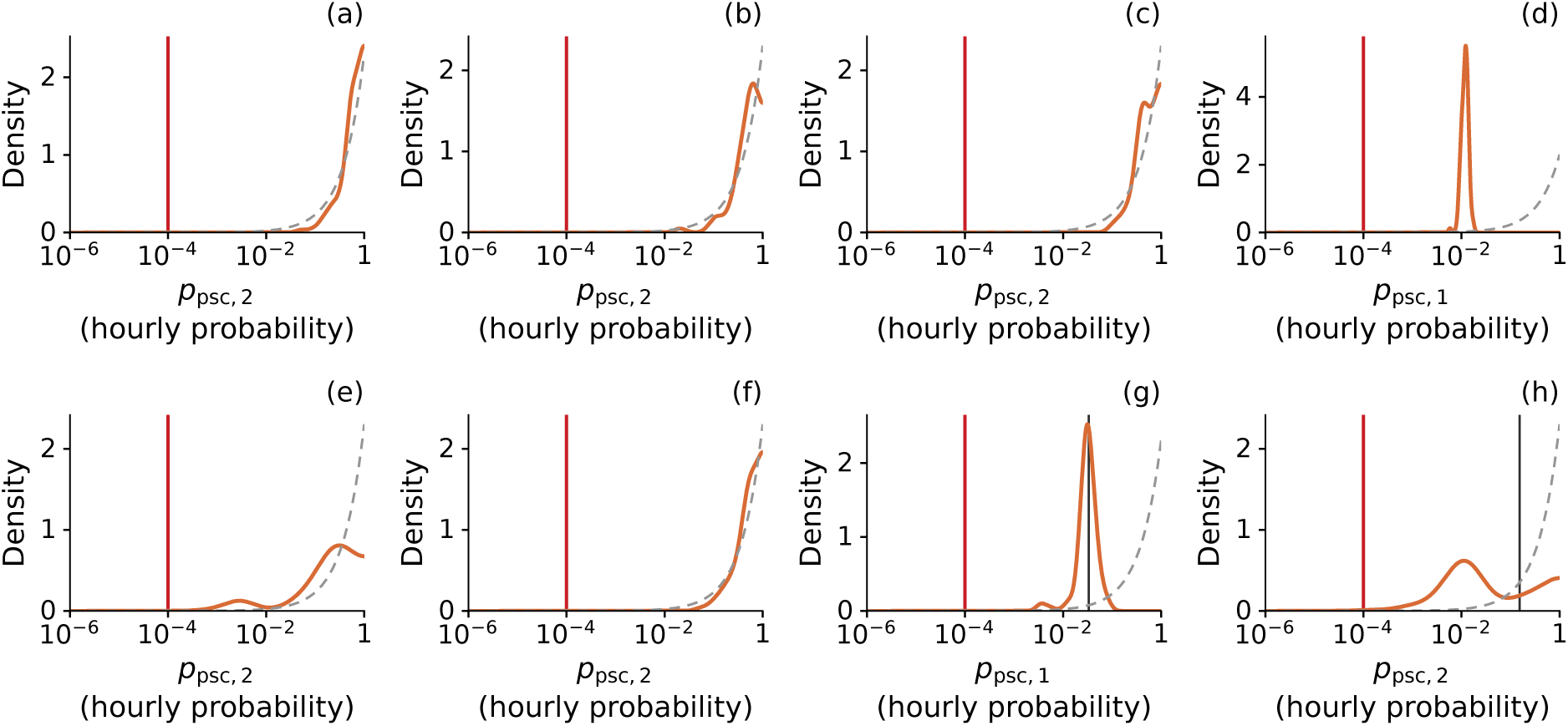
BVCBM marginal posteriors of the invasion probability on a log axis, data sets in the order of Fig. 8: after the switch, *p*_psc,2_, except for C_increase_slowing (d) and Tau_fast_slow (g), *p*_psc,1_. Red lines: 10^−4^ per hour, the value estimated for this probability in the pancreatic VCBM of Jenner et al. (2023). Dashed curves show the uniform prior on (0, 1); black lines mark generating values.

#### Each model fitted to its own data

We first examine if both models are able to reproduce themselves. For the six series generated by TVCM, the observations lie within the 95% prediction intervals of TVCM in almost all cases (see Figs 5a–d and 6a and b). The predictions of TVCM fall with the data for the two decreasing series, and the volume of C_decrease_slowing is followed down to almost zero. However, the prediction intervals of TVCM are generally wider than those of BVCBM. For the marginal posteriors, the generating value of κ lies in the high-density region of the posterior for all series generated by TVCM except C_increase_slowing (see Fig. 7a–f), and the two decreasing series have the largest killing rates. This suggests that the data are informative about κ. For C_increase_slowing, the posterior concentrates below the generating value. This is possibly because an accelerating trajectory contains little information about a weak killing rate. For most series, the posteriors of several other parameters of TVCM, such as the two cell cycle lengths and the oxygen parameters, remain close to the prior (Supplementary Section S6).

For the two series generated by BVCBM, almost all observations lie within the 95% prediction intervals of BVCBM (see Fig. 6g and h). For Tau_slow_fast, the predictions of BVCBM change to faster growth after the switch, although the median does not show the jump on day 13 itself. BVCBM recovers the switching day reasonably well (see Fig. 8g and h). The parameters after the switch are recovered less well. In particular, the posterior density of the depth is highest near zero for both series, although the generating depth of Tau_fast_slow is six model units, and the invasion probability after the switch in Tau_slow_fast is underestimated. Hence, both models are able to reproduce their own data, although the size data do not identify all of their parameters.

#### BVCBM fitted to data generated by TVCM

We next examine if each model can make a biologically meaningful interpretation of data from a different model. We start with BVCBM, which is misspecified for the six series generated by TVCM, since these data are generated by a model with cell loss. It is evident that BVCBM provides a good fit to the increasing and the stable series, as the observations lie within the 95% prediction intervals in almost all cases (see Figs 5e and f and 6e and f). This is perhaps surprising for the two stable series, C_stable and C_stable_slowing, whose growth stops or slows after about day 10, because BVCBM has no cell loss. BVCBM misses four observations of C_increase (see Fig. 6e). In contrast, BVCBM cannot follow the two decreasing series. Its predictions keep rising after the peak, since no event in BVCBM removes a cell, and the last observations of both series lie outside its 95% prediction interval (see Fig. 5g and h).

The marginal posteriors of BVCBM show how these fits are obtained (see Figs 8 and 9). For five of the six series generated by TVCM, the posterior of the switching day concentrates on days 2 to 5, and the depth after the switch is below one model unit for all posterior samples. As described in Section 2.1, ordinary division is not possible at such a depth, and after the switch these tumours can only grow by invasion. The invasion probability after the switch is very large (see Fig. 9), with interquartile ranges between 0.1 and 0.8 per hour. This is three to four orders of magnitude above the value of 10^−4^ per hour estimated by Jenner et al. (2023). In this way, BVCBM is able to fit the two stable series. The remaining series, C_increase_slowing, is fitted with a single phase, as the switch is placed on the last days of the series. Here the posterior implies a maturation age of 11 to 17 days, compared with a cell cycle of five to eight days in the generating TVCM.

It is evident from Figs 8 and 9 that the posteriors of BVCBM for the series generated by TVCM are substantially more concentrated than the prior. However, they concentrate on cellular dynamics that TVCM does not have, since no tumour agent in TVCM replaces a background site. Hence, BVCBM does not provide a biologically meaningful interpretation of these data, even for the series that it fits well.

#### TVCM fitted to data generated by BVCBM

In the opposite direction, TVCM is misspecified for the two series generated by BVCBM, since TVCM has no invasion and no prescribed switching time. These series contain no cell death. Almost all observations of both series lie within the 95% prediction intervals of TVCM (see Fig. 6c and d). For Tau_slow_fast, however, the median of TVCM rises steadily, without the change to faster growth after day 12, and ends well below the last observations. For both series, the posterior density of *κ* is highest at the lower end of the prior (see Fig. 7g and h), which is in agreement with the absence of cell death in these data. However, the posterior of Tau_slow_fast is much wider than that of Tau_fast_slow, with more than half of its mass above 0.02 per hour, and a strong killing rate cannot be excluded for this series.

Overall, both models are able to reproduce their own data. BVCBM also fits the increasing and the stable series generated by TVCM, so that the fit alone does not reveal that a mechanism is missing. This becomes visible only for the decreasing series. The marginal posteriors, however, differ clearly. TVCM recovers the killing rate for five of its six series, whereas for five of these series BVCBM stops ordinary division after a few days and relies on a very fast invasion.

### 3.3 Real data analysis

We now calibrate both models to the tumour volumes of the two mice and to the areas of the three organoids. For these data, the true mechanism is not known, and we compare the posteriors with the reference values of Section 3.1.

#### Mouse tumours

The posterior predictive distributions in Fig. 10 show that both models again provide a good fit to the data.

**Figure 10:**
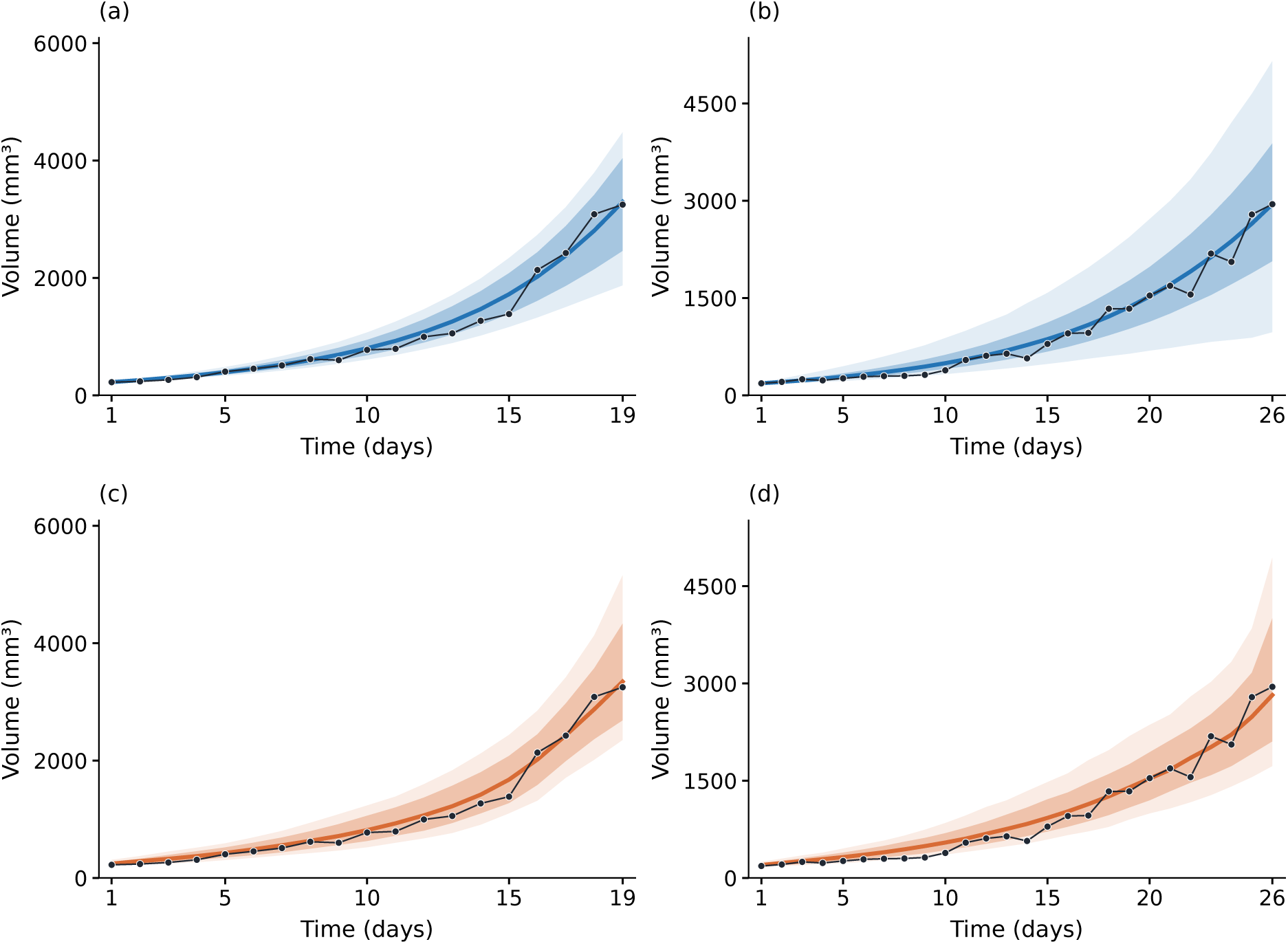
Posterior predictions for P01 (left) and P02 (right): TVCM (a, b) above BVCBM (c, d). Points show data and curves show medians. Dark and light shading show central 60% and 80% intervals in (a), and central 75% and 95% intervals in (b–d); Supplementary Fig. S4 shows the 75% and 95% intervals for every panel.

The marginal posteriors of the two models are shown in Fig. 11. Under TVCM, the reference cell cycle at small size is between 1 and 7 days, which is shorter than the doubling time of the cell number for most of the posterior samples, and the posterior of κ is concentrated at the lower end of the prior. This is in agreement with the classical observation that tumour cells divide faster than the tumour doubles (Steel 1967; Denekamp 1970).

**Figure 11:**
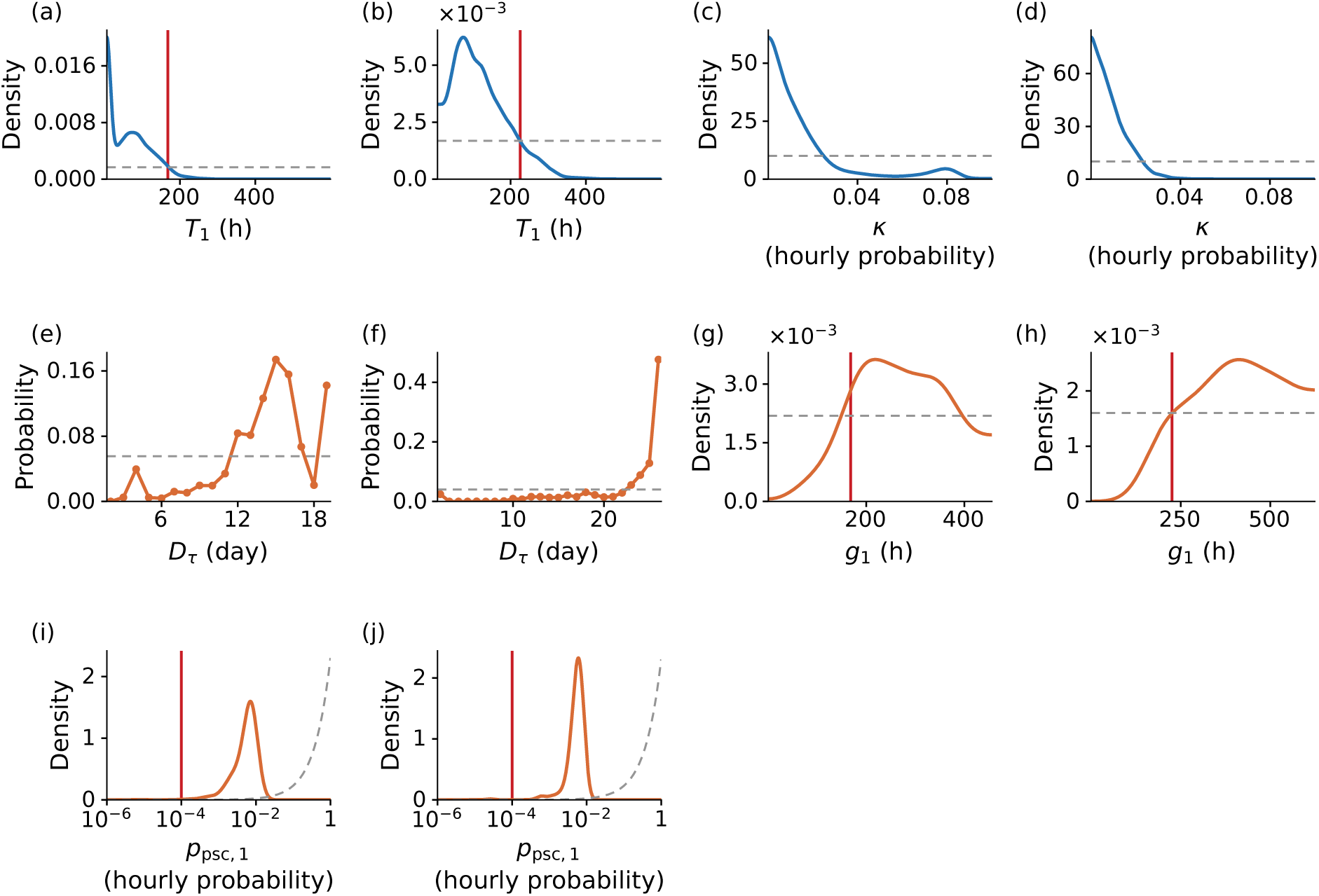
Marginal posteriors for P01 and P02, side by side: TVCM *T*_1_ (a, b) and *κ* (c, d); BVCBM D*_τ_* (e, f), *g*_1_ (g, h) and *p*_psc,1_ on a log axis (i, j). Red lines: the cell-number doubling time implied by the volumes, 168 hours for P01 and 226 hours for P02 (a, b, g, h), and the reference invasion probability of Fig. 9 (i, j). Dashed lines show priors.

Under BVCBM, the switch is placed late in the series, and the first phase describes most of the data. The maturation age in this phase is 8 to 15 days for P01 and 13 to 21 days for P02, which is longer than the doubling time of the cell number for most of the posterior samples and several times the *in vitro* doubling times of pancreatic cancer cell lines. The tumour can still grow with such a long maturation age, which is most likely due to the fact that some agents are already mature at the first observation and that invasion does not wait for maturation. The invasion probability has an interquartile range of 40 to 80 times the value of Jenner et al. (2023).

#### Organoids

TVCM fits all three organoids, with almost all observations within the 95% prediction intervals (see Fig. 12), although for 00976 its median stays stable while the last four observations fall. The marginal posteriors are shown in Fig. 13. For organoid 00426, the reference cell cycle concentrates at the shortest values of the prior, 7 to 11 hours, together with a killing rate of 0.02 to 0.04 per hour (see Fig. 13b and e). This suggests that the growth of this organoid and its later stable size result from fast proliferation that is balanced by surface killing. For organoid 00384, the posterior favours values of *T*_1_ below two days and weak to moderate killing. For organoid 00976, the posterior of *T*_1_ is wider, and weak killing is favoured.

**Figure 12:**
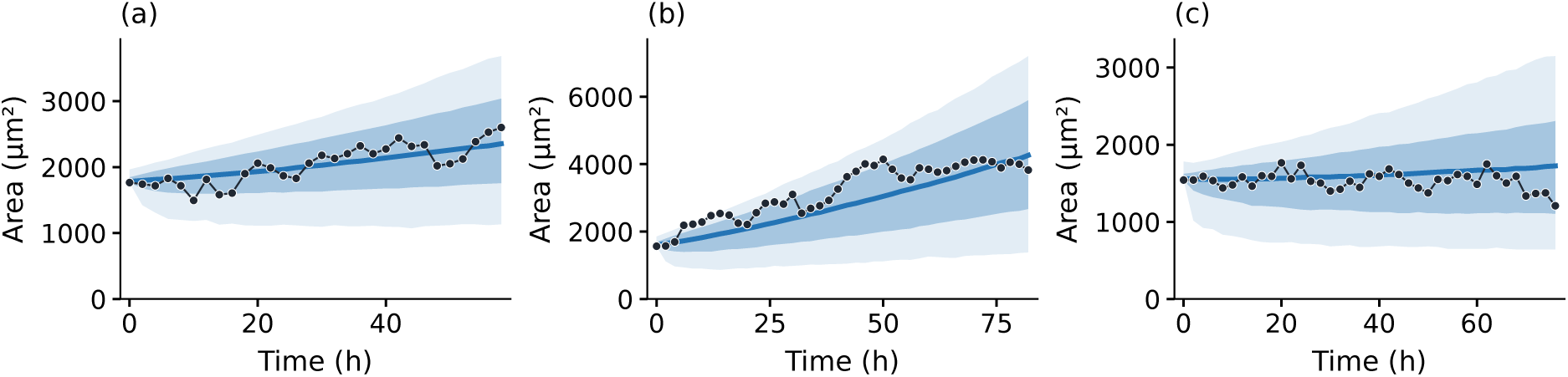
TVCM posterior predictions for organoids 00384 (a), 00426 (b) and 00976 (c). Points show data, curves show medians, and dark and light shading show central 75% and 95% intervals.

**Figure 13:**
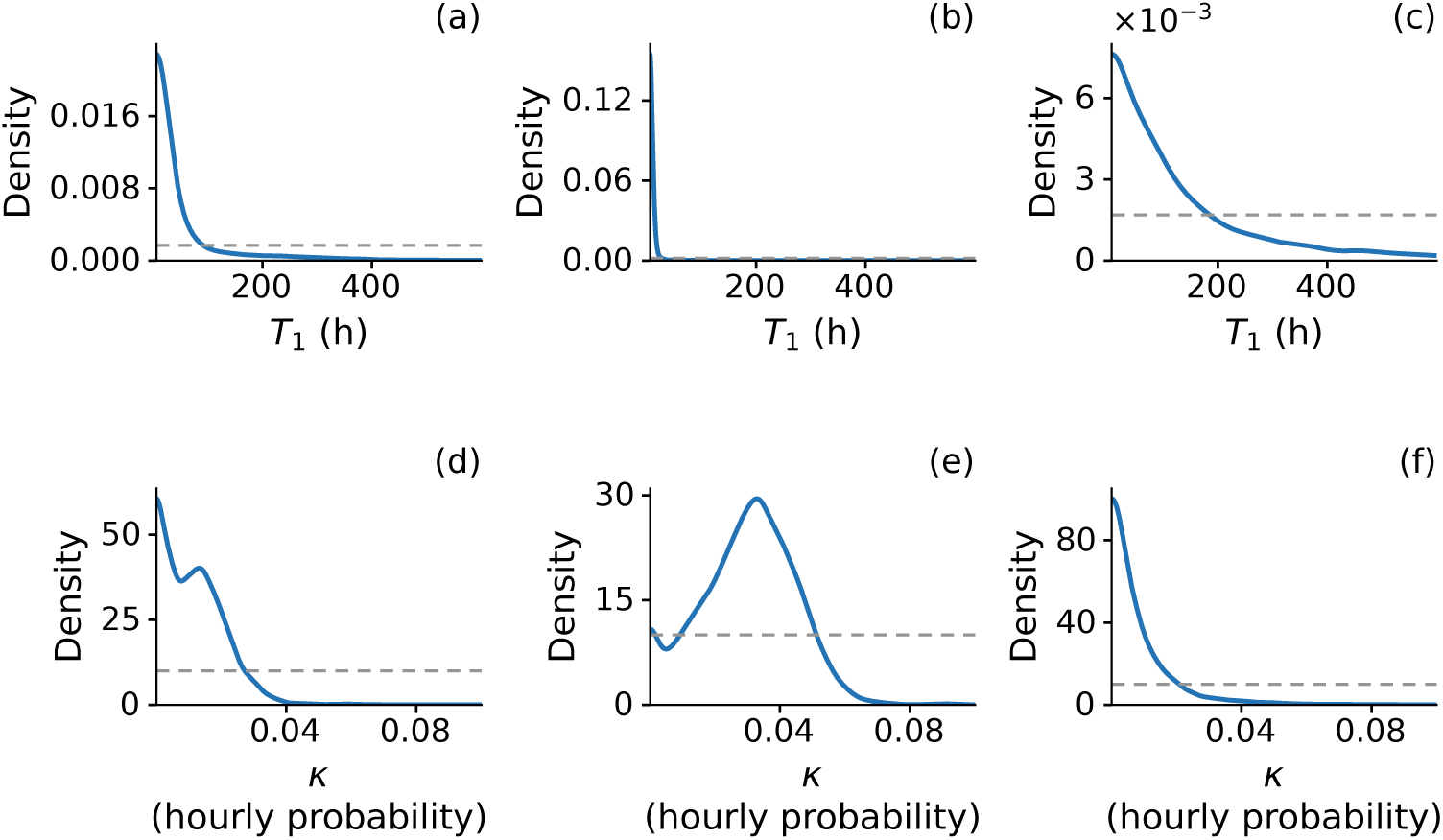
TVCM marginal posteriors for organoids 00384, 00426 and 00976 by column: *T*_1_ (a–c) and *κ* (d–f). Dashed lines show priors.

BVCBM provides a comparable fit only for organoid 00426 (see Supplementary Fig. S5). For 00384, which does not grow during the first 16 hours, the median of BVCBM rises from the start and lies above almost all observations, and for 00976 the last four observations fall below its 95% prediction interval. As for the synthetic data, there is little or no ordinary division before the switch under the posterior of BVCBM, since the depth before the switch is below one model unit for most of the posterior samples (Supplementary Section S6). For 00384, the growth then relies on a fast invasion, with an interquartile range of 0.4 to 0.9 per hour. For 00976, the invasion probability is small, 0.002 to 0.006 per hour, and for 00426 its posterior is as wide as its prior.

### 3.4 Computational cost

We also report the computational cost of the calibration, so that extensions to our models or inference methods may be considered. Each PNPE calibration of TVCM requires around 1 million simulations and takes 58 to 92 hours on 100 CPUs. For BVCBM, a full SMC-ABC run of thirty populations requires about 10^8^ simulations and approximately 53 days on 100 CPUs per data set(Supplementary Section S3.5).

## 4 Discussion

In this paper, we develop TVCM, an off-lattice ABM based on a Voronoi tessellation, which revises the cellular rules of BVCBM (Wang et al. 2024a). In TVCM, the length of the cell cycle is governed by the tumour size and the local oxygen level, and cells can be killed and cleared.

We calibrate TVCM with PNPE (Wang et al. 2024c) and BVCBM with SMC-ABC to synthetic data, to *in vivo* tumour volumes and to organoid areas. The outcome of our calibration shows that the two models can fit the same tumour growth data and still lead to very different conclusions about the cellular dynamics.

In classical tumour kinetics, it is recognised that a tumour can keep a stable size either because proliferation decreases or because proliferation is balanced by cell loss (Steel 1977). Both are possible in TVCM, and for organoid 00426 its posterior suggests that proliferation is balanced by cell loss. BVCBM has no cell loss, and for the stable series generated by TVCM its posterior stops ordinary division after a few days and relies on a very fast invasion instead. In this way, the parameters of BVCBM compensate for the missing cell loss, and they do not describe the cell cycle of the generating model. For the mouse tumours, the true mechanism is not known. However, the posterior of BVCBM places the maturation age well above the doubling time of pancreatic cancer cells *in vitro* and the invasion probability far above the value of Jenner et al. (2023), which may reflect a similar compensation.

The switching time of BVCBM needs to be treated with similar care. In Wang et al. (2024a), it was suggested that the switch found for some pancreatic tumours may relate to the expansion of the tumour in the subcutaneous tissue or to a mutation that affects the cell cycle. Our results suggest that a fitted switch can also have another origin. For the series generated by TVCM, the early switch only marks the point at which the posterior of BVCBM stops ordinary division, and it should not be taken as an early biological transition of the tumour. Moreover, when a change in growth is triggered by the tumour size, as in the simplified growth law of Section 2.2, the effective switching time in Eq. (2.4) depends on the initial size, and a switching time fitted to one tumour may then not transfer to a tumour that starts smaller or larger.

Our results also reveal an additional layer of model misspecification. Existing methods for model misspecification in SBI are mainly designed for the case where the model cannot reproduce the data (Schmitt et al. 2024; Ward et al. 2022; Kelly et al. 2024), and BVCBM with the decreasing series falls into this category. For the stable series, however, the prediction intervals of BVCBM contain the observations, and the fit alone gives no clear indication of a problem. The posterior is nevertheless concentrated on cellular dynamics that the generating model does not have, as expected of a pseudo-true parameter value (Frazier et al. 2020). This results in overconfident uncertainty quantification of these dynamics. A related issue is known as model discrepancy in the calibration of computer models (Kennedy and O’Hagan 2001; Brynjarsdóttir and O’Hagan 2014). Even though all models are wrong (Box 1976), the uncertainty quantification of their parameters requires correct interpretations. In our study, this problem became visible because we could calibrate each model to data generated by the other.

As in Wang et al. (2024a), we implemented both models in two dimensions, and at the mouse scale an agent represents a group of cells. The fitted cell cycle lengths and killing rates are therefore effective values at this scale, and this should be kept in mind when they are compared with *in vitro* values. Furthermore, tumour size data alone do not inform all parameters of TVCM. Our conclusions about cell loss are based on the killing rate κ of the surface agents, whereas the clearance time and the hypoxia threshold are fixed. The posteriors of several other parameters, such as the cell cycle at large size and the oxygen parameters, remain close to the prior (see Supplementary Section S6). This is also the case for the cell cycle at small size in the series generated by TVCM. In future work, we hope to calibrate TVCM to data that observe the cellular events more directly, such as proliferation and apoptosis markers or cell tracking in organoids, which should help to identify these parameters.

While SMC-ABC has been used successfully for BVCBM (Wang et al. 2024a), it is still computationally expensive, as a full run of thirty populations takes about 53 days per data set. Our BVCBM results are based on the latest saved population of each run, and the posteriors may still change in later populations (earlier populations are shown in Supplementary Section S7).

In conclusion, we have developed TVCM and calibrated it together with BVCBM to synthetic data, *in vivo* tumour volumes and organoid areas. It is evident that a good fit to tumour growth data is not sufficient to trust the inferred cellular dynamics. Since the mechanisms behind the synthetic data are known and the parameters of both models have a biological meaning, we feel that TVCM and BVCBM provide a useful test bed for SBI methods under model misspecification, which we did not apply here and intend to investigate in future work.

## Data and code availability

Organoid images and manual annotations are available through OrganoIDNetData (Kulkarni et al. 2024), doi:10.5281/zenodo.10643410, under CC BY 4.0. We added crops, outlines, scale bars and time labels. The mouse trajectories were previously analysed in Wang et al. (2024a). The TVCM implementation is publicly available at https://github.com/john-wang1015/TVCM. Simulation outputs, calibration scripts and the final reproducibility archive will be deposited with the submission.

## Supporting information

supplement results and notes

## Acknowledgements.

Computational resources for this work were provided by The University of Queensland Research Computing Centre through its Bunya supercomputer (The University of Queensland Research Computing Centre 2024).

