## supplement results and notes for "When calibration is not enough: revising the cellular rules of an agent-based model for tumour growth"


This supplement gives the cellular rules of the two models (Section S1), the mathematical results used in the main text (Section S2), the priors and calibration settings (Section S3) and the data (Section S4). Sections S5 and S6 show the posterior predictive distributions and the marginal posteriors of every parameter for every fit: TVCM and BVCBM fitted to the eight synthetic series, the two mouse tumours and the three organoids. Section S7 shows BVCBM posteriors from earlier SMC-ABC populations. Equation and figure numbers without the prefix S refer to the main text.

#### S1 Model rules and measured size

##### S1.1 Shared geometry and mechanics

Each agent has a centre $\mathbf{x}_i$ and occupies its Voronoi region; agents whose regions share an edge are neighbours in the dual Delaunay triangulation (Meineke et al. 2001; Schaller and Meyer-Hermann 2005; Jenner et al. 2020). Background sites represent healthy tissue in BVCBM and medium in TVCM, and further sites are added as the tumour expands. One model unit represents $u = 10/3\,\mu\mathrm{m}$ for organoid areas and $u = 172.8\,\mu\mathrm{m}$ for mouse volumes; at the latter scale an agent is a tissue unit containing many cells. The initial lattice has spacing $3u$ and the mature spring rest length is $s = 3.03$ model units, so neighbouring centres are about three model units apart.

Agents move under overdamped spring forces between neighbours (Wang et al. 2024a, Section 2.2.2). With $d_{ij} = \|\mathbf{x}_j - \mathbf{x}_i\|$, $\hat{\mathbf{e}}_{ij} = (\mathbf{x}_j - \mathbf{x}_i)/d_{ij}$ and rest length $s_{ij}$, the passive displacement over a step of $\Delta t$ hours is

$$\Delta \mathbf{x}_i^{\mathrm{pass}} = \mu \Delta t \sum_{j \in \mathcal{N}_i} (d_{ij} - s_{ij})\, \hat{\mathbf{e}}_{ij}\, \mathbf{1}\{d_{ij} - s_{ij} \le 0.05\}, \qquad \mu = 0.6\,\mathrm{h}^{-1}, \tag{S1.1}$$

so a compressed spring repels and attraction acts only within 0.05 model units beyond the rest length. A division places two daughters along a random axis at separation $s/2$. Their spring then lengthens to $s$, under the released BVCBM rule with growth parameter $t_{\mathrm{age}} = 2$ h (Wang et al. 2024a, Section 2.2.3), and linearly over 4 h in TVCM.

##### S1.2 BVCBM

BVCBM has two parameter vectors, $\theta_j = (p_{0,j}, p_{\mathrm{psc},j}, d_{\max,j}, g_j)$ for $j = 1, 2$, which apply before and after the switching time (Wang et al. 2024a, Section 2.2.6). We use the released implementation associated with Wang et al. (2024a), which advances in one-hour steps and updates the agents one after another in list order. Within an hour, each agent in turn copies its current state to its next state, attempts invasion if it is a boundary agent, that is, a tumour agent with at least one healthy neighbour, and then attempts ordinary division or moves.

In invasion, a boundary agent turns a randomly chosen healthy neighbour into a tumour agent with probability $p_{\mathrm{psc}}$, which Wang et al. (2024a) describe as the daughter of a cancer cell replacing a healthy cell. Invasion does not require the boundary agent to be mature. A neighbour that comes later in the list copies its own state afterwards in the same hour, which overwrites its conversion, so the update order affects how often an attempt persists. In ordinary division, a tumour agent divides with probability $p_0$ if its age is at least $g$, at most one neighbour lies within two model units, and the distance from its centre to the centre of the nearest boundary agent is less than $d_{\max}$; boundary agents have distance zero. An agent that does not divide moves under Eq. (S1.1), as do healthy agents. In this implementation the division probability does not decrease with depth, unlike the expression displayed by Wang et al. (2024a), and the depth and maturation age are truncated to integers, so a depth below one model unit stops ordinary division while invasion continues.

The second parameter set applies from $24(D_\tau - 1)$ hours after the first observation and acts on the configuration and ages reached in the first phase. BVCBM has no death event, so its number of tumour agents cannot decrease.

#### S1.3 TVCM

Living agents carry a state, proliferative or migratory, together with a maturity $\varphi_i$, an age and a division count. With the gate $q_i$ and cycle rule of Eqs (2.1) and (2.2), a living, nonsenescent agent updates its maturity as

$$\varphi_i(t + \Delta t) = \min\{2,\ \varphi_i(t) + \Delta t/g(q_i(t))\} \tag{S1.2}$$

and is mature when $\varphi_i \geq 1$. A mature agent divides in a step with probability $1 - (1 - p_i)^{\Delta t}$, where

$$p_i = \left[1 - e^{-1/\{fT(q_i)\}}\right] e^{-k_p P_i}, \qquad P_i = \sum_{j \in \mathcal{N}_i,\ j \text{ not medium}} \left(1 - \frac{d_{ij}}{0.95s}\right)_+, \tag{S1.3}$$

provided that at most one neighbour lies within two model units. Daughters start at zero maturity and inherit the state of the parent, and an agent stops dividing after 100 divisions. Over a step, a proliferative agent becomes migratory with probability $q_i(1 - e^{-\Delta t/\tau_{\mathrm{sw}}})$ and a migratory agent becomes proliferative with probability $(1 - q_i)(1 - e^{-\Delta t/\tau_{\mathrm{sw}}})$, with $\tau_{\mathrm{sw}} = 1$ h. These are the end-of-step transition probabilities of a two-state Markov chain with rates $q_i/\tau_{\mathrm{sw}}$ and $(1 - q_i)/\tau_{\mathrm{sw}}$ at a frozen gate (Norris 1997, Section 2.1). A migratory agent adds the active displacement

$$\Delta \mathbf{x}_i^{\mathrm{act}} = \frac{v}{u} \left[ \chi\, \hat{\mathbf{e}}_{b,i}\, \Delta t + (1 - \chi) \int_0^{\Delta t} \begin{pmatrix} \cos \vartheta_i(s) \\ \sin \vartheta_i(s) \end{pmatrix} \mathrm{d}s \right] \tag{S1.4}$$

to its passive displacement, where $\hat{\mathbf{e}}_{b,i}$ points to the nearest boundary agent, and is zero when agent $i$ is itself a boundary agent, and the heading $\vartheta_i$ is uniform on $[0, 2\pi)$ and renewed after exponential times with mean one hour of active motion (Othmer et al. 1988).

A living agent with a medium or dead neighbour belongs to the tumour surface and is killed with hourly probability $\kappa$, and an agent whose oxygen proxy falls below 0.05 dies from hypoxia before the killing update. Dead agents stop cycling and migrating but keep their passive mechanics until clearance, which occurs in a step with probability $1 - e^{-\Delta t/t_{\mathrm{clear}}}$, with $t_{\mathrm{clear}} = 12$ h.

TVCM advances in one-minute steps after a 0.5 h passive relaxation of the starting geometry. Each step evaluates the boundary, live area, depths, tumour surface and pressure from the configuration at its start. A first pass clears agents that were already dead, updates the oxygen proxy and gate of each living agent, applies hypoxic death, change of state and killing, and advances maturity. A second pass attempts division and applies movement. The new states are then committed, cleared agents are removed, daughters and new medium sites are added and the tessellation is rebuilt, so newborn agents and new surface agents enter the event updates on the next step. Table S1 compares the cellular rules of the two models.

#### S1.4 Measured size

For organoid areas, a pixel of side 2.82 $\mu$m belongs to the tumour when its nearest site is a living tumour agent within 3.03 model units; the largest eight-connected component is kept, its enclosed holes are

Table S1: Cellular rules of BVCBM and TVCM.

| Process | BVCBM | TVCM |
| --- | --- | --- |
| Change in growth rules | Two parameter sets separated by the switching time. | Fixed parameters; the gate changes with live size and the oxygen proxy. |
| Cell cycle | Phase-specific maturation age and division probability. | Accumulated maturity with gate-dependent maturation and waiting times. |
| Spatial regulation | Depth eligibility and crowding. | Pressure-dependent division probability, crowding and the oxygen proxy. |
| Surrounding tissue | Invasion: a boundary agent turns a healthy neighbour into a tumour agent. | No conversion of surrounding sites. |
| Active migration | None. | Gate-dependent migratory state with active motion; migratory agents can mature and divide. |
| Cell loss | None. | Killing at medium or dead interfaces and hypoxic death. |
| Dead tissue | None. | Passive mechanics until clearance. |
| Inferred parameters | Nine, including the switching day. | Eleven, with no switching time. |

filled and its pixel count is multiplied by $(2.82\,\mu\mathrm{m})^2$. For mouse volumes, $V = \mathcal{L}\mathcal{W}^2/2$ (Wang et al. 2024a, Eq. (1)), where $\mathcal{L}$ is the largest separation between boundary agents and $\mathcal{W}$ the perpendicular extent, in millimetres; in TVCM, retained dead agents contribute to the boundary. The factor $1/2$ is a caliper convention, not the exact ellipsoid coefficient $\pi/6$. For a compact tumour with self-similar shape, constant packing and negligible dead occupancy, both lengths scale with $\sqrt{n}$, where $n$ is the number of living agents, so area scales approximately as $n$ and volume as $n^{3/2}$. Shape, connectivity and dead tissue change this relation in the simulations.

### S2 Mathematical results

We give the results used in the main text, together with further results. Sections S2.1–S2.4 follow from the event rules of the agent-based model; Sections S2.5–S2.7 use auxiliary reductions that isolate one mechanism under stated assumptions and are not used as likelihoods for calibration.

#### S2.1 Hourly probabilities and hazards

For an eligible agent under fixed conditions, an hourly event probability $p$ corresponds to the constant hazard $\lambda = -\log(1-p)$ per hour, because the probability of no event within time $t$ is then $e^{-\lambda t}$ (Gillespie 1977, Section IIIB). The probability of an event in a step of $\Delta t$ hours is therefore

$$p_{\Delta t} = 1 - e^{-\lambda \Delta t} = 1 - (1-p)^{\Delta t}. \tag{S2.1}$$

For killing, the hazard is $\delta_\kappa = -\log(1-\kappa)$ per hour. In the cycle rule, $1 - e^{-1/\{fT(q)\}}$ is the hourly probability of an exponential waiting time with mean $fT(q)$, so at a frozen gate without spatial inhibition the reference generation time is $g(q) + W$, $W \sim \mathrm{Exp}\{1/[fT(q)]\}$, with mean $T(q)$ (Smith and Martin 1973).

#### S2.2 Stable age distribution for the TVCM start

The TVCM start assigns cycle states from the stable age distribution of a frozen, uncrowded reference cycle. For a starting colony of $N_0$ agents at boundary oxygen ($c = 1$), let $q_0 = \sigma[\log(a_0 N_0/A_*)/w_A]$, $T_0 = T_1 + (T_2 - T_1)q_0$, $g_0 = (1-f)T_0$ and $\lambda_0 = 1/(fT_0)$, so that a newborn divides after $D = g_0 + W$,

$W \sim \mathrm{Exp}(\lambda_0)$. Substituting births $B(t) \propto e^{r_0 t}$ into the renewal equation $B(t) = 2\int_0^\infty B(t-a)h(a)\,\mathrm{d}a$, where $h$ is the density of $D$, gives (Powell 1956)

$$2e^{-r_0 g_0} \frac{\lambda_0}{\lambda_0 + r_0} = 1. \tag{S2.2}$$

The left-hand side decreases strictly from 2 to 0 as $r_0$ increases from zero, so Eq. (S2.2) has exactly one positive root. The stable population age density is proportional to $e^{-r_0 a} \Pr(D > a)$ (Powell 1956). Integrating it shows that an agent is mature, $a \geq g_0$, with probability $r_0/\lambda_0$, and that the maturity $\varphi = a/g_0$ of an immature agent has density proportional to $e^{-r_0 g_0 \varphi}$ on $[0, 1)$. Mature agents start at maturity one, and the maturity of an immature agent is sampled by inversion,

$$\varphi = -\frac{\log\{1 - U(1 - e^{-r_0 g_0})\}}{r_0 g_0}, \qquad U \sim U(0, 1). \tag{S2.3}$$

The colony then grows under the full spatial rules until it reaches the first observation.

#### S2.3 Failed starts and predictive conditioning

Let $H$ be the event that a simulation reaches the first observation $y_0$ within its search horizon, $h_\theta = \Pr_\theta(H)$, and $Y = (W_1, \ldots, W_K)$ the sizes recorded after the first. A simulation that fails returns zeros, so by total probability (Kolmogorov 1956, Chapter I, Section 4)

$$\mathcal{L}_\theta(Y) = (1 - h_\theta)\,\delta_0 + h_\theta\, Q_\theta, \qquad p(y \mid \theta) = h_\theta\, p(y \mid \theta, H) \quad \text{for } y \in (0, \infty)^K, \tag{S2.4}$$

where $Q_\theta$ is the law of $Y$ given $H$. Calibration therefore uses the probability of reaching the starting size as well as the growth that follows. For the posterior predictions we remove draws that never reached $y_0$, which samples $\int h_\theta Q_\theta\, \Pi_y(\mathrm{d}\theta) / \int h_\theta\, \Pi_y(\mathrm{d}\theta)$ for the fitted parameter distribution $\Pi_y$; trajectories that reach zero later are kept. The marginal posteriors use every draw.

#### S2.4 Event balances and retained dead tissue

Let $\mathcal{F}_j$ contain the configuration before TVCM step $j$ of $\Delta$ hours and its history, $N_j$ count living tumour agents, including senescent agents, and $D_j$ count retained dead agents. Write $\pi_\Delta(p) = 1 - (1 - p)^\Delta$ and $\gamma = 1/t_{\text{clear}}$.

**Lemma S2.1** *Let $B_j, H_j, K_j, R_j$ count divisions, hypoxic deaths, killings and clearances in step $j$, and let $E_j$ count the living agents that, at the start of the step, have oxygen proxy at least 0.05 and a medium or dead neighbour. Then*

$$N_{j+1} - N_j = B_j - H_j - K_j, \qquad D_{j+1} - D_j = H_j + K_j - R_j, \tag{S2.5}$$

$$\mathbb{E}[K_j \mid \mathcal{F}_j] = \pi_\Delta(\kappa)\, E_j, \qquad \mathbb{E}[R_j \mid \mathcal{F}_j] = (1 - e^{-\gamma\Delta})\, D_j. \tag{S2.6}$$

*Proof.* A division adds one living agent, a death moves one agent from the living to the dead population, and a clearance removes an agent that was dead at the start of the step; summing these changes gives Eq. (S2.5). The tumour surface, oxygen and the dead population are read from the configuration at the start of the step, so $E_j$ and $D_j$ are known given $\mathcal{F}_j$. Each of the $E_j$ eligible agents is killed with probability $\pi_\Delta(\kappa)$ and each of the $D_j$ dead agents is cleared with probability $1 - e^{-\gamma\Delta}$, and linearity of conditional expectation gives Eq. (S2.6) without any independence assumption. ■

Taking expectations gives the exact recursion for retained dead tissue,

$$\mathbb{E}[D_{j+1}] = e^{-\gamma\Delta}\, \mathbb{E}[D_j] + \mathbb{E}[H_j] + \pi_\Delta(\kappa)\, \mathbb{E}[E_j], \tag{S2.7}$$

so newly dead agents remain for a time of order $t_{\text{clear}}$, and a fall in living abundance can precede the removal of tissue. The recursion is not closed in $(N_j, D_j)$: the expected births, hypoxic deaths and surface agents depend on maturity, compression, oxygen levels and surfaces, which configurations with equal counts need not share.

#### S2.5 Earlier division under a shorter reference-cycle history

**Proposition S2.2** *Consider two copies of a living agent before its first division, with equal initial maturity, waiting fraction $f$, pressure sensitivity $k_p$ and step length. Suppose neither dies, becomes senescent or pauses its cycle, and both experience the same pressures $P_j$ and the same indicators $a_j \in \{0, 1\}$ of whether the non-cycle division requirements hold. If their gate histories satisfy $T(q_j^{(1)}) \leq T(q_j^{(2)})$ at every step $j$, their first-division steps satisfy $\Pr(J_1 > j) \leq \Pr(J_2 > j)$ for every $j$.*

*Proof.* Before the first division, the maturity increment $\Delta/[(1 - f)T]$ decreases with $T$ and the cap at two preserves order, so by induction copy 1 has at least the maturity of copy 2 at every step. The hourly division probability $[1 - e^{-1/(fT)}]e^{-k_p P}$ also decreases with $T$, and $\pi_\Delta$ is increasing. Use the same uniform random variable for both copies at each step. If copy 1 has not divided when copy 2 divides, it is mature, meets the same requirements and has the larger division probability, so it divides too. Hence $J_1 \leq J_2$ under this coupling, which gives the stated ordering. ■

#### S2.6 Effective switching time of a size-triggered response

Consider the auxiliary scalar growth law $\dot{A} = G(A, q)$ with endpoint fields $F_1(A) = G(A, 0)$ and $F_2(A) = G(A, 1)$. On an interval $I = [A_0, A_1]$, assume that $G$ is continuous, Lipschitz in $A$ and in $q$, with constant $K_q$ in $q$, and satisfies $0 < m \leq G \leq M$.

**Proposition S2.3** *Let $A_0 < A_c < A_1$. The hard size gate $q = \mathbf{1}\{A > A_c\}$ and a hard switch in time at*

$$\tau_* = \int_{A_0}^{A_c} \frac{\mathrm{d}a}{F_1(a)} \tag{S2.8}$$

*give the same trajectory from $A_0$; for $F_1(A) = r_1 A$, $\tau_* = r_1^{-1} \log(A_c/A_0)$. For the soft gate $q_w(A) = \sigma[\log(A/A_c)/w]$, the solutions $A_w$ and $A_h$ with the soft and the hard gate satisfy, on any time interval on which both remain in $I$,*

$$\sup_t |A_w(t) - A_h(t)| \leq \frac{2MK_qA_1 \log 2}{m^2}\, w. \tag{S2.9}$$

*Proof.* Before crossing $A_c$, the hard-gated solution follows $F_1$, and separation of variables gives the crossing time (S2.8); afterwards both systems follow $F_2$ from the common crossing state, and uniqueness on each phase gives the same trajectory. For the soft gate, take size as the independent variable. The times to reach $a \in I$ are $H_w(a) = \int_{A_0}^{a} \mathrm{d}s/G(s, q_w(s))$ and $H_h(a) = \int_{A_0}^{a} \mathrm{d}s/G(s, \mathbf{1}\{s > A_c\})$. The bounds on $G$ and the Lipschitz condition give

$$|H_w(a) - H_h(a)| \leq \frac{K_q}{m^2} \int_{A_0}^{A_1} |q_w(s) - \mathbf{1}\{s > A_c\}|\, \mathrm{d}s \leq \frac{2K_qA_1 w \log 2}{m^2},$$

using $s = A_c e^x$, $\mathrm{d}s \leq A_1\, \mathrm{d}x$ and $\int_{\mathbb{R}} |\sigma(x/w) - \mathbf{1}\{x > 0\}|\, \mathrm{d}x = 2w \log 2$. Both time maps increase with slope at least $1/M$, so their inverses, which are the trajectories, differ by at most $M$ times this bound. ■

A larger starting size below a fixed threshold reaches it sooner, so the effective switching time of a size-triggered response changes with the starting size, whereas a prescribed switching time does not. At frozen oxygen $c$, TVCM’s gate has this form with $A = A_{\text{live}}$, $w = w_A$ and $A_c = A_* \exp[-w_A(1 - c)/w_c]$.

#### S2.7 Surface loss and proliferation feedback

To isolate one feedback, consider a deterministic approximation $n(t) > 0$ to the mean number of living agents in a compact, roughly circular two-dimensional tumour with constant packing, negligible dead occupancy and hypoxic loss, and no internal surfaces. The number of surface agents then scales with the perimeter, $b\sqrt{n}$ for a geometric constant $b > 0$. Approximating the birth flux by $r(n)n$ and using the killing hazard $\delta_\kappa$ gives

$$\dot{n} = F(n) = r(n)\,n - b\delta_\kappa\sqrt{n}. \tag{S2.10}$$

**Proposition S2.4** *Let $b\delta_\kappa > 0$ and let $n_* > 0$ satisfy $F(n_*) = 0$. With the elasticity $\mathcal{E}(n) = -nr'(n)/r(n)$, the equilibrium is locally asymptotically stable if $\mathcal{E}(n_*) > 1/2$ and unstable if $\mathcal{E}(n_*) < 1/2$.*

*Proof.* At equilibrium $b\delta_\kappa/\sqrt{n_*} = r(n_*)$, so $F'(n_*) = n_*r'(n_*) + r(n_*)/2 = r(n_*)\{1/2 - \mathcal{E}(n_*)\}$, whose sign gives the result. ■

**Corollary S2.5** *If $r(n) = r_0 > 0$, the only positive equilibrium, $n_c = (b\delta_\kappa/r_0)^2$, is unstable: solutions starting below it decline to extinction and solutions starting above it grow.*

*Proof.* With $u = \sqrt{n}$, $\dot{u} = (r_0u - b\delta_\kappa)/2$, so $u(t) = b\delta_\kappa/r_0 + \{u(0) - b\delta_\kappa/r_0\}e^{r_0t/2}$. ■

Loss therefore makes a net decline possible, whereas a stable positive size requires proliferation to slow sufficiently strongly as the tumour grows. Writing $F(n) = \sqrt{n}\{S(n) - b\delta_\kappa\}$ with $S(n) = r(n)\sqrt{n}$ and $S'(n) = r(n)\{1/2 - \mathcal{E}(n)\}/\sqrt{n}$, a stable equilibrium is a point at which $S$ crosses the killing level $b\delta_\kappa$ while decreasing. For TVCM with representative oxygen $c_0$ and a quasi-steady cycle distribution without pressure, the renewal equation (S2.2) gives $r(n) = \omega(f)/T(q(n))$, where $\omega(f)$ solves $2e^{-(1-f)\omega} = 1 + f\omega$ and $q(n) = \sigma\{(1 - c_0)/w_c + \log(a_0n/A_*)/w_A\}$. Since $nq'(n) = q(1 - q)/w_A$,

$$\mathcal{E}(n) = \frac{(T_2 - T_1)\,q(n)\{1 - q(n)\}}{w_A\,T(q(n))}, \tag{S2.11}$$

which is negative when the cycle accelerates ($T_2 < T_1$). Its largest value over $q$ is $(\sqrt{T_2} - \sqrt{T_1})/\{w_A(\sqrt{T_1} + \sqrt{T_2})\}$, so a stable balance in this reduction requires $T_2 > T_1$ and $w_A < 2(\sqrt{T_2} - \sqrt{T_1})/(\sqrt{T_2} + \sqrt{T_1})$, together with a killing level reached by $S$ on a decreasing branch. The agent-based model can also reach a stable size through changes in pressure, oxygen, internal surfaces and cycle composition, so this condition describes the reduction, not every stable size in the simulations.

### S3 Priors, calibration and numerical settings

#### S3.1 Priors

Table S2 gives the independent uniform priors of the eleven TVCM parameters. The two cycle endpoints have no ordering constraint, and the prior for $\kappa$ excludes zero. For each BVCBM phase, $p_0, p_{\mathrm{psc}} \sim U(0, 1)$ as in Wang et al. (2024a), $d_{\max} \sim U(0, 50)$ model units and $g \sim U(0, 24D_{\max})$ hours, where $D_{\max}$ is the number of observation days: 20 for the synthetic series, 19 for P01 and 26 for P02. The switching day $D_\tau$ is uniform on $\{2, \ldots, D_{\max}\}$. For the organoids, BVCBM's priors are the same except that $g \sim U(0, t_K + 24)$ hours, where $t_K$ is the time of the last observation, and $D_\tau$ is uniform on $\{2, \ldots, \lfloor t_K/24 \rfloor + 1\}$, that is, on $\{2, 3\}$ for 00384 and on $\{2, 3, 4\}$ for 00426 and 00976. For neural estimation, each TVCM parameter is mapped to $z_j = \log\{u_j/(1 - u_j)\}$ with $u_j = (\theta_j - a_j)/(b_j - a_j)$ on its prior interval $[a_j, b_j]$, under which the prior is $\prod_j \sigma(z_j)\{1 - \sigma(z_j)\}$.

#### S3.2 SMC-ABC

We use SMC-ABC to calibrate BVCBM and as the first component of PNPE. Algorithm S1 gives the sampler as it is implemented in the `pyABC` package, version 0.13.0 (Klinger et al. 2018), which we run with $N = 1000$ particles. This sampler weights the perturbed particles by importance sampling (Toni

Table S2: Independent uniform priors for TVCM. Spatial bounds use $\zeta = 1$ for the organoid areas and $\zeta = 51.84$, the ratio of the two model units, for the volumes.

| Parameter | Meaning | Support |
| --- | --- | --- |
| $T_1, T_2$ | Reference cycle at gate values 0 and 1 (h) | $[6, 600]$ each |
| $k_p$ | Contact-inhibition coefficient | $[0.01, 10]$ |
| $\kappa$ | Killing probability per surface agent per hour | $[10^{-4}, 0.1]$ |
| $A_*$ | Live-area scale of the gate ($\mu\mathrm{m}^2$) | $[10^2\zeta^2, 10^6\zeta^2]$ |
| $w_A$ | Log-area width of the gate | $[0.05, 5]$ |
| $L$ | Penetration length of the oxygen proxy ($\mu\mathrm{m}$) | $[10\zeta, 10^3\zeta]$ |
| $w_c$ | Oxygen width of the gate | $[0.05, 1]$ |
| $f$ | Fraction of the reference cycle spent waiting | $[0.05, 0.95]$ |
| $v$ | Velocity scale of active migration ($\mu\mathrm{m}\ \mathrm{h}^{-1}$) | $[0.1\zeta, 30\zeta]$ |
| $\chi$ | Boundary-directed fraction of active motion | $[0, 1]$ |

et al. 2009), whereas the replenishment algorithm of Drovandi and Pettitt (2011), which was used in Wang et al. (2024a), moves the particles with an MCMC kernel. The discrepancy $\rho$ is given in Eq. (2.5) of the main text. It is infinite when a simulated size after the first one is zero, and a simulation with an infinite discrepancy is never accepted. Each continuous parameter is rescaled to the unit interval, $u_j = (\theta_j - a_j)/(b_j - a_j)$ for its prior interval $[a_j, b_j]$, and the sampler works on this scale.

The first tolerance $\epsilon_1$ is the median discrepancy of $N$ simulations from the prior. For TVCM, more than half of these discrepancies are infinite, so that $\epsilon_1 = \infty$ and the first population consists of prior draws with a finite discrepancy. Each later tolerance is the weighted median of the discrepancies of the previous population. The perturbation kernel $K_t(\cdot \mid \theta^*)$ is a multivariate Gaussian distribution with mean $\theta^*$ and covariance $h_t^2 \Sigma_{t-1}$, where $\Sigma_{t-1}$ is the weighted covariance of the previous population and

$$h_t = \left[ \frac{4}{n_{\mathrm{eff}}(d+2)} \right]^{1/(d+4)}, \qquad n_{\mathrm{eff}} = \left[ \sum_{i=1}^{N} \left( w_i^{t-1} \right)^2 \right]^{-1}, \tag{S3.1}$$

is Silverman's factor for $d$ continuous parameters. The switching day of BVCBM is an integer and is perturbed separately. A day is drawn from the weighted particles of the previous population, independently of $\theta^*$. It is kept with probability 0.7 and otherwise replaced by one of the other days of its prior range, all with the same probability. For BVCBM, the density $q_t$ in step 14 of Algorithm S1 is therefore the product of the densities of these two perturbations.

For BVCBM, we scheduled $T = 30$ populations, and each run continues the database of an earlier run of ten populations for the same data set. A simulation that exceeds one hour stops the run instead of being replaced, so no parameter vector is discarded because of its run time. Table S3 lists the latest saved population of each fit. Its weighted particles give the marginal posteriors, and 1000 parameter vectors resampled with these weights and simulated with new seeds give the posterior predictions.

#### S3.3 PNPE

We calibrate TVCM on every data set with PNPE (Wang et al. 2024b), which is summarised in Algorithm 1 of the main text. Its first component is Algorithm S1 with $T = 10$ populations, and the other two components are described here. Both density estimators work with the transformed parameters $z$ of Section S3.1, for which the prior density is $p(z) = \prod_j \sigma(z_j)\{1 - \sigma(z_j)\}$.

**Unconditional density estimator.** The weighted samples of the last SMC-ABC population are transformed to $z$. The unconditional density estimator $q_\psi$ is a neural spline flow (Durkan et al. 2019), which we implement with the `nflows` package (Durkan et al. 2020) and train on an A100 GPU as in Algorithm S2. The training loss is the negative weighted log-likelihood of Eq. (2.7) of the main text, divided

**Algorithm S1 SMC-ABC as implemented in `pyABC` (Klinger et al. 2018)**

**Input:** The observed data $y$, the stochastic model $p(x \mid \theta)$, the prior distribution $p(\theta)$, the discrepancy $\rho(\cdot, \cdot)$, the number of particles $N$ and the number of populations $T$

**Output:** Weighted samples $\{\theta_i^T, w_i^T\}_{i=1}^N$ from the approximate posterior distribution with tolerance $\epsilon_T$

- Draw $\theta_i \sim p(\theta)$ and $x_i \sim p(x \mid \theta_i)$ for $i = 1, \ldots, N$, and set $\epsilon_1$ to the median of $\{\rho(x_i, y)\}_{i=1}^N$
- **for** $i = 1, \ldots, N$ **do**
  - **repeat** $\theta \sim p(\theta)$, $x \sim p(x \mid \theta)$ **until** $\rho(x, y) \leq \epsilon_1$ and $\rho(x, y) < \infty$
  - $\theta_i^1 \leftarrow \theta, \quad \rho_i^1 \leftarrow \rho(x, y), \quad w_i^1 \leftarrow 1/N$
- **end for**
- **for** $t = 2, \ldots, T$ **do**
  - Set $\epsilon_t$ to the weighted median of $\{\rho_i^{t-1}\}_{i=1}^N$ with weights $\{w_i^{t-1}\}_{i=1}^N$
  - Fit the perturbation kernel $K_t$ to $\{\theta_i^{t-1}, w_i^{t-1}\}_{i=1}^N$
  - **for** $i = 1, \ldots, N$ **do**
    - **repeat**
      - **repeat** draw $\theta^*$ from $\{\theta_j^{t-1}\}_{j=1}^N$ with probabilities $\{w_j^{t-1}\}_{j=1}^N$ and $\theta \sim K_t(\cdot \mid \theta^*)$ **until** $p(\theta) > 0$
      - $x \sim p(x \mid \theta)$
    - **until** $\rho(x, y) \leq \epsilon_t$ and $\rho(x, y) < \infty$
    - $\theta_i^t \leftarrow \theta, \quad \rho_i^t \leftarrow \rho(x, y), \quad w_i^t \leftarrow p(\theta)/q_t(\theta)$ with $q_t(\theta) = \sum_{j=1}^N w_j^{t-1} K_t(\theta \mid \theta_j^{t-1})$
  - **end for**
  - Normalise the weights $\{w_i^t\}_{i=1}^N$ to sum to one
- **end for**

by the sum of the weights. The flow has three spline transforms with two hidden layers of 64 units and eight bins. We use the Adam optimiser with learning rate $\eta = 10^{-3}$ and gradient clipping at five, hold out 10% of the particles for validation, and train for at most $E = 5000$ epochs with a patience of $P = 200$ epochs. Samples from the trained estimator are the proposal $\tilde{p}_1$ of the first round of SNPE-C.

**Algorithm S2 Training of the unconditional density estimator**

**Input:** The weighted samples $\{z_i, w_i\}_{i=1}^N$ of the last SMC-ABC population, the neural spline flow $q_\psi$, the learning rate $\eta$, the maximum number of epochs $E$ and the patience $P$

**Output:** The trained estimator $q_{\widehat{\psi}}$, which is the proposal distribution $\tilde{p}_1$

- Compute the weighted mean $\mu$ and standard deviation $s$ of $\{z_i, w_i\}_{i=1}^N$ and set $\tilde{z}_i \leftarrow (z_i - \mu)/s$
- Split $\{1, \ldots, N\}$ at random into a training set $I_{\text{tr}}$ and a validation set $I_{\text{val}}$
- $\ell^* \leftarrow \infty$
- **for** $e = 1, \ldots, E$ **do**
  - $\ell_{\text{tr}}(\psi) \leftarrow -\sum_{i \in I_{\text{tr}}} w_i \log q_\psi(\tilde{z}_i) \big/ \sum_{i \in I_{\text{tr}}} w_i$
  - Update $\psi$ with one Adam step of learning rate $\eta$ on $\ell_{\text{tr}}(\psi)$
  - Compute $\ell_{\text{val}}(\psi)$ in the same way on $I_{\text{val}}$
  - **if** $\ell_{\text{val}}(\psi) < \ell^*$ **then** $\ell^* \leftarrow \ell_{\text{val}}(\psi), \quad \widehat{\psi} \leftarrow \psi, \quad e^* \leftarrow e$
  - **else if** $e - e^* \geq P$ **then** stop
- **end for**
- To sample from $\tilde{p}_1$, draw $\tilde{z} \sim q_{\widehat{\psi}}$ and return $z = \mu + s\tilde{z}$

**SNPE-C.** We run SNPE-C (Greenberg et al. 2019) with the `sbi` package, version 0.27.0 (Tejero-Cantero et al. 2020), and PyTorch 2.14.0. The conditional density estimator $q_\phi(z \mid s(x))$ is the neural spline flow of `sbi`, and the features $s(x)$ are given in Eq. (2.8) of the main text. Algorithm S3 gives the procedure. Since the parameter values of every round, including the first, are drawn from a proposal and not from the prior, the loss of Eq. (2.9) is used from the first round on. The set $\Theta_b$ in this loss contains $n_a = 10$ parameter values, namely $z_b$ and nine others drawn from the same batch. In each of the $R = 3$ rounds, we simulate $M = 10{,}000$ new trajectories and continue to train the estimator of the previous round on all pairs simulated so far, including the trajectories of zeros. Training uses batches of 256 pairs and holds out 10% of the pairs for validation. After the last round, we draw 10,000 samples from $q_\phi(z \mid s(y))$, transform them back to $\theta$ and simulate one posterior prediction from each with a new seed.

**Algorithm S3 SNPE-C (Greenberg et al. 2019), as implemented in `sbi`**

**Input:** The observed data $y$, the stochastic model $p(x \mid z)$, the prior distribution $p(z)$, the first proposal distribution $\tilde{p}_1(z)$, the features $s(\cdot)$, the number of rounds $R$, the number of simulations per round $M$ and the number of atoms $n_a$

**Output:** Samples from the approximate posterior distribution $q_\phi(z \mid s(y))$

$\mathcal{D} \leftarrow \varnothing$<br>
**for** $r = 1, \ldots, R$ **do**<br>
  **for** $m = 1, \ldots, M$ **do**<br>
    $z_m \sim \tilde{p}_r(z), \quad x_m \sim p(x \mid z_m)$<br>
  **end for**<br>
  $\mathcal{D} \leftarrow \mathcal{D} \cup \{(z_m, s(x_m))\}_{m=1}^{M}$, and split $\mathcal{D}$ into a training part and a validation part<br>
  **repeat**<br>
    **for** each batch $\mathcal{B}$ of the training part **do**<br>
      For each $(z_b, x_b) \in \mathcal{B}$, form $\Theta_b$ from $z_b$ and $n_a - 1$ other parameter values of $\mathcal{B}$<br>
      Update $\phi$ with one Adam step on the loss of Eq. (2.9) of the main text over $\mathcal{B}$<br>
    **end for**<br>
    Compute the same loss on the validation part<br>
  **until** the validation loss has not improved for 50 epochs, or 500 epochs are reached<br>
  $\tilde{p}_{r+1}(z) \leftarrow q_\phi(z \mid s(y))$<br>
**end for**<br>
Draw samples from $q_\phi(z \mid s(y))$

#### S3.4 Numerical implementation

Both models run from the C++ implementations in the Python package `tvcm` 0.1.0. BVCBM is a separate compiled copy of the released 2024 code, at commit `a51c0fe7144120dee0ce788f47cb595506a9d653`, driven hour by hour with reproducible seeds. TVCM starts from a relaxed hexagonal colony below the first observed size, about a hundred agents for the volume series and seven for the organoid areas, and is checked hourly for up to 1200 hours; BVCBM starts from one tumour agent with its first-phase parameters and is checked daily for up to 200 days. A TVCM simulation is limited to 300 seconds and 500,000 sites; a call over either limit is discarded and both its parameter vector and its seed are redrawn from the current proposal, in calibration and in prediction. The completed simulations are thereby selected by their run time, which SNPE-C does not correct for. Extinction and failure to reach the first observation are valid outputs. All computations ran on a high-performance computing cluster. The SMC-ABC and SNPE-C parts of each calibration used 100 CPUs, and the unconditional density estimator was trained on an A100 GPU.

#### S3.5 Posterior predictions and computational cost

Table S3 gives the numbers of predictive trajectories shown in Section S5, after removing those that never reached the first observation (Section S2.3). The thirteen TVCM calibrations used about $1.2 \times 10^5$ to $9.6 \times 10^5$ simulator calls each, including the ABC stage, retries and timeouts but not the predictive runs, and took about 5 to 42 hours on 100 CPUs, with a median of about 16 hours, or roughly 500 to 4,200 CPU-hours. The BVCBM SMC-ABC runs of the organoids reached populations 19, 16 and 27 after about 8, 6 and 5 million simulations. A full thirty-population BVCBM SMC-ABC calibration needs about $10^8$ simulations and 53 days on 100 CPUs per data set; the populations analysed here are intermediate stages of that schedule.

Table S3: Latest saved BVCBM SMC-ABC population used for each fit, numbers of posterior predictive trajectories shown in Figs S1–S5, and TVCM simulator calls during calibration.

| | BVCBM | Predictive trajectories | | TVCM |
|---|---|---|---|---|
| Data set | population | TVCM | BVCBM | simulator calls |
| C_increase | 21 | 9,998 | 1,000 | 151,631 |
| C_stable | 22 | 9,997 | 1,000 | 180,465 |
| C_decrease | 22 | 9,978 | 1,000 | 128,945 |
| C_increase_slowing | 21 | 9,996 | 1,000 | 233,835 |
| C_stable_slowing | 22 | 9,998 | 1,000 | 221,469 |
| C_decrease_slowing | 25 | 9,970 | 1,000 | 167,949 |
| Tau_fast_slow | 16 | 9,998 | 1,000 | 191,000 |
| Tau_slow_fast | 20 | 8,477 | 999 | 293,009 |
| P01 | 17 | 8,908 | 1,000 | 119,802 |
| P02 | 16 | 9,917 | 1,000 | 168,565 |
| Organoid 00384 | 19 | 9,026 | 1,000 | 964,553 |
| Organoid 00426 | 16 | 9,895 | 1,000 | 285,205 |
| Organoid 00976 | 27 | 6,406 | 873 | 750,579 |

Table S4: Generating parameters of the TVCM series with $T_2 < T_1$, rounded to three significant figures.

| Parameter | C_increase | C_stable | C_decrease |
|---|---|---|---|
| $T_1$ (h) | 306 | 281 | 343 |
| $T_2$ (h) | 190 | 174 | 11.3 |
| $k_p$ | 0.0827 | 7.65 | 6.79 |
| $\kappa$ | 0.00716 | 0.00340 | 0.00816 |
| $A_*$ ($mm^2$) | 2,040 | 1,730 | 2,500 |
| $w_A$ | 4.39 | 1.68 | 3.68 |
| $L$ (mm) | 38.2 | 50.2 | 43.9 |
| $w_c$ | 0.148 | 0.314 | 0.0679 |
| $f$ | 0.431 | 0.424 | 0.436 |
| $\upsilon$ ($\mu m\ h^{-1}$) | 774 | 950 | 1,370 |
| $\chi$ | 0.201 | 0.0694 | 0.420 |

### S4 Data

#### S4.1 Synthetic series

Each synthetic series is one saved simulation, twenty daily volumes without added measurement noise. Tables S4–S6 give the generating parameters. The six TVCM series were selected from saved candidate simulations by their volume pattern and the ordering of $T_1$ and $T_2$, without simulating the chosen parameter vectors again. They start from 121 tumour agents, about 92 $mm^3$, and record from the first hourly check at which the volume exceeds a nominal 200 $mm^3$, keeping any overshoot. The two BVCBM series start from one tumour agent with the same nominal threshold, checked daily. Calibration instead grows each tumour to the recorded first value (Section S3.4), so the generating and fitting starts differ slightly.

#### S4.2 Mouse tumours

P01 and P02 are the first 19 and 26 daily caliper volumes of two MIA PaCa-2 pancreatic tumours grown in mice (Wade et al. 2020), previously analysed by Wang et al. (2024a). Time is counted from the first retained measurement, and the volumes are neither smoothed nor interpolated.

Table S5: Generating parameters of the TVCM series with $T_2 > T_1$, rounded to three significant figures.

| Parameter | C_increase_slowing | C_stable_slowing | C_decrease_slowing |
|---|---:|---:|---:|
| $T_1$ (h) | 127 | 96.4 | 141 |
| $T_2$ (h) | 183 | 590 | 420 |
| $k_p$ | 6.73 | 0.226 | 0.0467 |
| $\kappa$ | 0.00321 | 0.00536 | 0.00974 |
| $A_*$ ($\mathrm{mm}^2$) | 1,040 | 1,320 | 2,300 |
| $w_A$ | 0.891 | 2.59 | 3.55 |
| $L$ (mm) | 24.1 | 50.8 | 33.5 |
| $w_c$ | 0.190 | 0.801 | 0.830 |
| $f$ | 0.811 | 0.207 | 0.451 |
| $v$ ($\mu\mathrm{m\,h}^{-1}$) | 1,500 | 1,200 | 1,260 |
| $\chi$ | 0.404 | 0.587 | 0.469 |

Table S6: Generating parameters of the two BVCBM series, rounded to three significant figures.

| Parameter | Tau_fast_slow | Tau_slow_fast |
|---|---:|---:|
| $p_{0,1}$ | 0.890 | 0.187 |
| $p_{\mathrm{psc},1}$ | 0.0333 | 0.000670 |
| $d_{\mathrm{max},1}$ (model units) | 25.7 | 2.76 |
| $g_1$ (h) | 456 | 313 |
| $p_{0,2}$ | 0.999 | 0.952 |
| $p_{\mathrm{psc},2}$ | 0.00218 | 0.154 |
| $d_{\mathrm{max},2}$ (model units) | 6.39 | 0.182 |
| $g_2$ (h) | 262 | 22.2 |
| $D_\tau$ (day) | 8 | 12 |

#### S4.3 Organoid areas

The organoid series come from the public OrganoIDNet images and their consensus manual masks, which two experts drew independently and reconciled (Kulkarni et al. 2024; Ferreira et al. 2025). The images were taken every two hours at a pixel width of $2.82\,\mu\mathrm{m}$; we use the masks without fitting a segmentation model, and the area of a mask is its pixel count times $(2.82\,\mu\mathrm{m})^2$.

The masks identify objects within an image, so we link them across consecutive images. Images are registered by phase correlation on twofold downsampled, band-pass filtered frames. A link requires a unique mutual best match with intersection over union at least 0.15, a centroid displacement of at most $20\,\mu\mathrm{m\,h}^{-1}$ times the time between the images, an area ratio of at most 2.5 and a cost, $0.75(1 - \mathrm{IoU})$ plus 0.25 times the relative displacement, at least 0.1 below the second-best match. Tracks are broken at ambiguous links, possible merges or splits, contact with the image border, large registration shifts and long gaps. Of the 109 tracks with at least 26 measurements, 104 contain only valid, single-component objects away from the image border. A quadratic fit to log area then assigns a trend class (Table S7): 15 of the 104 tracks meet the limits on scatter and jumps, 12 of these fall into one of the four classes, and two were set aside before fitting, leaving a ten-track cohort. From this cohort we fit the longest growth, saturation and stability tracks, `Mouse_2_tag00384`, `Mouse_2_tag00426` and `Mouse_2_tag00976`. These decisions were made from image and trajectory properties before model fitting, and all three tracks come from one imaging series. For display only, the second measurement of 00384 is replaced by the mean of its neighbours.

Table S7: Trend classes of the organoid log-area tracks. With the fitted quadratic $\hat{y}(s)$ on $[0, S]$, $\Delta\hat{y} = \hat{y}(S) - \hat{y}(0)$, $e = \hat{y}'(S/6)$, $l = \hat{y}'(5S/6)$, $R_y$ is the range of $\hat{y}$ and $P_y = \max \hat{y} - \hat{y}(0)$. Tracks must have residual standard deviation at most 0.10 and no step in log area above 0.3.

| Class | Criterion |
| --- | --- |
| Saturation | $\Delta\hat{y} \geq 0.3$, $e > 0$ and $l < 0.3e$ |
| Growth | $\Delta\hat{y} \geq 0.3$, $l \geq 0.3e$ and $l > 0$ |
| Decline | $\Delta\hat{y} \leq -0.2$ and $P_y \leq 0.05$ |
| Stability | $\lvert\Delta\hat{y}\rvert < 0.1$ and $R_y < 0.15$ |

### S5 Posterior predictive distributions

Figures S1–S5 show the posterior predictive distribution of every fit, one data set per row, with TVCM on the left and BVCBM on the right on a shared vertical range; for the organoids, TVCM lies above BVCBM, and each BVCBM panel uses the vertical range of the TVCM panel above it. Points show the observations, curves the predictive medians, and dark and light shading the central 75% and 95% pointwise intervals; day 1 is the first observation. The synthetic and mouse fits are those of Figs 5, 6 and 10, shown here at a larger size and with the 75% and 95% intervals in every panel, and the TVCM organoid fits are those of Fig. 12.

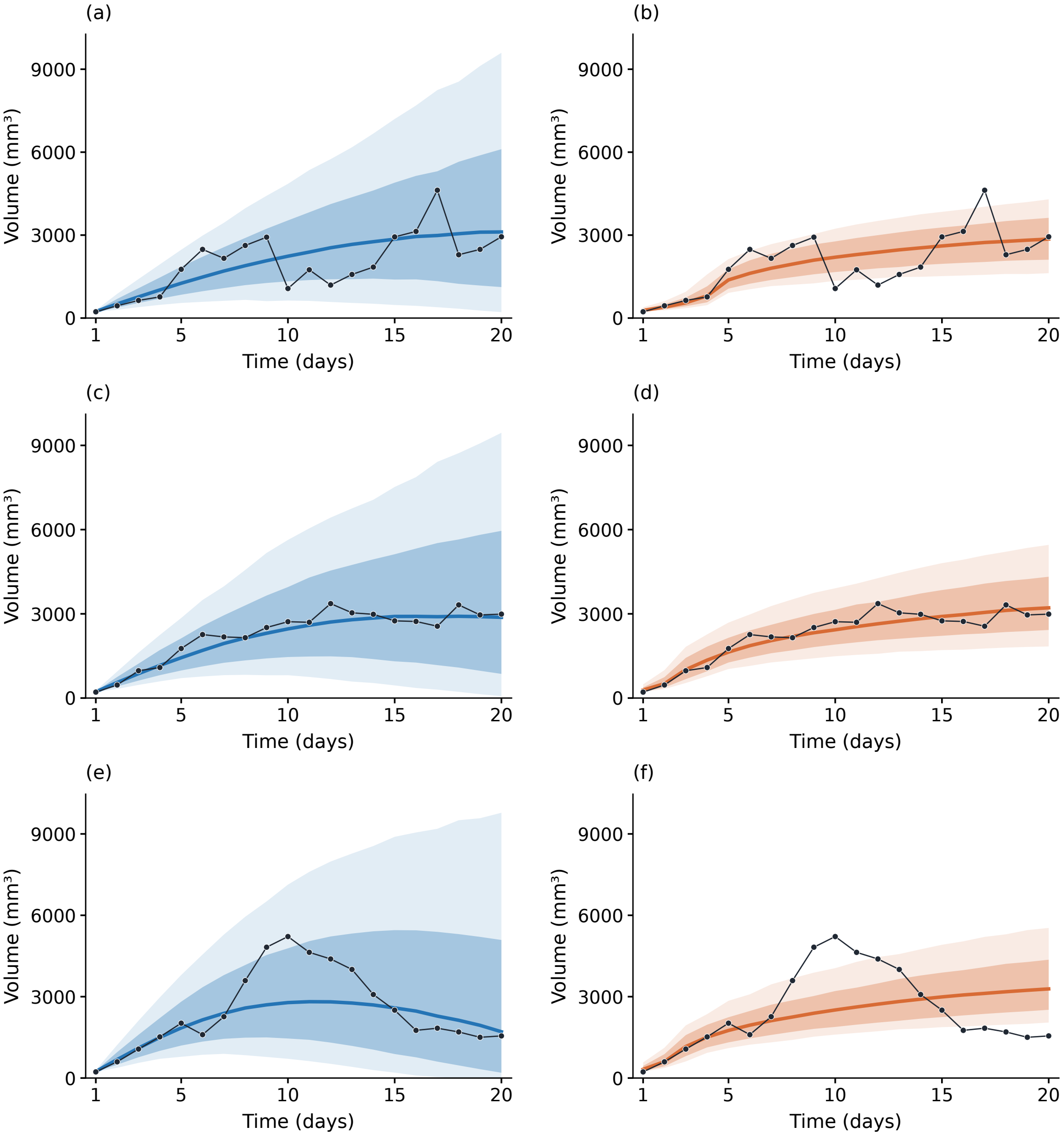


Figure S1: Posterior predictions for C_increase (a, b), C_stable (c, d) and C_decrease (e, f): TVCM (left) and BVCBM (right).

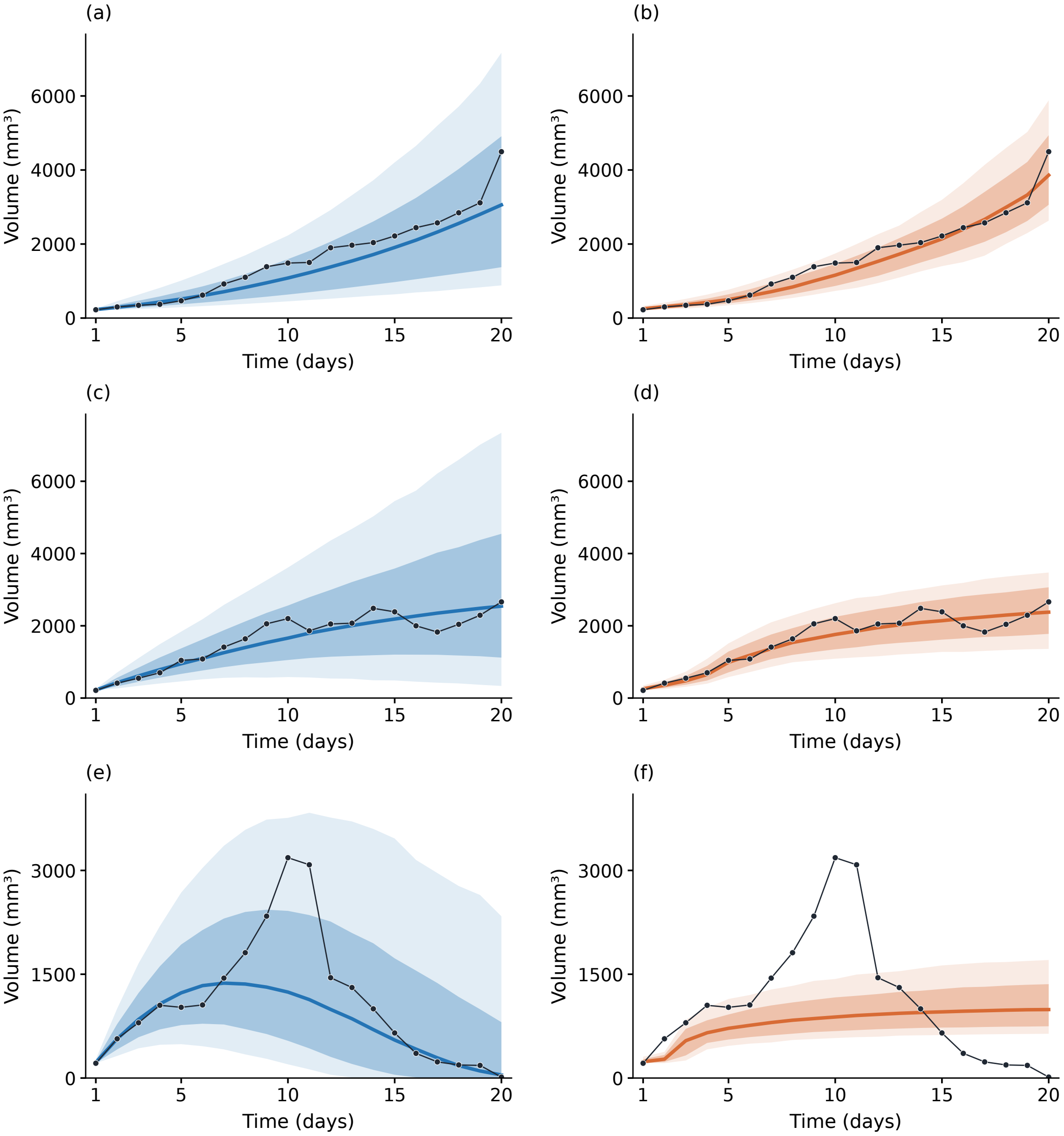


Figure S2: Posterior predictions for C_increase_slowing (a, b), C_stable_slowing (c, d) and C_decrease_slowing (e, f): TVCM (left) and BVCBM (right).

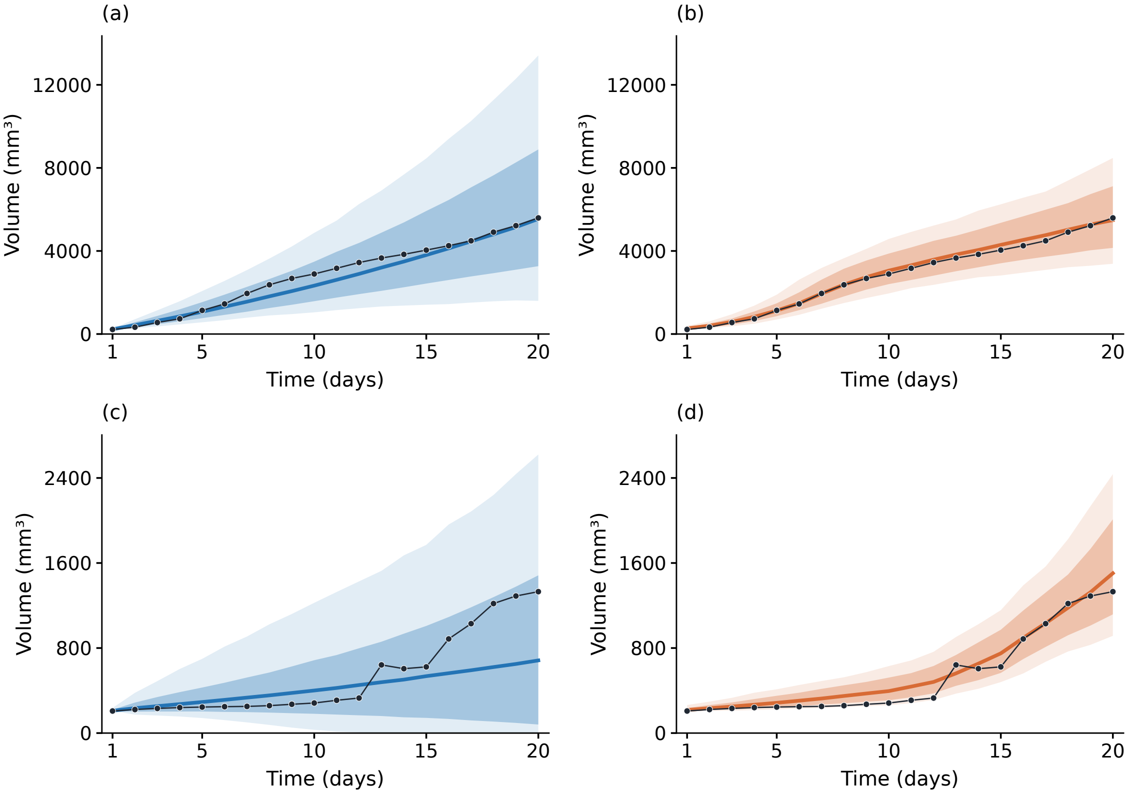


Figure S3: Posterior predictions for Tau_fast_slow (a, b) and Tau_slow_fast (c, d): TVCM (left) and BVCBM (right).

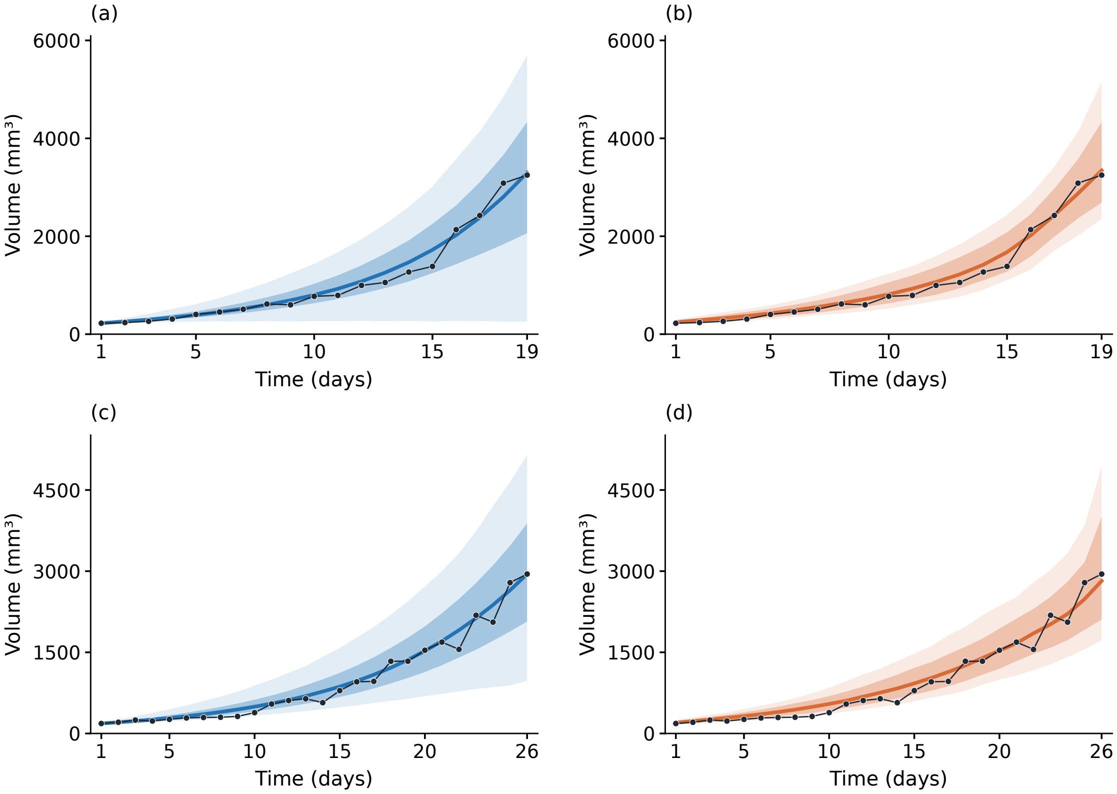


Figure S4: Posterior predictions for P01 (a, b) and P02 (c, d): TVCM (left) and BVCBM (right).

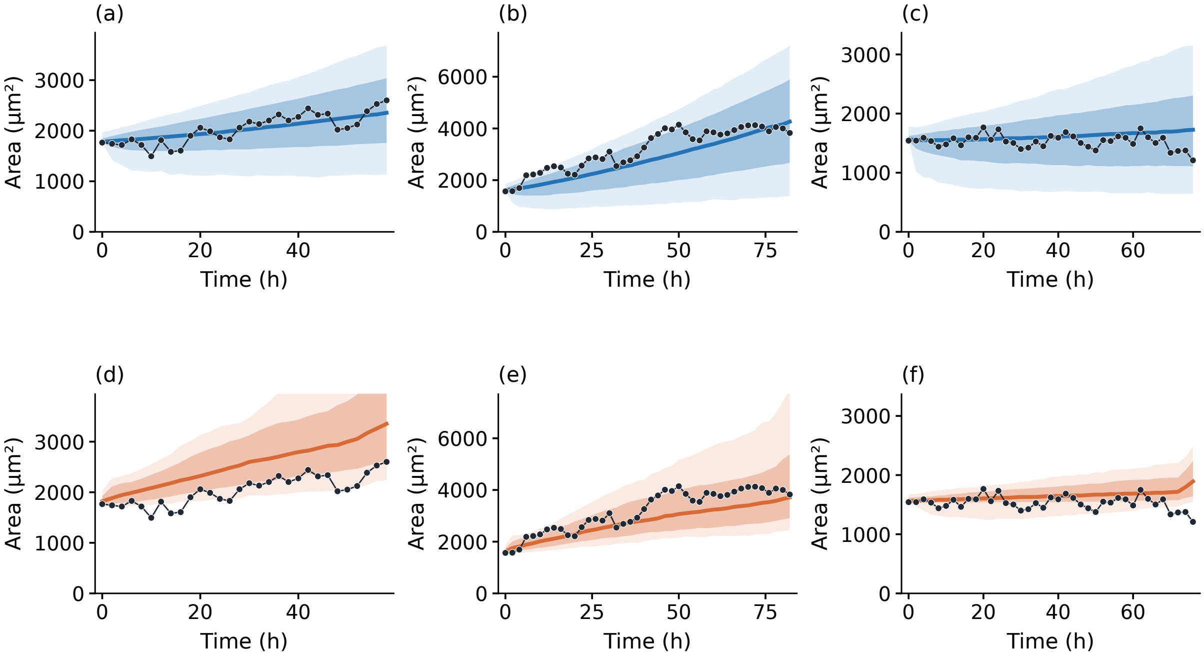


Figure S5: Posterior predictions for organoids 00384, 00426 and 00976 by column: TVCM (a–c) above BVCBM (d–f, latest SMC-ABC population). Each BVCBM panel uses the vertical range of the TVCM panel above it.

### S6 Marginal posterior distributions

Figures S6–S18 show the marginal posterior of every parameter for every fit, one data set per figure, in the format of Figs 7–9 and 11. Panels (a)–(k) show the TVCM parameters $T_1$, $T_2$, $k_p$, $\kappa$, $A_*$, $w_A$, $L$, $w_c$, $f$, $\upsilon$ and $\chi$ from its 10,000 final draws, and panels (l)–(t) the BVCBM parameters $p_{0,1}$, $p_{\mathrm{psc},1}$, $d_{\max,1}$, $g_1$, $p_{0,2}$, $p_{\mathrm{psc},2}$, $d_{\max,2}$, $g_2$ and $D_\tau$ from the weighted particles of the population in Table S3. Where almost all of a posterior lies in a small part of its prior range, an inset enlarges that part on the same vertical scale, as in Figs 7 and 8. Dashed lines show priors, black lines generating values, and red lines $10^{-4}$ per hour (Jenner et al. 2023) and, for the mice, the cell-number doubling time. A parameter whose marginal stays close to its prior is not identified by the size series under these priors.

**TVCM fitted to its own data.** The killing rate is the most concentrated TVCM parameter: in five of the six series its generating value lies within the high-density region, and for C_increase_slowing the posterior piles up at the lower end of the prior, below its generating value (Figs S6–S11, panels d). The velocity scale and the boundary-directed fraction of active motion also move away from their priors, with middle halves within about 600–1,300 $\mu\mathrm{m}\ \mathrm{h}^{-1}$ and 0.15–0.55 (panels j and k). The log-area width favours wide responses, except for C_increase_slowing, where it favours widths near one (panels f). The two cycle endpoints, the contact-inhibition coefficient, the live-area scale, the oxygen parameters and the waiting fraction stay close to their priors (panels a–c, e and g–i); the exceptions are $T_1$ for C_increase_slowing, which favours both ends of its range, and $T_2$ for the same series, which favours short values (Fig. S9a and b). These twenty-day volume series therefore inform TVCM’s loss and movement more than its cycle times.

**BVCBM fitted to TVCM data.** The invasion probability before the switch concentrates in all six fits, at about 0.004 to 0.1 per hour depending on the series (panels m). The switching day concentrates on days 2 to 5, except for C_increase_slowing, where it falls on the last days (panels t). After the early switch, every posterior draw of the depth lies below one model unit and the invasion probability has its middle half between about 0.1 and 0.8 per hour (panels r and q of Figs S6, S7, S8, S10 and S11). The division probabilities, the depth before the switch and the maturation ages stay broad (panels l, n, o, p and s), except that the maturation age before the switch favours long values for C_increase_slowing and C_decrease_slowing (Figs S9o and S11o).

**Both models fitted to BVCBM data.** BVCBM’s switching-day posteriors concentrate around the generating days, and its invasion probability before the switch concentrates near the generating value (Figs S12 and S13, panels t and m). Several other generating values lie in low-density regions, for example the maturation age before the switch in Tau_fast_slow and after the switch in Tau_slow_fast (Figs S12o and S13s). TVCM places the highest density of $\kappa$ at the lower end of its prior (panels d). For Tau_slow_fast, it also favours a short cycle at small size, low contact inhibition and narrow log-area widths, and places a sharp peak of the boundary-directed fraction at one, with a small excess at low values (Fig. S13a, c, f and k).

**Mouse tumours.** TVCM concentrates on a short cycle at small size, with middle halves of about 20 to 110 hours for P01 and 65 to 165 hours for P02, weak killing and low contact inhibition, and favours narrow log-area widths and directed motion (Figs S14 and S15, panels a, d, c, f and k); its other parameters stay broad. BVCBM concentrates its invasion probability before the switch at about 0.004 to 0.008 per hour, places its maturation age before the switch at long values and its switch late (panels m, o and t), and leaves the second-phase parameters broad, because little of each series follows the switch.

**Organoids.** The cycle at small size concentrates at short values, most sharply for 00426, at about 7 to 11 hours, then for 00384, and least for 00976 (Figs S16–S18, panels a). The killing rate has an interior peak at about 0.02 to 0.04 per hour for 00426 and favours weak to moderate killing for 00384 and weak killing for 00976 (panels d). Most other parameters stay close to their priors; 00426 also favours low contact inhibition and narrow log-area widths (Fig. S17c and f). In BVCBM’s posteriors, every particle for 00384 and 00976, and particles carrying about 70% of the weight for 00426, have a first-phase depth below one model unit, so that ordinary division does not occur before the switch in these draws (panels n; the insets for 00384 and 00976 show this mass, whereas for 00426 the density estimate spreads it over several model units). Growth in this phase comes from invasion, whose probability has middle halves of about 0.4 to 0.9 per hour for 00384 and about 0.002 to 0.006 per hour for 00976 (panels m); for 00426 its marginal is about as wide as the prior. The switch falls on day 3, the last day, with probability about 0.65 for 00384 and on the last day with probability about 0.85 for 00976, whereas for 00426 the switching day stays close to its prior (panels t).

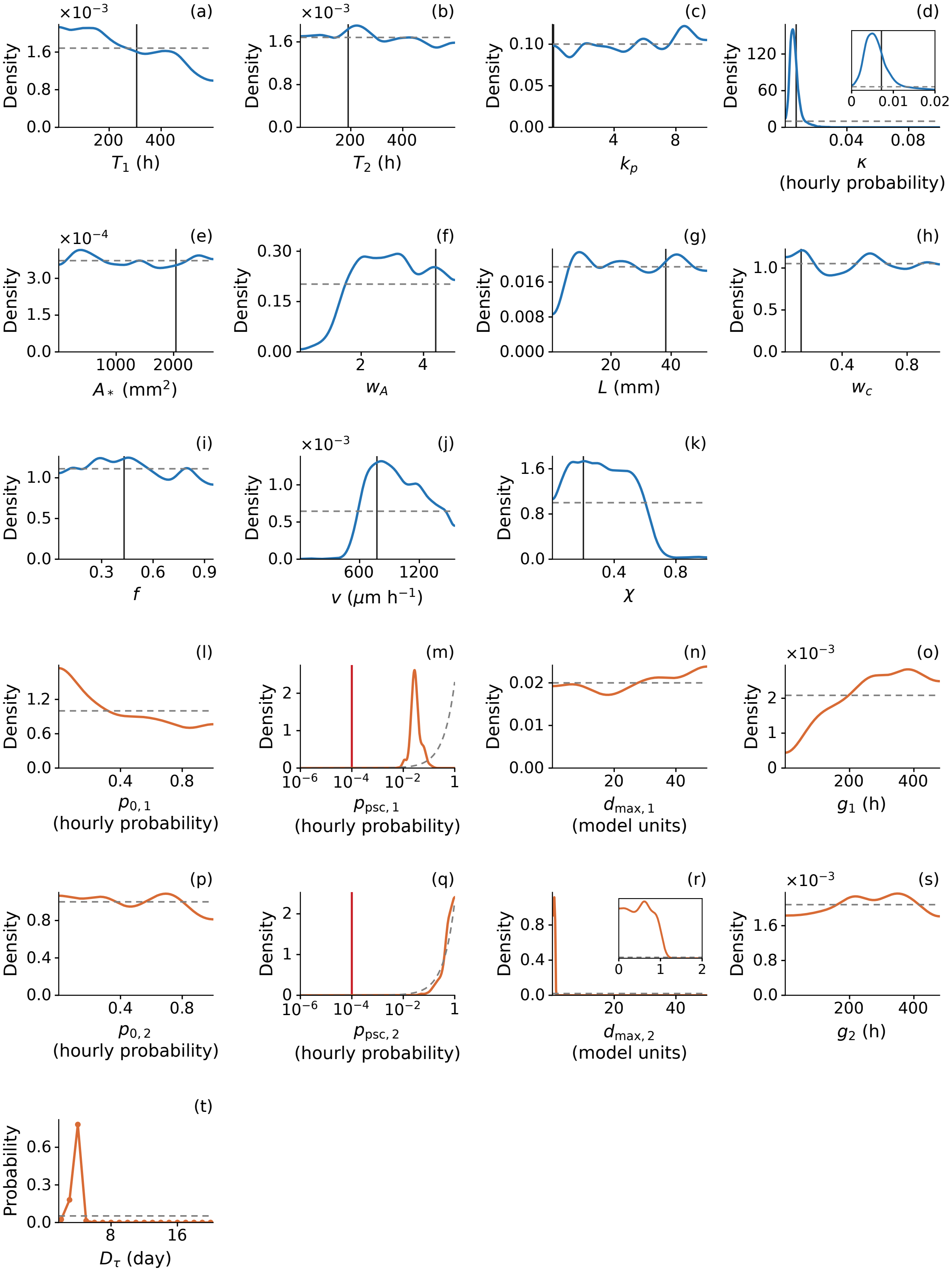


Figure S6: Marginal posteriors for C_increase: TVCM (a–k) and BVCBM (l–t).

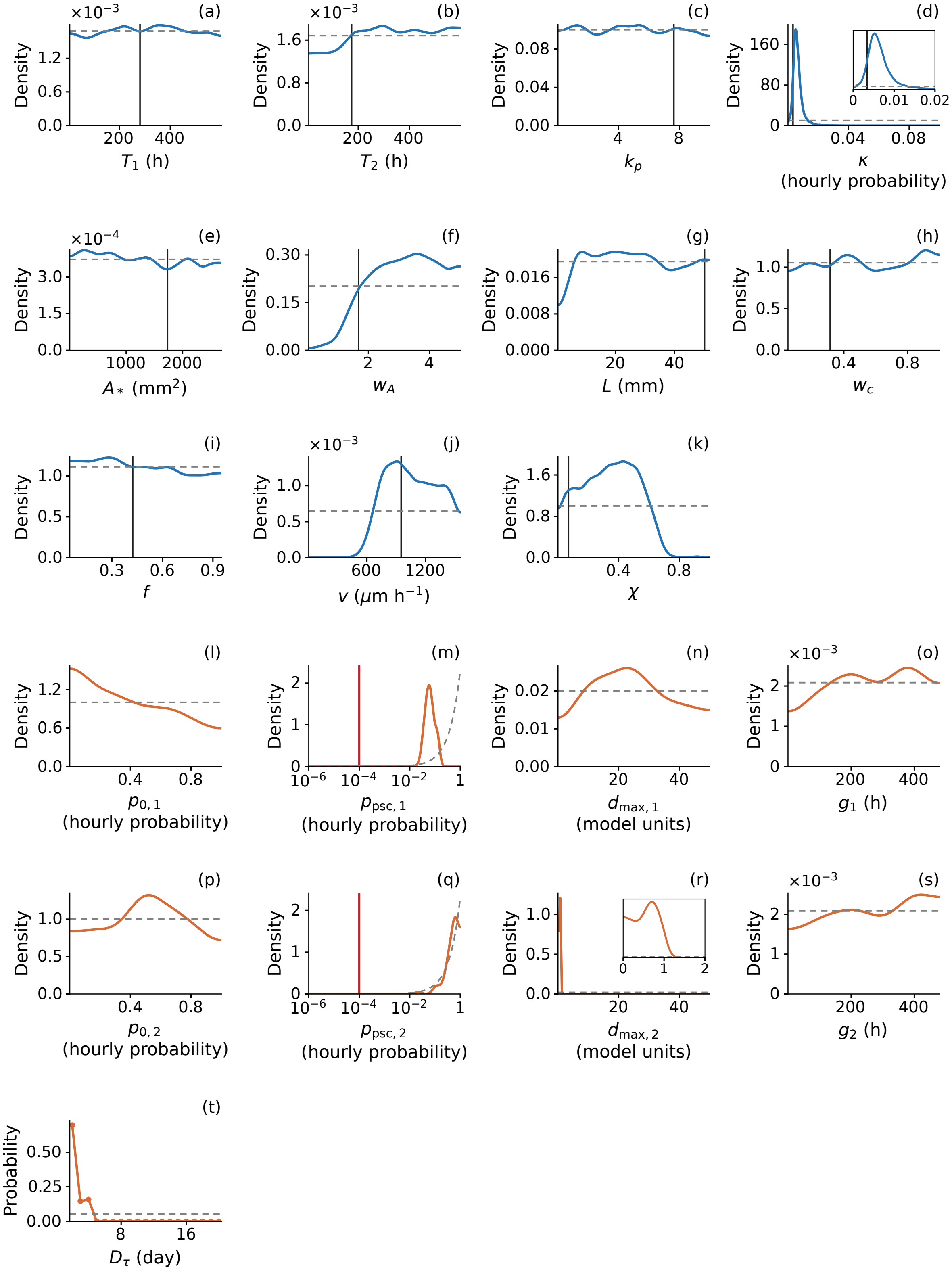


Figure S7: Marginal posteriors for C_stable: TVCM (a–k) and BVCBM (l–t).

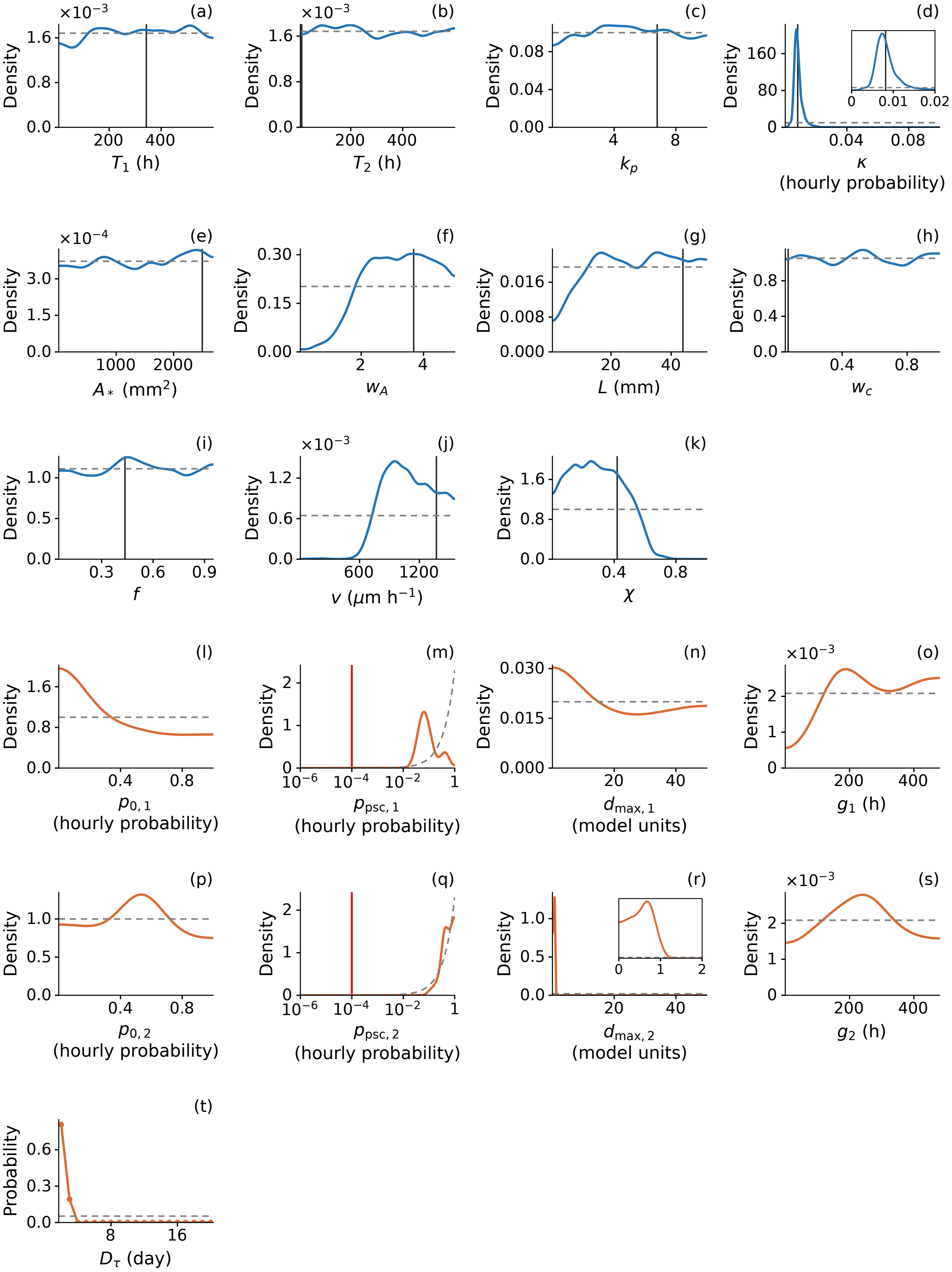


Figure S8: Marginal posteriors for C_decrease: TVCM (a–k) and BVCBM (l–t).

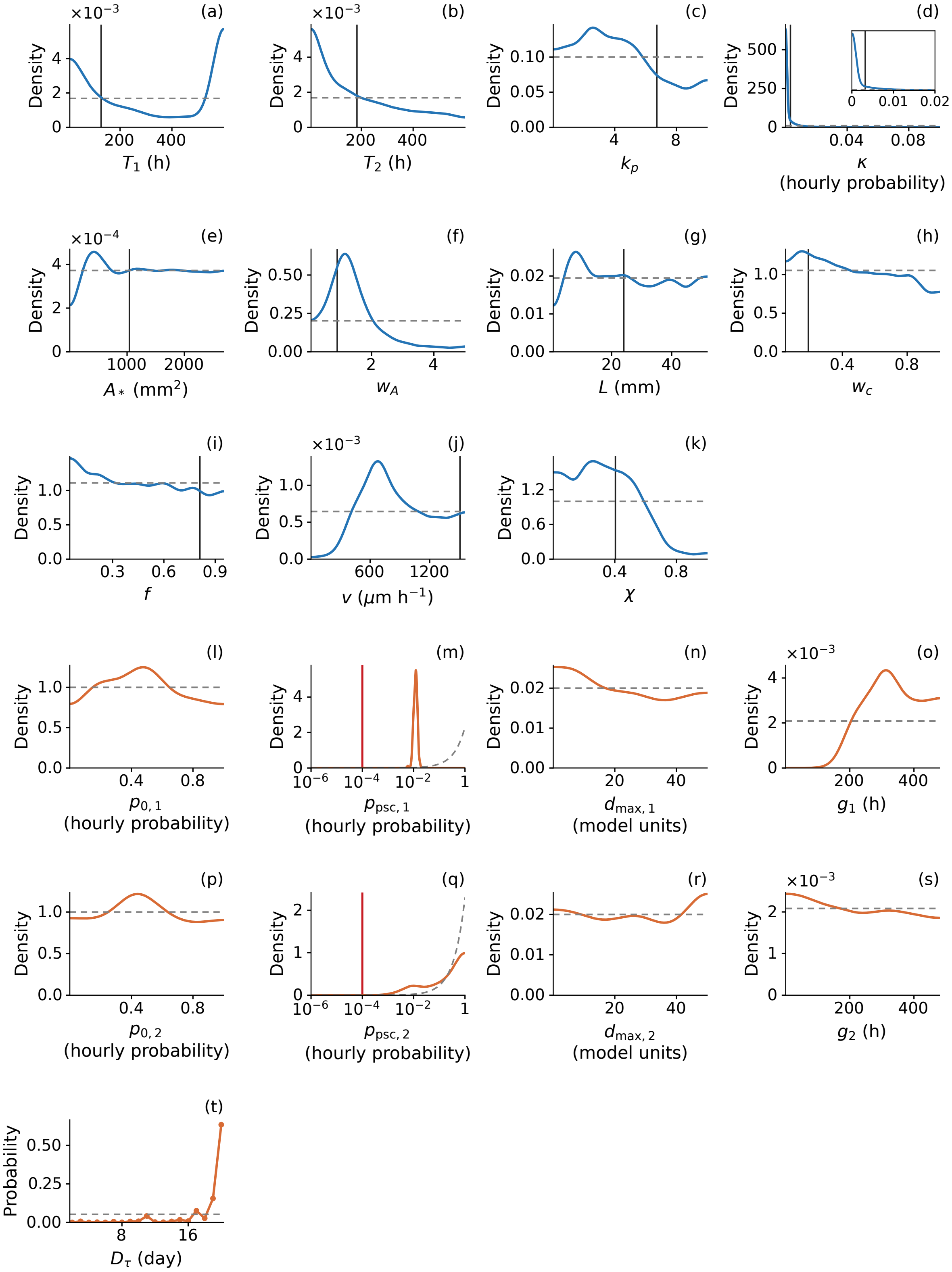


Figure S9: Marginal posteriors for C_increase_slowing: TVCM (a–k) and BVCBM (l–t).

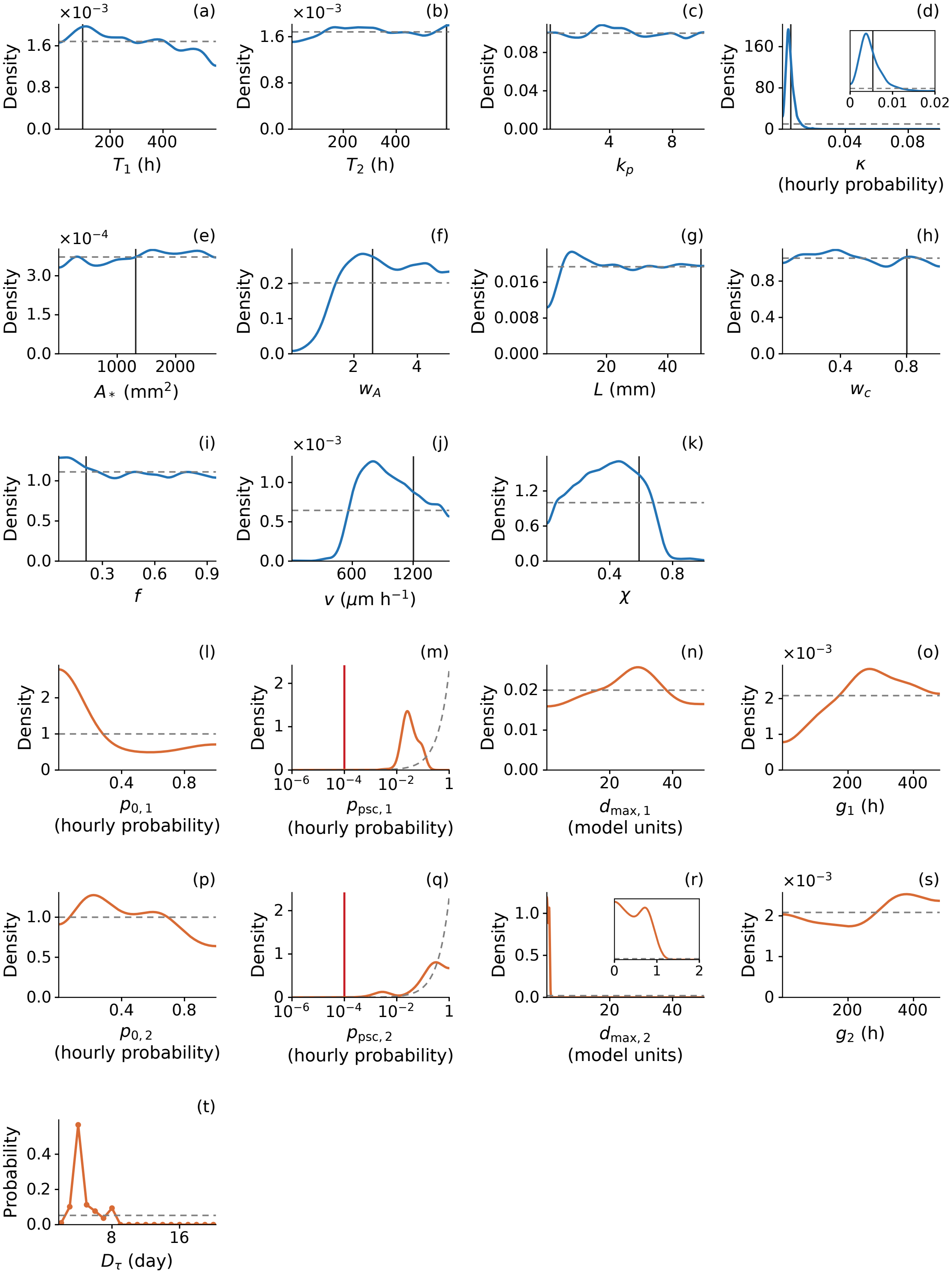


Figure S10: Marginal posteriors for C_stable_slowing: TVCM (a–k) and BVCBM (l–t).

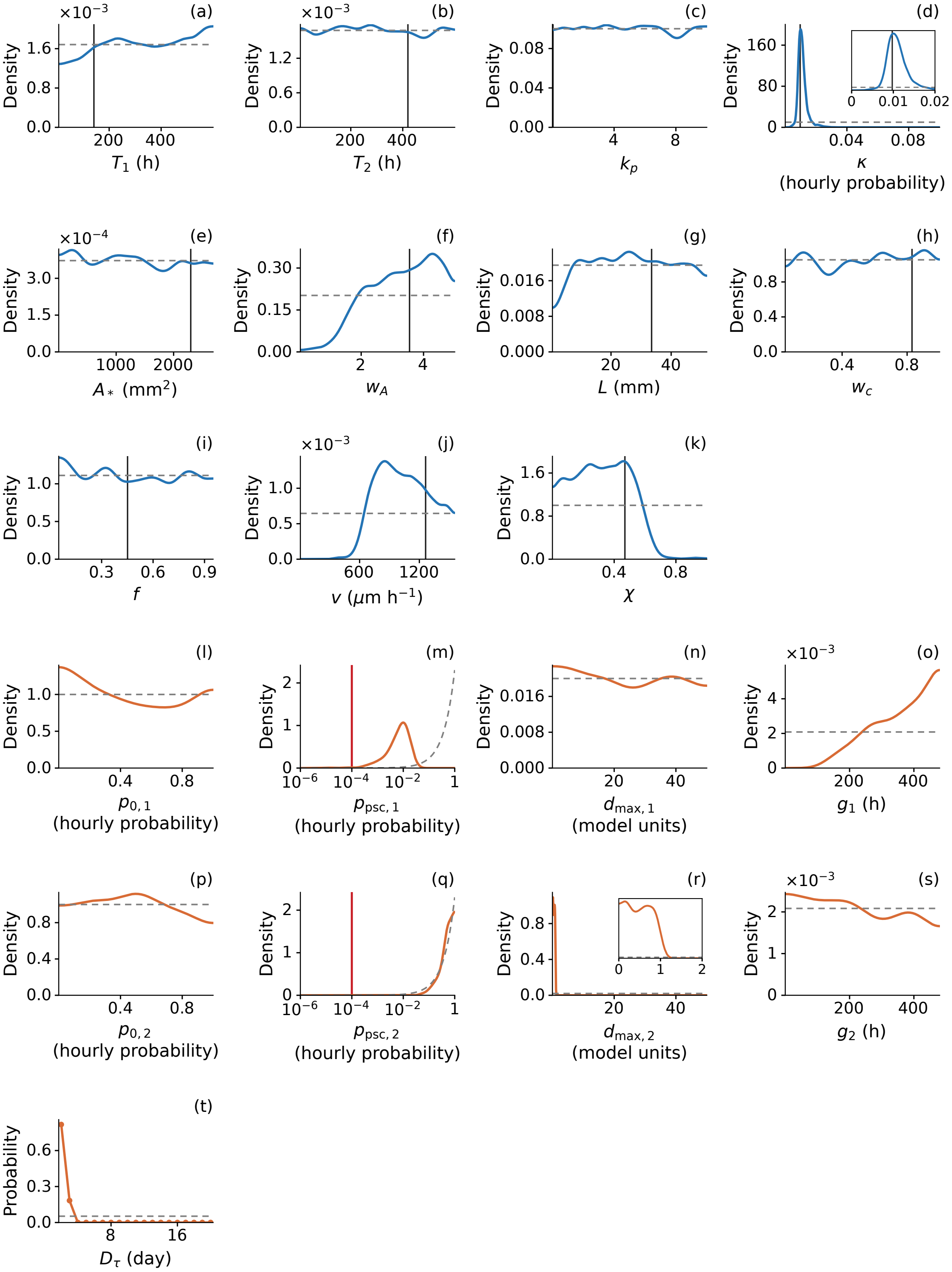


Figure S11: Marginal posteriors for C_decrease_slowing: TVCM (a–k) and BVCBM (l–t).

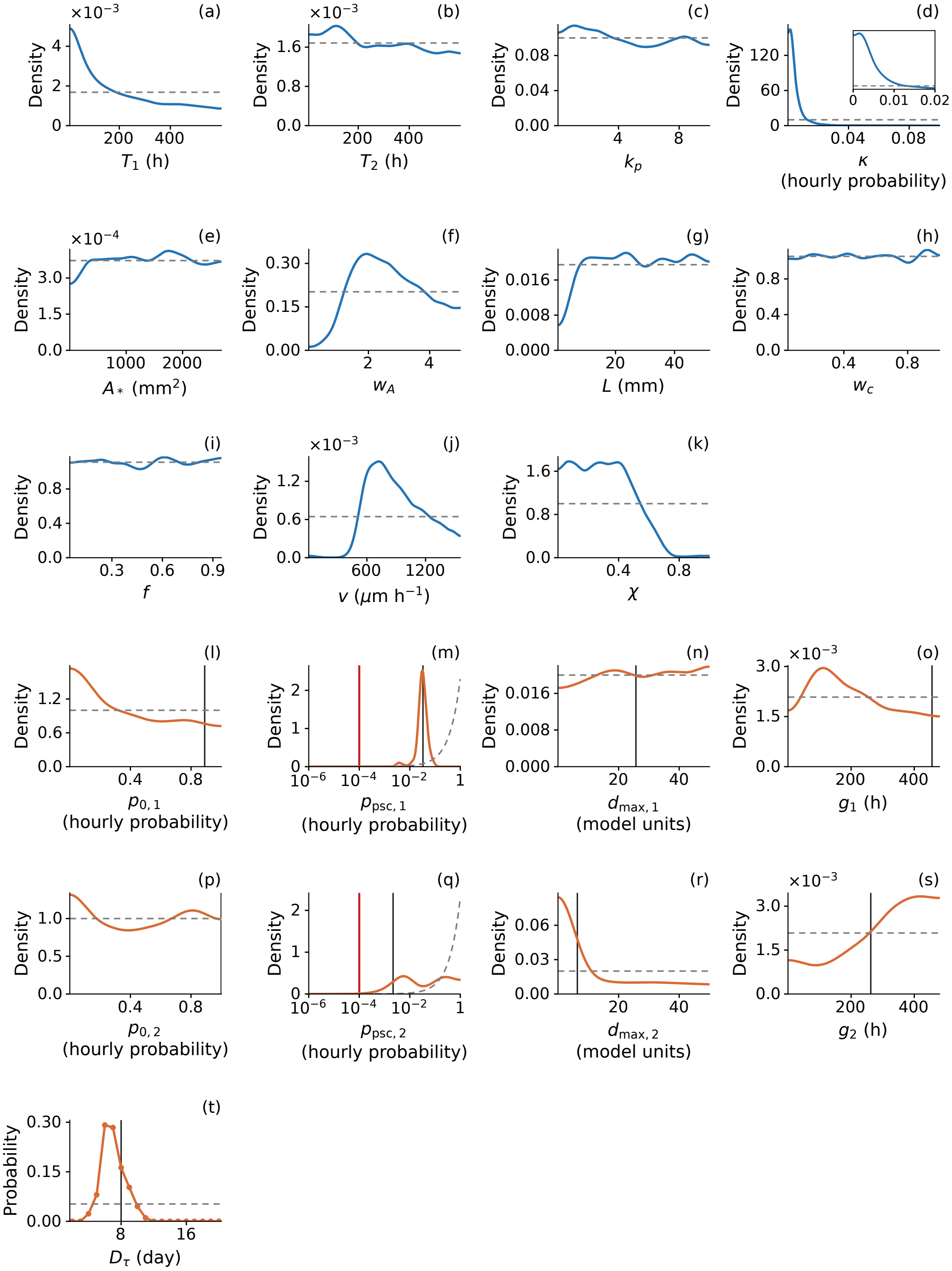


Figure S12: Marginal posteriors for Tau_fast_slow: TVCM (a–k) and BVCBM (l–t).

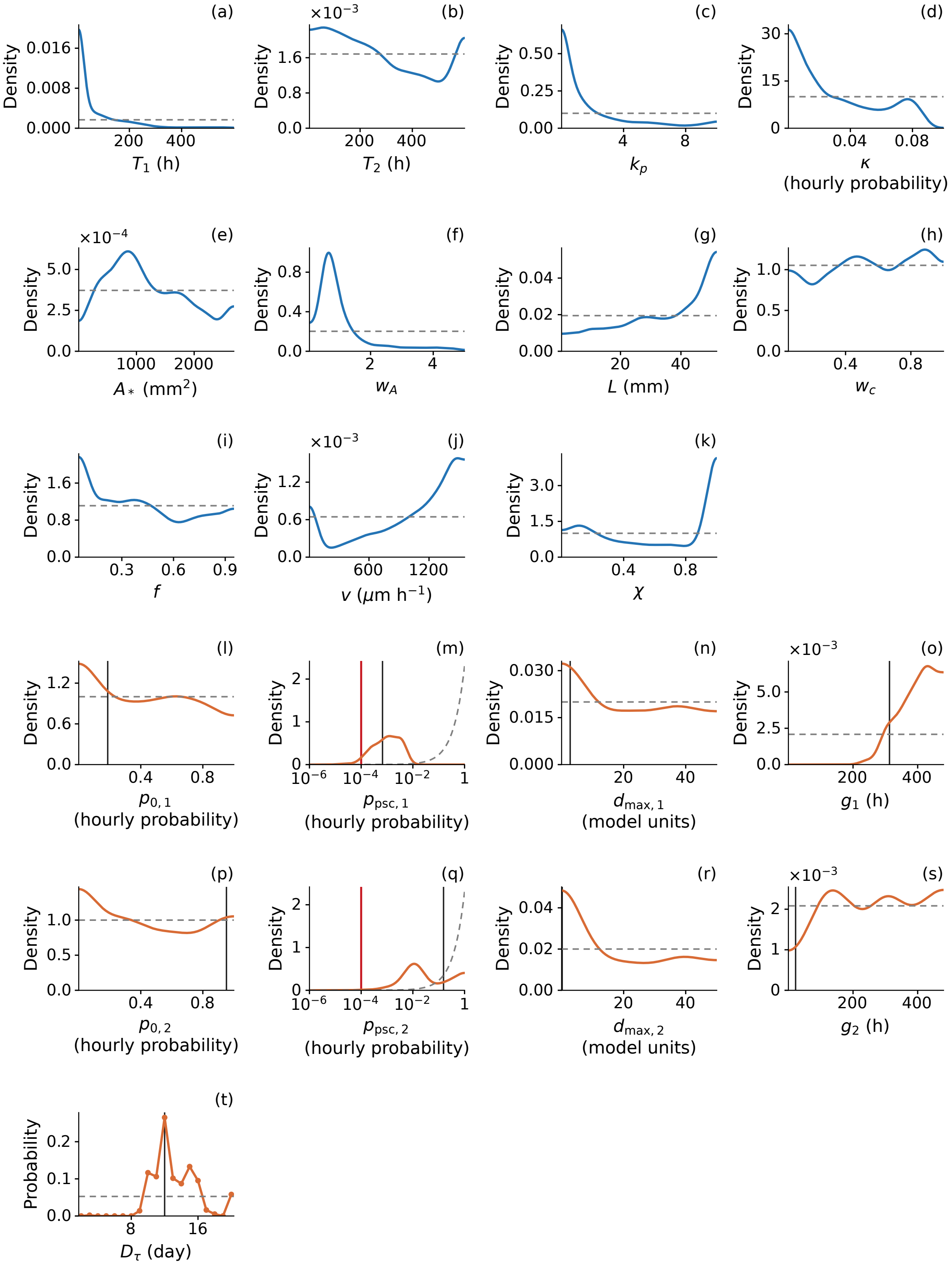


Figure S13: Marginal posteriors for Tau_slow_fast: TVCM (a–k) and BVCBM (l–t).

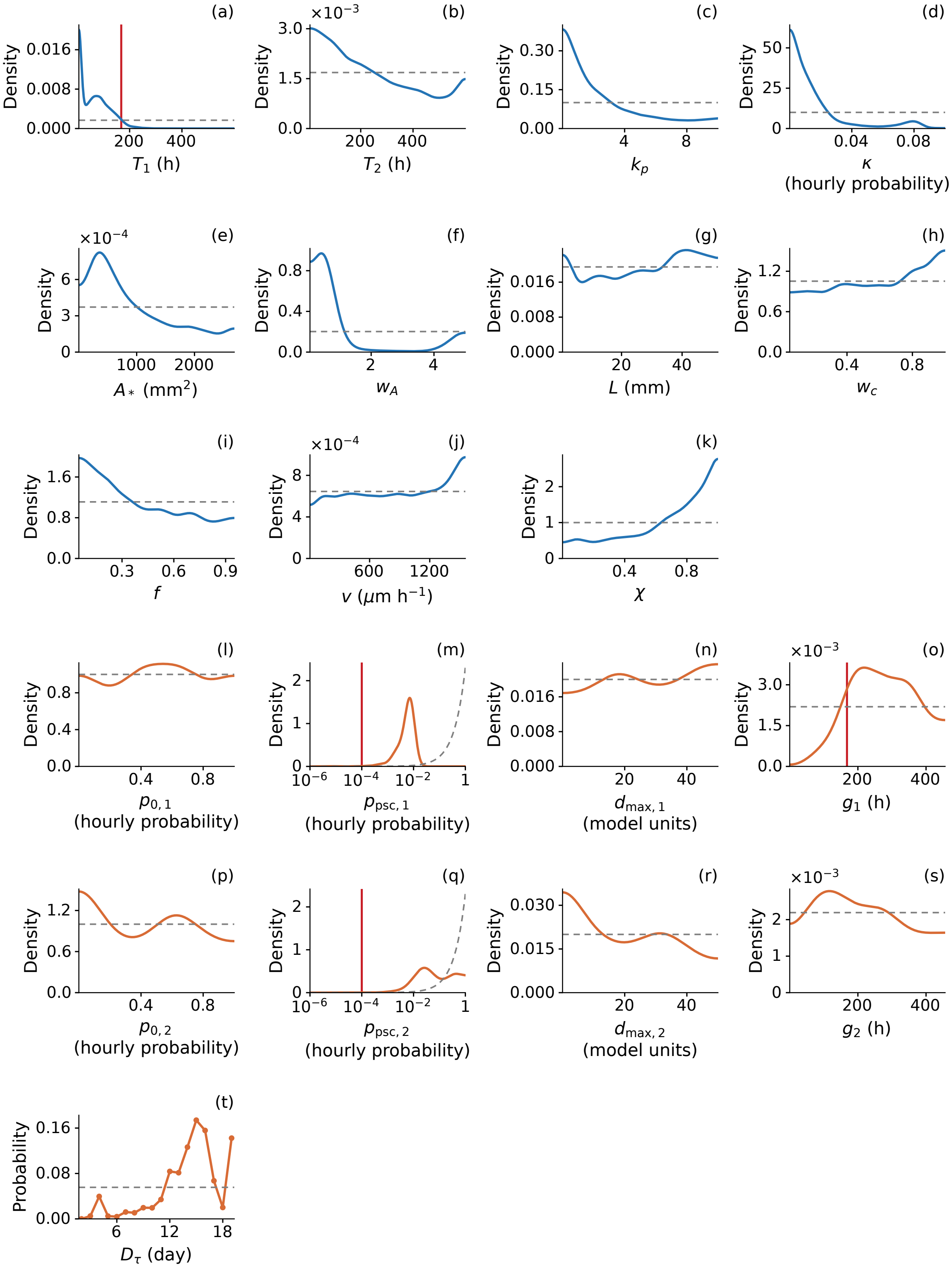


Figure S14: Marginal posteriors for P01: TVCM (a–k) and BVCBM (l–t).

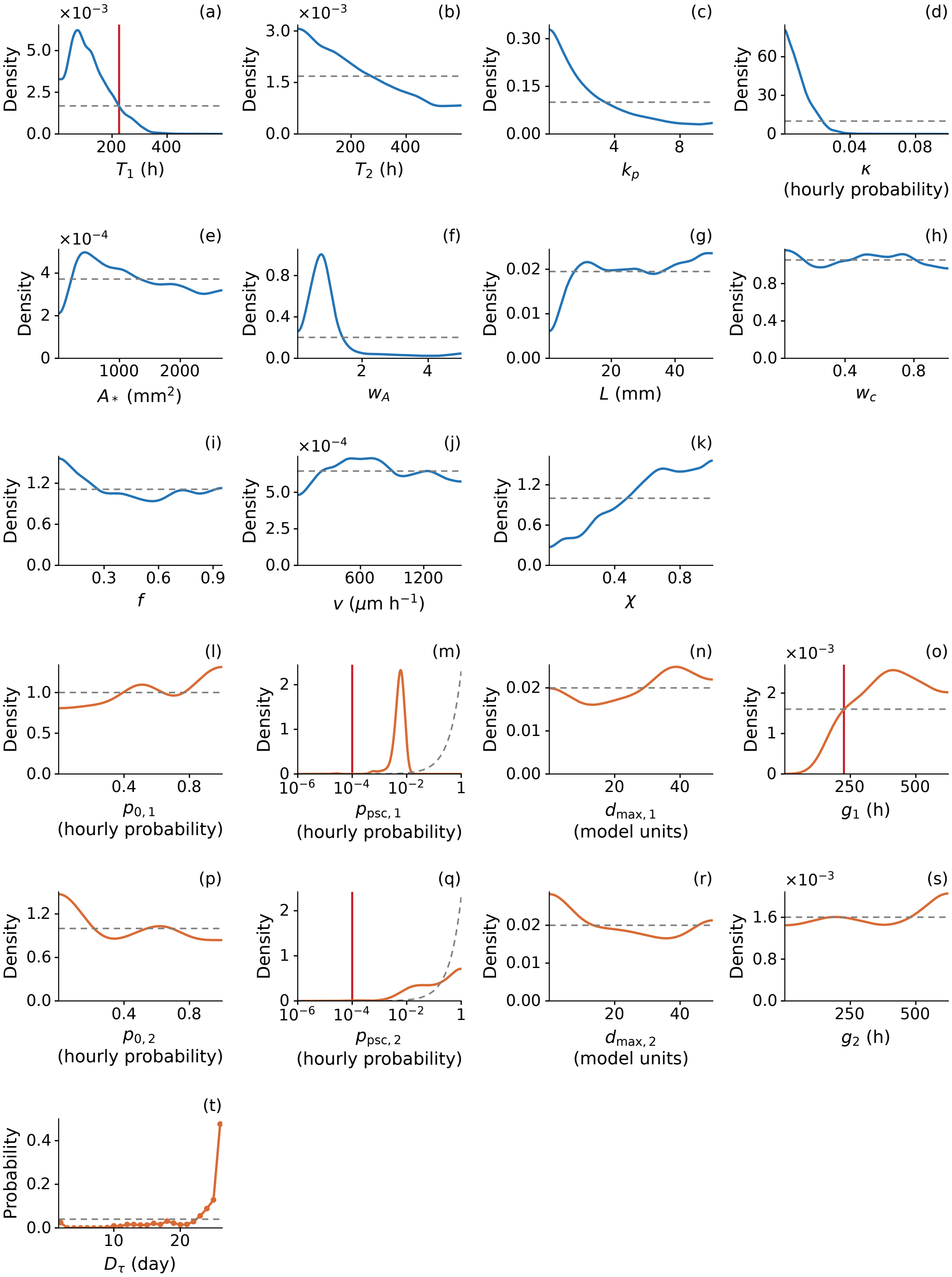


Figure S15: Marginal posteriors for P02: TVCM (a–k) and BVCBM (l–t).

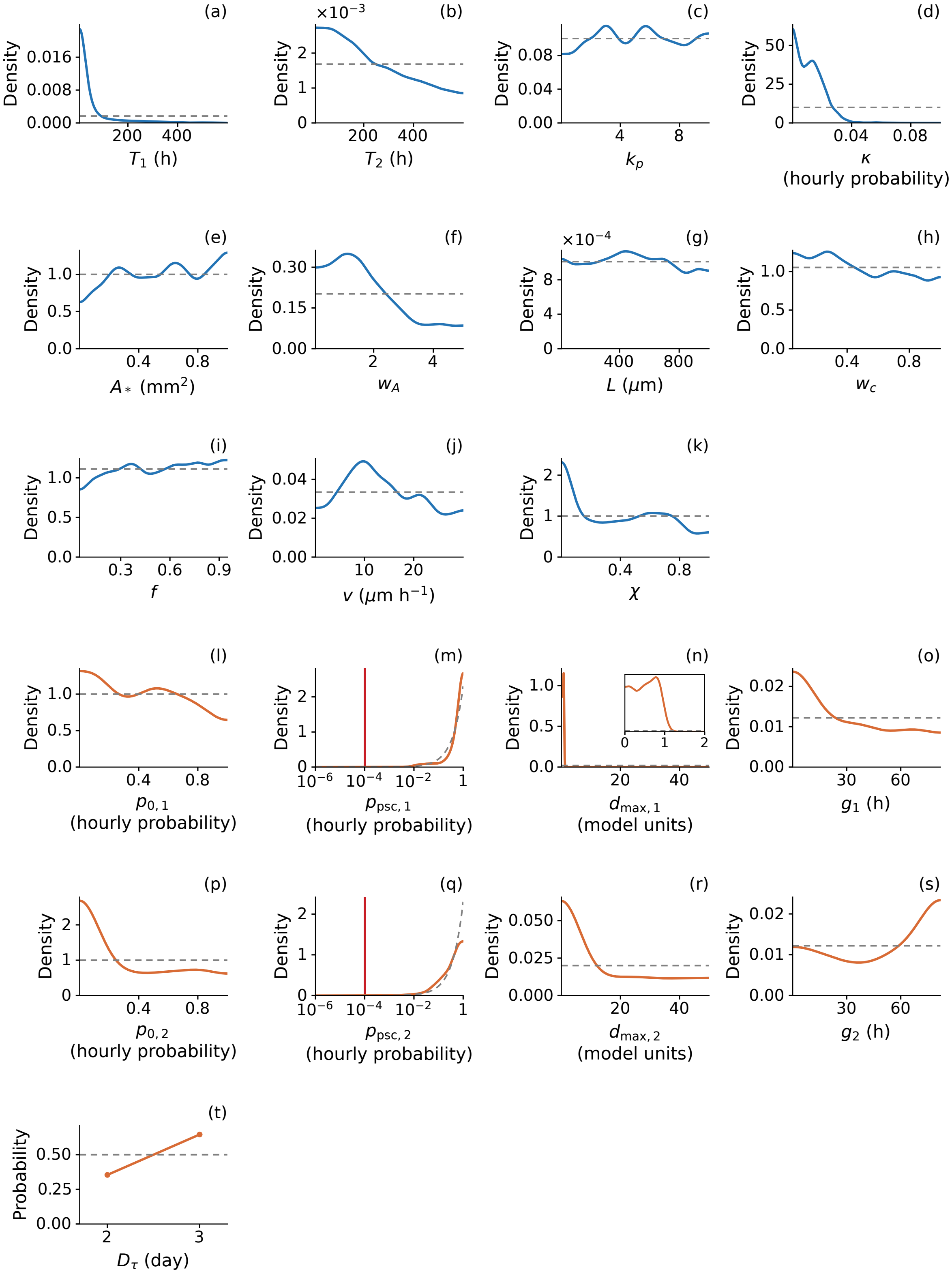


Figure S16: Marginal posteriors for organoid 00384: TVCM (a–k) and BVCBM (l–t).

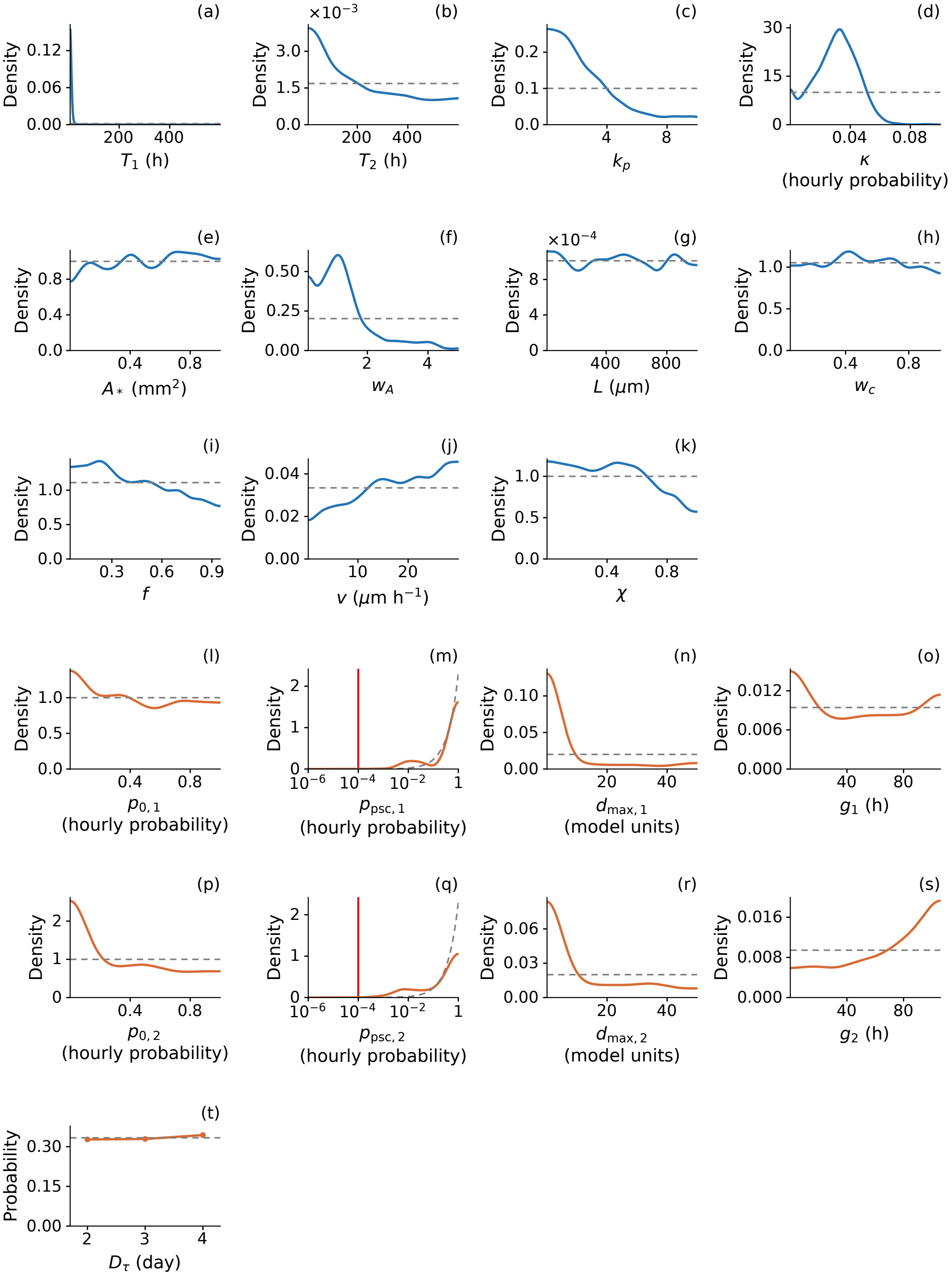


Figure S17: Marginal posteriors for organoid 00426: TVCM (a–k) and BVCBM (l–t).

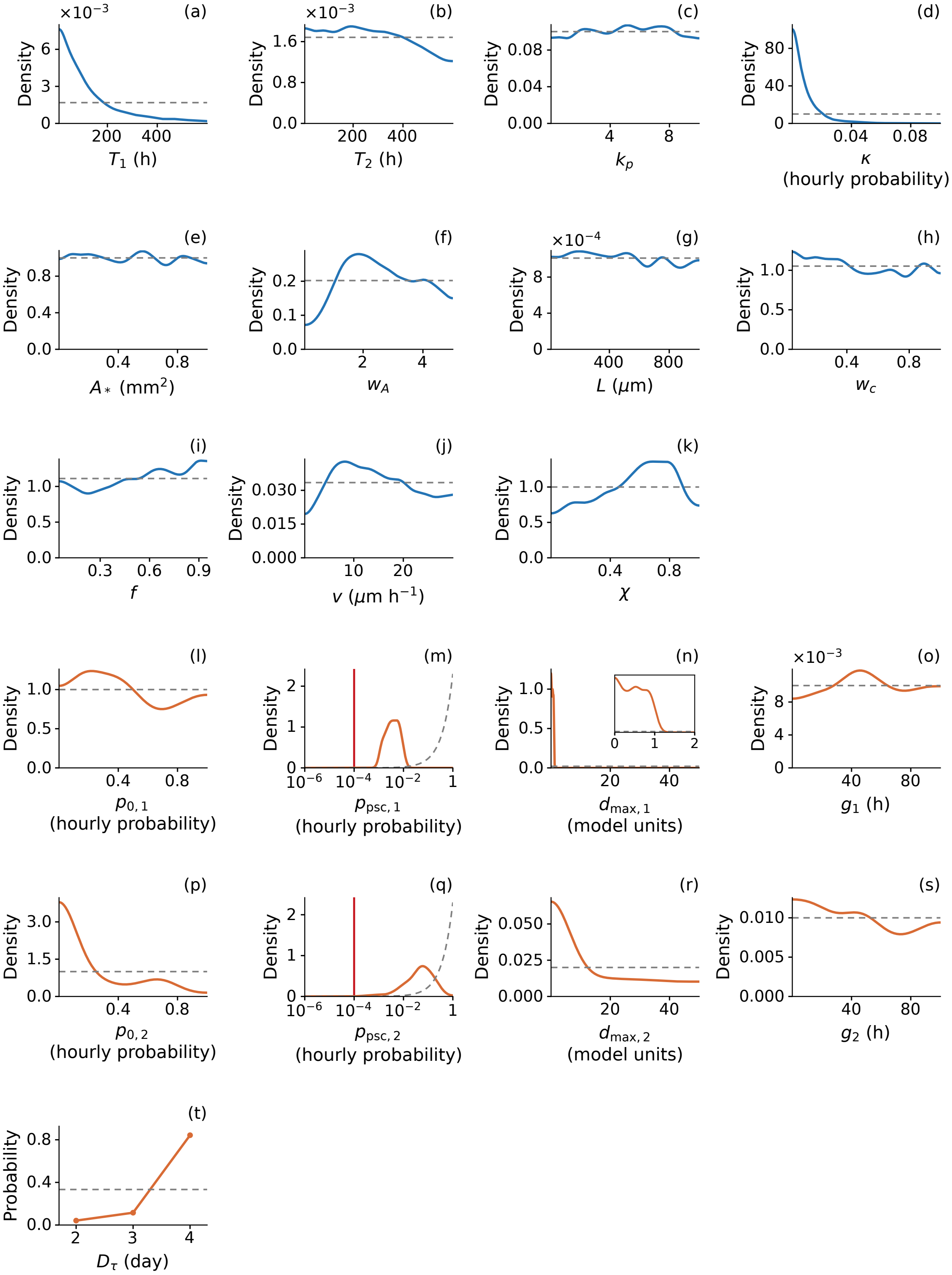


Figure S18: Marginal posteriors for organoid 00976: TVCM (a–k) and BVCBM (l–t).

### S7 BVCBM posteriors across SMC-ABC populations

The main text uses the latest saved SMC-ABC population of each BVCBM fit. Figures S19 and S20 show how the posterior reaches that population for C_stable and for the two mouse tumours, in the format of Section S6.

**C_stable.** In population 1, the switching day, the depth after the switch and the invasion probability after the switch are close to their priors (Fig. S19a, e and i). By population 8, the switching day favours the first and the last days, the depth after the switch is highest near zero, and the invasion probability after the switch has moved away from the upper end of its prior (Fig. S19b, f and j). From population 15 onwards, the switching day concentrates on the first days, day 2 in the latest population, the depth after the switch lies below one model unit, and the invasion probability after the switch concentrates between about 0.1 and 1 per hour (Fig. S19c, d, g, h, k and l). The posterior therefore concentrates on cellular dynamics in which ordinary division stops after an early switch and invasion carries further growth, whereas the generating TVCM tumour keeps dividing while surface cells are killed. This is consistent with the behaviour expected of ABC under misspecification, in which the posterior concentrates on a pseudo-true value as the tolerance shrinks (Frazier et al. 2020).

**Mouse tumours.** In population 1, the invasion probability before the switch follows its prior (Fig. S20a and e), as in Wang et al. (2024a), who found the invasion posteriors of these mice close to their priors with the same uniform priors and the same log-scale discrepancy. Over the following populations, the posterior moves to lower values and, by the latest population, narrows onto about 0.004 to 0.008 per hour

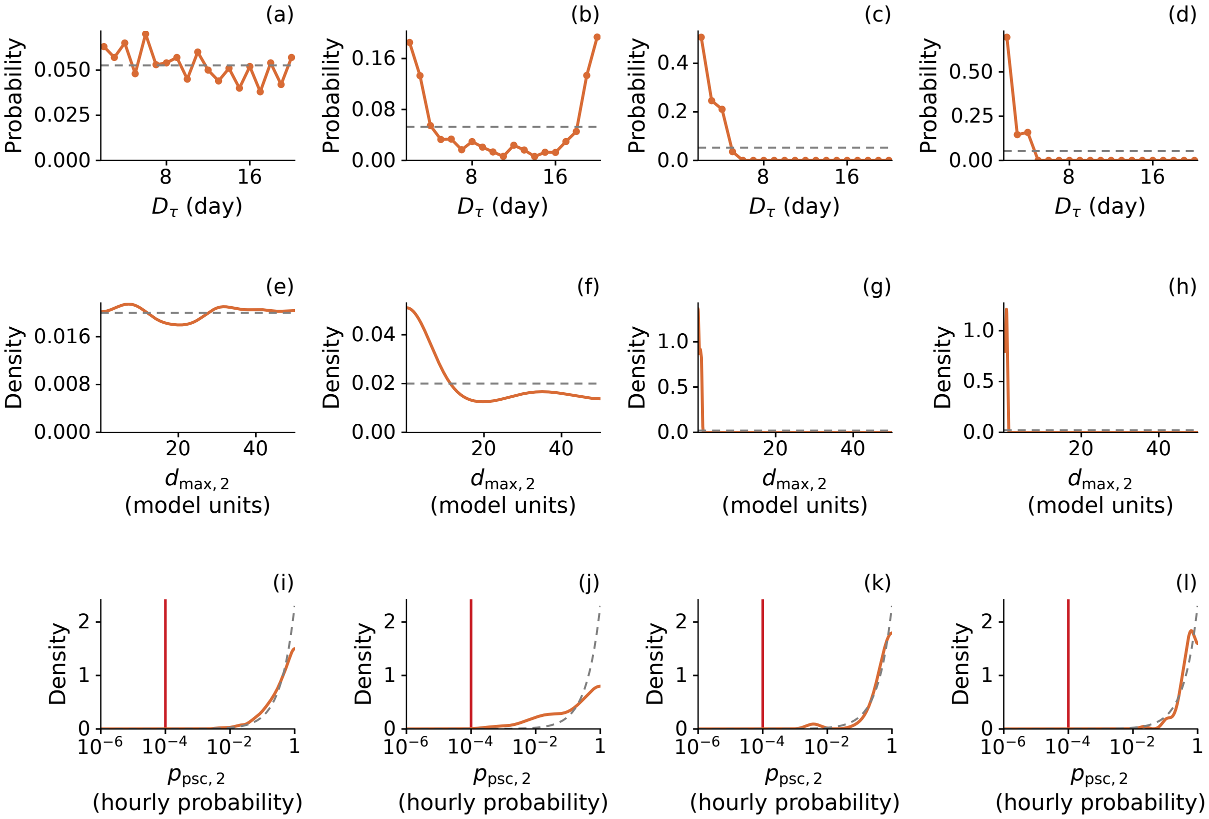


Figure S19: BVCBM marginal posteriors for C_stable in SMC-ABC populations 1, 8, 15 and 22, the latest, by column: switching day $D_\tau$ (a–d), depth after the switch $d_{\max,2}$ (e–h) and invasion probability after the switch $p_{\mathrm{psc},2}$ on a log axis (i–l). Red lines: $10^{-4}$ per hour; dashed lines show priors.

(Fig. S20b–d and f–h). The maturation age before the switch follows its prior in population 1, favours short values in population 4, and from population 8 onwards places most of its mass to the right of the cell-number doubling time (Fig. S20i–p). The two analyses therefore agree where they overlap, and the further populations concentrate the posterior on maturation ages longer than the cell-number doubling time.

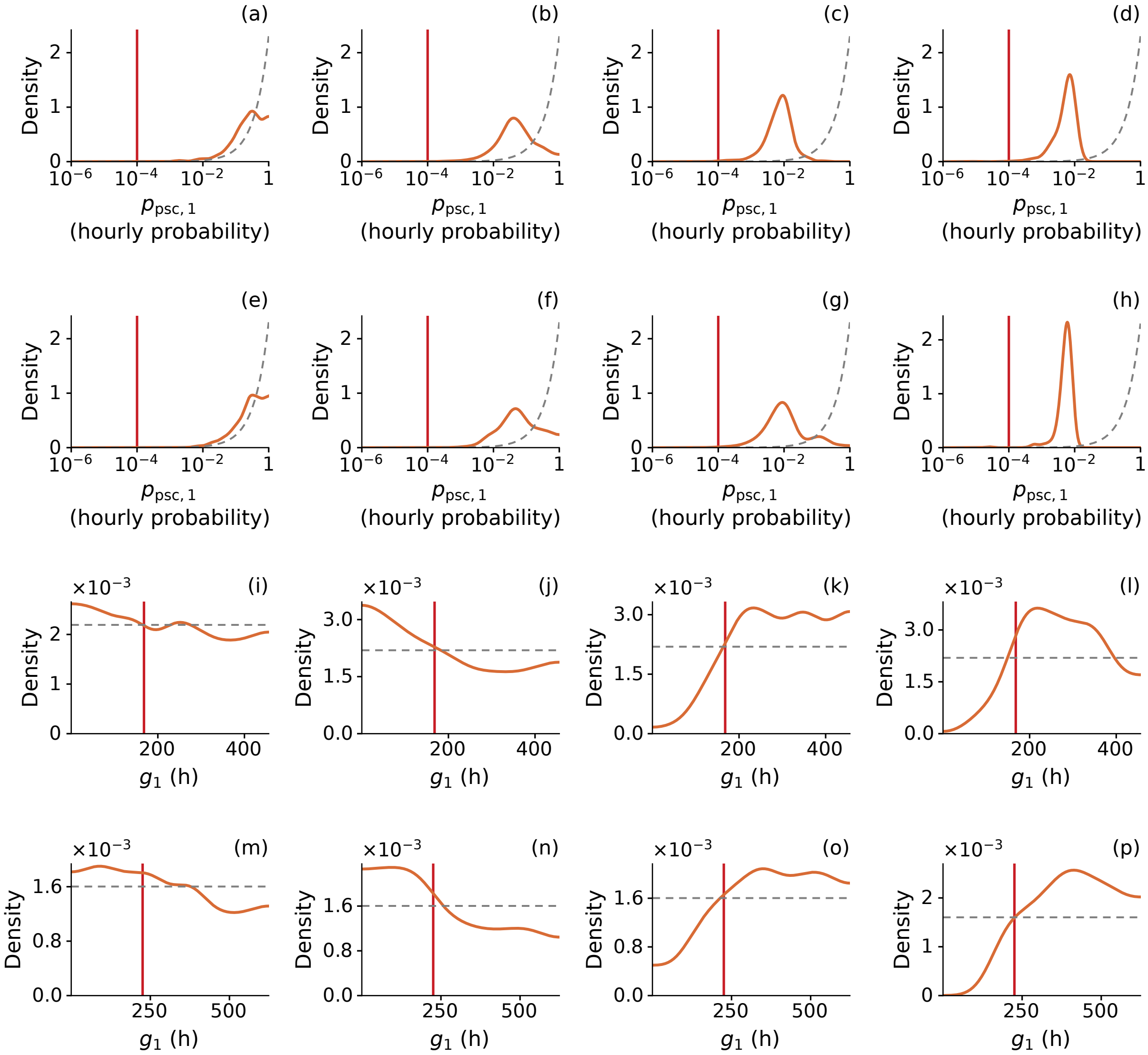


Figure S20: BVCBM marginal posteriors for the mice in SMC-ABC populations 1, 4, 8 and the latest (17 for P01 and 16 for P02), by column: $p_{psc,1}$ on a log axis for P01 (a–d) and P02 (e–h), and $g_1$ for P01 (i–l) and P02 (m–p). Red lines: $10^{-4}$ per hour (a–h) and the cell-number doubling time of each tumour (i–p); dashed lines show priors.

Conor Durkan, Artur Bekasov, Iain Murray, and George Papamakarios. nflows: normalizing flows in PyTorch. Zenodo, version 0.14, 2020.

Nathalia Ferreira, Ajinkya Kulkarni, David Agorku, Teona Midelashvili, Olaf Hardt, Tobias J. Legler, Philipp Ströbel, Lena-Christin Conradi, Frauke Alves, Fernanda Ramos-Gomes, and M. Andrea Markus. OrganoIDNet: a deep learning tool for identification of therapeutic effects in PDAC organoid-PBMC co-cultures from time-resolved imaging data. *Cellular Oncology*, 48(1):101–122, 2025. doi: 10.1007/s13402-024-00958-2.

David T. Frazier, Christian P. Robert, and Judith Rousseau. Model misspecification in approximate Bayesian computation: consequences and diagnostics. *Journal of the Royal Statistical Society: Series B*, 82(2):421–444, 2020. doi: 10.1111/rssb.12356.

Daniel T. Gillespie. Exact stochastic simulation of coupled chemical reactions. *The Journal of Physical Chemistry*, 81(25):2340–2361, 1977. doi: 10.1021/j100540a008.

David Greenberg, Marcel Nonnenmacher, and Jakob Macke. Automatic posterior transformation for likelihood-free inference. In *Proceedings of the 36th International Conference on Machine Learning*, volume 97 of *Proceedings of Machine Learning Research*, pages 2404–2414, 2019.

Adrianne L. Jenner, Federico Frascoli, Adelle C. F. Coster, and Peter S. Kim. Enhancing oncolytic virotherapy: observations from a Voronoi cell-based model. *Journal of Theoretical Biology*, 485:110052, 2020. doi: 10.1016/j.jtbi.2019.110052.

Adrianne L. Jenner, Wayne Kelly, Michael Dallaston, Robyn Araujo, Isobelle Parfitt, Dominic Steinitz, Pantea Pooladvand, Peter S. Kim, Samantha J. Wade, and Kara L. Vine. Examining the efficacy of localised gemcitabine therapy for the treatment of pancreatic cancer using a hybrid agent-based model. *PLoS Computational Biology*, 19(1):e1010104, 2023. doi: 10.1371/journal.pcbi.1010104.

Emmanuel Klinger, Dennis Rickert, and Jan Hasenauer. pyABC: distributed, likelihood-free inference. *Bioinformatics*, 34(20):3591–3593, 2018. doi: 10.1093/bioinformatics/bty361.

A. N. Kolmogorov. *Foundations of the Theory of Probability*. Chelsea Publishing Company, New York, 2 edition, 1956. English translation edited by Nathan Morrison.

Ajinkya Kulkarni, Nathalia Ferreira, Riccardo Scodellaro, Dolma Choezom, and Frauke Alves. A curated cell life imaging dataset of immune-enriched pancreatic cancer organoids with pre-trained AI models. *Scientific Data*, 11:820, 2024. doi: 10.1038/s41597-024-03631-3.

Finn A. Meineke, Christopher S. Potten, and Markus Loeffler. Cell migration and organization in the intestinal crypt using a lattice-free model. *Cell Proliferation*, 34(4):253–266, 2001. doi: 10.1046/j.0960-7722.2001.00216.x.

J. R. Norris. *Markov Chains*, volume 2 of *Cambridge Series in Statistical and Probabilistic Mathematics*. Cambridge University Press, 1997.

H. G. Othmer, S. R. Dunbar, and W. Alt. Models of dispersal in biological systems. *Journal of Mathematical Biology*, 26(3):263–298, 1988. doi: 10.1007/BF00277392.

E. O. Powell. Growth rate and generation time of bacteria, with special reference to continuous culture. *Journal of General Microbiology*, 15(3):492–511, 1956. doi: 10.1099/00221287-15-3-492.

Gernot Schaller and Michael Meyer-Hermann. Multicellular tumor spheroid in an off-lattice Voronoi–Delaunay cell model. *Physical Review E*, 71(5):051910, 2005. doi: 10.1103/PhysRevE.71.051910.

J. A. Smith and L. Martin. Do cells cycle? *Proceedings of the National Academy of Sciences*, 70(4):1263–1267, 1973. doi: 10.1073/pnas.70.4.1263.

Alvaro Tejero-Cantero, Jan Boelts, Michael Deistler, Jan-Matthis Lueckmann, Conor Durkan, Pedro J. Gonçalves, David S. Greenberg, and Jakob H. Macke. sbi: a toolkit for simulation-based inference. *Journal of Open Source Software*, 5(52):2505, 2020. doi: 10.21105/joss.02505.

Tina Toni, David Welch, Natalja Strelkowa, Andreas Ipsen, and Michael P. H. Stumpf. Approximate Bayesian computation scheme for parameter inference and model selection in dynamical systems. *Journal of the Royal Society Interface*, 6(31):187–202, 2009. doi: 10.1098/rsif.2008.0172.

Samantha J. Wade, Zeliha Sahin, Ann-Katrin Piper, Sepehr Talebian, Morteza Aghmesheh, Javad Foroughi, Gordon G. Wallace, Simon E. Moulton, and Kara L. Vine. Dual delivery of gemcitabine and paclitaxel by wet-spun coaxial fibers induces pancreatic ductal adenocarcinoma cell death, reduces tumor volume, and sensitizes cells to radiation. *Advanced Healthcare Materials*, 9(21):2001115, 2020. doi: 10.1002/adhm.202001115.

Xiaoyu Wang, Adrianne L. Jenner, Robert Salomone, David J. Warne, and Christopher Drovandi. Calibration of agent based models for monophasic and biphasic tumour growth using approximate Bayesian computation. *Journal of Mathematical Biology*, 88:28, 2024a. doi: 10.1007/s00285-024-02045-4.

Xiaoyu Wang, Ryan P. Kelly, David J. Warne, and Christopher Drovandi. Preconditioned neural posterior estimation for likelihood-free inference. *Transactions on Machine Learning Research*, 2024b. URL https://openreview.net/forum?id=vgIBAOkIhY.
